# Classic Hodgkin lymphomas manifest neural lineage plasticity

**DOI:** 10.64898/2026.12.08.771492

**Authors:** Mirca S. Saurty-Seerunghen, Sara Moein, Minwoo Pak, Tsega-Ab Abera, Ted Kang, Sohani D. Sharma, Tingting Liu, Xiaotian Sun, Qi Gao, Kellie Wise, Olivia Sakaguchi, Chhiring Lama, Mansi Totwani, Shira G. Rosenberg, Neelang Parghi, Rimsha Khalid, Alissa Semaan, Majd Al Assaad, Maneeza Bilal, Juan Miguel Mosquera, Amy Chadburn, Giorgio Inghirami, Kui Nie, Cedric Feschotte, Jenny Xiang, Wayne Tam, David J. Simon, Ethel Cesarman, Mikhail Roshal, Lisa Giulino Roth, Luciano G. Martelotto, Anna S. Nam

## Abstract

Classic Hodgkin lymphomas (HL) consist of rare malignant Hodgkin Reed-Sternberg (HRS) arranged in proliferative foci within a dense immune microenvironment and display a contiguous pattern of tumor spread^1,2^. Recurrent mutations are heterogeneous and shared with other lymphomas, indicating that genetics alone cannot explain this distinct architecture and clinical behavior^3-9^. Here we show, using single-cell Genotyping of Transcriptomes^10^ with lineage tracing by VDJ-sequencing^10^, that HRS cells within each tumor undergo dynamic shifts in heterogeneous cell states, including those of inflammatory response and neural lineage differentiation programs. The neural program was driven by the neuro-developmental transcription factor SOX5, which was upregulated by de-repressed retroelements. While retroelements trigger anti-viral interferon response^11-13^, SOX5 suppressed interferon stimulated genes. The cancer cell states were decoupled from their mutation status and instead displayed dynamic expression of loss-of-function isoforms of genes frequently mutated in lymphomas. Native HRS-immune cell complexes revealed that HRS cell states recruited distinct local microenvironments, including depletion of PD-1^+^ T-cells adjacent to neural HRS cells. To spatially localize HRS cell states and clones, we developed Genotyping of Spatial Transcriptomes, a method to integrate genotyping with high-resolution spatial transcriptomics. Neural HRS cells extended beyond proliferative foci, and genetically recent subclones were distributed evenly throughout the tissue rather than clustered, providing evidence of active cell migration rather than expansion by local cell division alone. Neural growth factors enhanced HL cell motility and cytoskeletal remodeling with increased dendritic processes in vitro. We propose a model wherein HRS cell state plasticity and neural differentiation, in cooperation with somatic mutations, underlie the tumor architecture and immune regulation with implications for immunotherapy response.

## INTRODUCTION

Classic Hodgkin lymphoma (HL), a B-cell malignancy, is one of the most common lymphomas in both children and adults in the western world with approximately three new cases per 100,000 individuals annually^14,15^. HL is defined by cancerous Hodgkin Reed-Sternberg (HRS) cells that only account for 0.5-2% of tumor cellularity, admixed in a dense and heterogeneous non-neoplastic immune tumor microenvironment (TME)^14^. HRS cells largely downregulate the B-cell program with loss of a B-cell receptor and B-cell defining antigens^16^]. HRS cells are organized in proliferative foci and display a contiguous pattern of tumor spread, in contrast to the ‘skipped’ nodal involvement via lymphatic spread in non-Hodgkin lymphomas (NHL)^1,2^. Modeling this complex tumor by xenografts of patient samples or genetic mouse models has been impossible to achieve^14,15^. Identifying the molecular mechanisms underlying these pathognomonic clinical and pathologic features of HL has been further challenged by the rarity of HRS cells.

To overcome this challenge, we previously developed a fluorescence-activated cell sorting (FACS) approach to isolate HRS cells to perform whole exome and whole genome sequencing of the sorted HRS cells^3,4^. These studies detected recurring mutations that activate the NF-κB network (e.g. loss of function mutations in negative regulators *NFKBIA, NFKBIE, TNFAIP3, IKBKB*) and JAK-STAT pathway (e.g. loss of function mutations in negative regulators *SOCS1* and *PTPN1*, amplifications of *JAK2*, and activating *STAT6* mutations)^3-6^. Other mutations included those that enable immune escape (e.g. loss of function mutations in *B2M*) and amplifications of PD-L1/2 genomic loci, associated with sensitivity to immune checkpoint inhibition therapy^3-6^. However, these mutations were heterogenous across samples and not unique to HL but rather overlapped with those of non-Hodgkin lymphomas (NHL), especially primary mediastinal B-cell lymphoma^7-9^. Thus, genetics alone could not explain the unique clinico-pathologic features of HL.

To elucidate the underlying non-genetic molecular drivers that cooperate with somatic genetic drivers, we performed single-cell and spatial multi-omics methods that co-capture somatic genotyping, whole transcriptomes, and endogenous lineage tracing or spatial localizations, respectively, within thousands of cells from primary HL samples. HRS cells composed of heterogeneous and plastic cell states, regulated by lineage aberrant gene regulatory system and alternative splicing of key inflammatory genes, frequently mutated in lymphomas. The following data supported a model in which HRS cell state plasticity and neural lineage differentiation program drove the microenvironment and growth patterns of HL.

## RESULTS

### Genotyping of Transcriptomes integrated with V(D)J sequencing (GoT-VDJ) co-detect mutation status, whole transcriptomes and lineage tracing in individual HRS cells

To determine the molecular underpinnings of the clinico-pathologic features of HL, we applied Genotyping of Transcriptomes (GoT)^10^, a platform that links single-cell whole transcriptomes (scRNA-seq) and somatic mutations within the same thousands of individual cells, on primary nodal samples (n = 104,951 total cells, from 16 patient samples; **Fig. 1A, Supplementary Table 1**). Given the presence of AID (activation-induced cytidine deaminase) mutational signature in HL in previous bulk sequencing studies^4,6^, we hypothesized that somatic hypermutations of immunoglobulins may serve as endogenous barcodes for single-cell lineage tracing, and therefore integrated V(D)J sequencing to GoT (GoT-VDJ) to co-capture B-cell receptor (BCR) sequences with transcriptional cell states and cancer-driving mutations (**Fig. 1A**). T-cell receptor (TCR) sequencing was also integrated to track the clonally expanded T-cell populations with their associated cell states.As HRS cells represent ∼1% of the tumor cellularity, we enriched for HRS cells via a 9-antibody panel FACS strategy following dissociation of the lymphoma tissues, as we previously described^3,17^. We performed GoT-VDJ on HRS cells along with the immune microenvironment (B-cells, T-cells, macrophages, etc; n = 13,916 HRS cells and 91,035 immune cells following quality filters; **Extended Data Fig. 1A, methods**). We clustered the cells for each sample based on their transcriptomes and annotated the main cell types using canonical lineage markers^18-20^ (Seurat v.4.3.0^21^; **Fig. 1B, Extended Data Fig. 1B, methods**). We identified the expected cell types based on canonical gene expressions, including B-cells, plasma cells, T-cells, macrophages and dendritic cells; **Fig. 1C, Extended Data Fig. 1C**). We identified HRS cells from 13 of the 16 patient samples profiled (13-5,323 cells per sample, mean = 1070, median = 459; **Extended Data Fig. 1C-D**). As expected, HRS cells downregulated classic B-cell markers (*CD19, CD79A, PAX5*) and upregulated expression of *TNFRSF8* (CD30), *CCL17, CCR7* and *PD-L1* (**Fig. 1C, Extended Data Fig. 1C**), as previously described^14,16,22^. Immune cell subtypes were further annotated based on previously defined lineage markers^18,23-30^ after standard batch correction and integration^21^ (**Extended Data Fig. 2, Extended Data Fig. 3A-C; methods**).

**Fig. 1.**
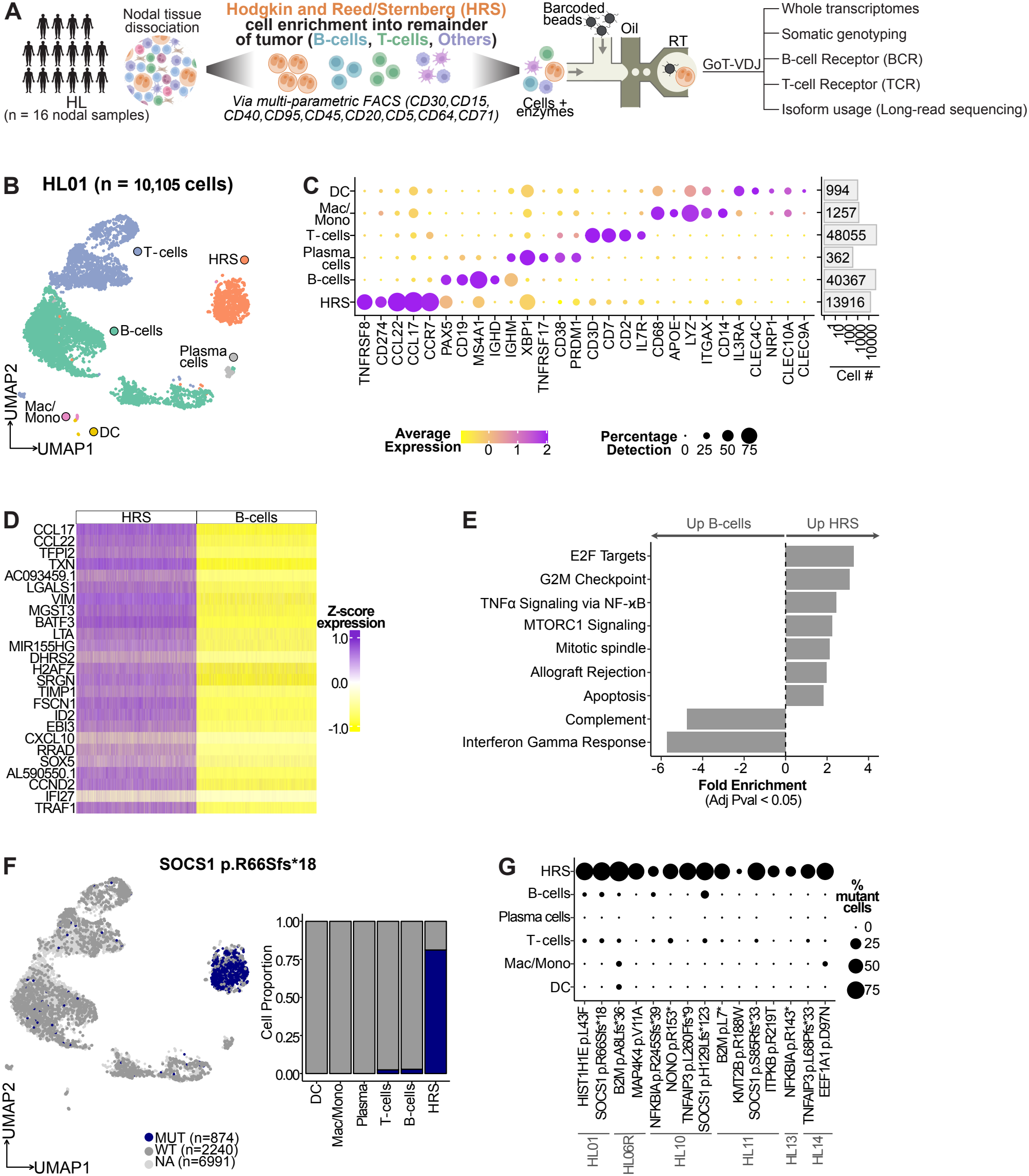
Genotyping of Transcriptomes integrated with V(D)J sequencing (GoT-VDJ) applied to primary classic Hodgkin lymphomas. **A**. Schematic of Genotyping of Transcriptomes with V(D)J profiling (GoT-VDJ) performed on HRS-enriched cell populations from classic Hodgkin Lymphoma (HL) samples. HRS, Hodgkin and Reed/Sternberg cells. **B**. Uniform manifold approximation and projection (UMAP) of HL cells from one representative sample (HL01, n = 10,105 cells), overlaid with cell type assignment. Mac, macrophages; Mono, monocytes; DC, dendritic cells. **C**. Dot plot showing expression levels of lineage-specific gene markers in each cell group from all samples (left panel). Bar plot showing number of cells per cell type (right panel). **D**. Heatmap showing top genes upregulated in HRS cells compared to B-cells. Differentially expressed genes from all samples identified via ANOVA of linear mixed modeling (LMM) of gene expression, with patient samples as a random effect and with or without cell type as a fixed effect. Significance level set at Benjamini-Hochberg (BH) adjusted P-value < 0.05. Number of B-cells down-sampled to HRS cell number for heatmap visualization. **E**. Over-representation pathway analysis (ORA) of genes up- or down-regulated in HRS cells compared to B-cells. Canonical Hallmark pathways from MSigDB collection (BH-adjusted P-value < 0.05). **F**. UMAP of HL cells from one representative sample (HL01) with mutational status of one gene highlighted (left panel). Bar plot showing proportion of mutated (MUT) or wildtype (WT) cells for that given gene (right panel). **G**. Plot showing percentage of mutated cells in each cell type for each mutation.

To identify transcriptional dysregulations in HRS cells, we performed differential expression analysis between HRS and B-cells. We observed an upregulation of numerous chemokines (e.g. *CCL17, CCL22, CXCL10, EBI3, LTA*), genes involved in NF-κB signaling (e.g. *TNF, DUSP2, TNFSF9*), and those that coordinate cell cycle (e.g. *CCND2, FSCN1, ID2*; **Fig. 1D, Supplementary Table 2**). To identify dysregulations in canonical pathways, we performed pathway enrichment analysis of the differentially expressed genes using the Hallmark gene sets^31^. TNF-α signaling via NF-κB and cell cycle pathways were upregulated in HRS cells (**Fig. 1E, Supplementary Table 2**), whereas interferon pathway genes were downregulated in HRS cells (**Fig. 1E, Extended Data Fig. 3D**). These results confirmed the ability of scRNA-seq following FACS-enrichment to robustly identify rare HRS cells and their TME.

To determine the mutational status of HRS cells through GoT, we first identified somatic mutations in each patient sample via whole-exome sequencing^4^ or targeted lymphoid panel on the same samples (CAPP-seq^32,33^, **Supplementary Table 3**). We identified a similar landscape of somatic mutations in HRS cells, as we and others had previously identified via whole exome and genome sequencing (e.g. *SOCS1, TNFAIP3, B2M, ITPKB* and *HIST1H1E*^3,4,6^). We then performed single-cell genotyping in the detected transcripts via GoT, focusing on expressed driver mutations. Integration of the somatic mutation status with the scRNA-seq data revealed that these mutations were specific to HRS cells (**Fig. 1F-G, Extended Data Fig. 4**). Many of these mutations (e.g. *TNFAIP3, SOCS1*) were early genetic events based on the proportion of mutant cells in the GoT-VDJ data and cancer cell fraction based on bulk sequencing data (**Fig. 1F-G, Supplementary Table 1, methods**). Altogether, GoT-VDJ enabled simultaneous capture of somatic mutations and whole transcriptomes from thousands of primary HRS cells.

### HRS cells display cell state heterogeneity and plasticity

As scRNA-seq has unveiled marked intra-tumoral cell state heterogeneity across cancers^34-36^, we posited that HRS cells may display heterogeneous cell states. We analytically isolated HRS cells and integrated across the samples based on whole transcriptomic data following batch correction (**Extended Data Fig. 5A, methods**). Leveraging the principle of allelic exclusion, we removed technical doublets based on BCR sequences as a quality control measure (in addition to application of the standard doublet detection methods^37,38^; **methods**). HRS cells co-expressing HRS markers and myeloid or T-cell markers were designated as HRS-immune cell complexes (HRS-T-cells and HRS-monocytes), discussed below. We identified distinct cell states consistently across the patient samples (**Fig. 2A-C, Extended Data Fig. 5B-C, Supplementary Table 4**). A large proportion of HRS cells constituted those in cell cycle (‘cycling’) with elevated *MKI67* and *TOP2A*, and metabolically-active HRS cells (‘metabolic’) that upregulated energy production and translation-related genes (*NACA, RACK1*). A cell state with elevated TNF-α signaling via NF-κB (*TNF, CCL22, DUSP1, EGR1, ZFP36, IER2*), including AP-1 complex transcription factors (e.g. *JUN, FOS, FOSB, ATF3*), was also identified (‘NF-κB^HIGH^’). Another cell state (‘secretory’) upregulated genes in the secretory machinery (*VAMP35, TSPAN3*, vesicle-related genes).

**Fig. 2.**
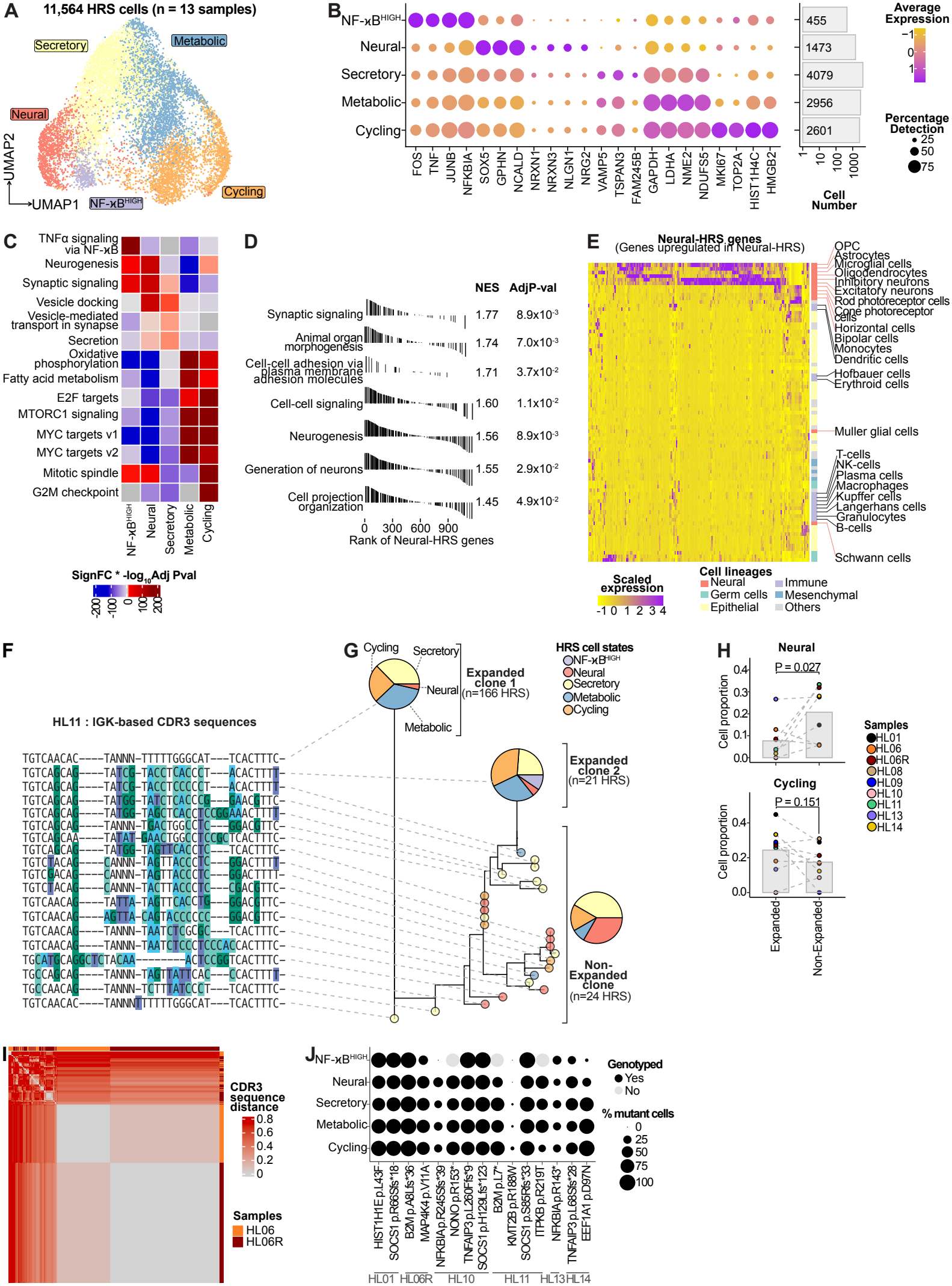
HRS cells display cell state plasticity. **A**. UMAP of Hodgkin and Reed/Sternberg (HRS) cells (n = 11,564 cells) from 13 HL patient samples, overlaid with cell state assignment. Metabolic, HRS cells with high metabolism; NF-κB^HIGH^, HRS cells with enhanced TNF-α signaling via NF-κB. **B**. Dot plot showing expression levels of gene markers for each HRS cell state. **C**. Heatmap showing pathways upregulated in each HRS cell state. P-value from LMM comparing pathway module score in one HRS cell state to the score in all other HRS cells across HL samples. Values correspond to sign of fold change multiply by -log_10_ of BH-adjusted P-value. Pathways from Gene Ontology Biological Processes or Hallmark pathways from MSigDB collection. **D**. Plot showing results from the pre-ranked gene set enrichment analysis on genes deregulated in neural HRS cell state compared to all other HRS cells across HL samples. Gene ranks based on results from LMM. Pathways from Gene Ontology Biological Processes from MSigDB collection. Only upregulated pathways are shown. **E**. Heatmap showing expression of neural HRS genes in normal cell types from healthy donors (single-cell RNA-seq data from the Human Protein Atlas (HPA)). Neural HRS genes correspond to genes upregulated in neural HRS cells compared to other HRS cells identified via LMM with/without cell state identity (Log Fold change > 0.5 and BH-adjusted P-value < 0.05). Of the 235 neural HRS genes, 199 were detected in the single-cell RNA-seq data from HPA and included in the heatmap. **F**. Light-chain (IgK) CDR3 sequences of B-cell receptors from HRS cells of representative sample (HL11). Duplicated sequences are not included for visualization. Nucleotides highlighted correspond to those different from the sequence of the most expanded clone (first sequence). **G**. CDR3 sequence-based phylogenetic tree overlaid with HRS cell states. Tree reflects inferred evolutionary relationships under the GY94 codon substitution model on light-chain (IgK) CDR3 sequences from representative sample (HL11). **H**. Plot showing proportion of HRS cells with neural or proliferative features in the expanded versus non-expanded clones of the phylogenetic tree. P-value from LMM with sample including as random effect for comparing the cell proportion per each of the cell states in expanded vs non-expanded clones. **I**. Heatmap showing pairwise evolutionary distances between CDR3 nucleotide sequences for HL06 and HL06R, computed from multiple sequence alignments generated with phangorn package. Distances were calculated with dist.dna function (APE), using the F81 substitution model and pairwise deletion of gaps or missing sites. The resulting matrix represents the estimated evolutionary divergence between each pair of CDR3 sequences based on aligned nucleotide differences. **J**. Plot showing percentage of mutated cells in each HRS cell state for each mutation. Grey dots correspond to cell states with no genotyped cell.

Unexpectedly, we also identified an HRS cell state with dozens of genes typically restricted to the neural lineage (e.g. *CSMD3, NCAM2, NCALD, RIMS2, SYT1, NOVA1, ENO2*), including genes involved in synapse formation (*NLGN1, NRG2, NRXN3*) or synapse-related secretory machinery (e.g. *CACNA1E, CACNA2D1, ERC2, RIMS2, SYT1*; **Fig. 2B-C**). Though the neural genes were elevated in other HRS cell states compared to B-cells, these genes were robustly expressed in this cell state (**Extended Data Fig. 5C-D)**. Genes upregulated in the neural state were enriched in nervous system and neuronal development pathways (**Fig. 2D, Extended Data Fig. 5E, Supplementary Table 4**). We further tested the genes upregulated in the neural HRS cells across human cell types and observed that 84.4% of these genes (168 out of 199) were highly specific to the neuronal-glial lineages (**Fig. 2E**).

Cancer cell transcriptional states may be heritable, e.g. cell states driven by subclonal mutations, whereas other cell states may be plastic, in transition from one state to another^39-41^. We therefore considered whether the HRS cells may transit to and from the heterogeneous cell states, indicating cell state plasticity, or whether HRS cells occupy stable cell states propagated to progeny. To determine the degree of plasticity of HRS cell states, we leveraged somatic hypermutations of V(D)J sequences as endogenous barcodes (**Fig. 2F**). While the heavy chain (IgH) sequences were largely absent in HRS cells, consistent with downregulation of IgH in HL^42,43^, we identified a robust expression of the light chains. Analysis of the variable CDR3 sequence of IgK/L chains confirmed the presence of ongoing somatic hypermutations (analyzed via TRUST4^44^; **Fig. 2F**). However, at least one subpopulation of HRS cells expressed the same CDR3 sequence (labeled as ‘expanded’ clone with at least 10 cells; **Fig. 2G, Extended Data Fig. 6**). The variable CDR3 sequences enabled us to reconstruct the lineage history of single cells retrospectively based on previously established principles of phylogenetic reconstruction from CDR3 sequences (IgPhyML^45^; **Fig. 2G, Extended Data Fig. 6**). Co-capture of the whole transcriptomic information enabled us to overlay HRS cell state data on the lineage trees. HRS cell states were distributed randomly across the clades, indicating a plastic interchange of HRS cell states (**Fig. 2G, Extended Data Fig. 6**). Consistently, cell states displayed similar CDR3 sequence divergence and inferred timing on average (**Extended Data Fig. 7A-B**). Moreover, neural HRS cell state was enriched in the non-expanded clones while cycling HRS cells trended to be enriched in the expanded clones (**Fig. 2H, Extended Data Fig. 7C**), suggesting that the expanded clones harbor enhanced proliferative capacity over the others. Consistently, the expanded clone of the relapsed HL (HL06R) was genetically most similar to the expanded clone of the diagnostic lymphoma (HL06), rather than its own intra-tumoral non-expanded clones (**Fig. 2I**). HRS cell state identities were decoupled from their mutational status, with mutations in general distributed across the cell states (**Fig. 2J, Extended Data Fig. 6D**). Specifically, the mutations that upregulate NF-κB, including loss-of-function mutations in *TNFAIP3* and *NFKBIA*, did not underlie the NF-κB^HIGH^ HRS cell state (**Fig. 2J, Extended Data Fig. 7D**). Together, these data supported a plastic interchange between the heterogeneous HRS cell states.

### HRS cells display neural lineage features

We next investigated the functional consequences of neural gene program activation. Immunohistochemical (IHC) staining for representative neural markers – synaptophysin (SYP), synapsin I (SYN1), neuroligin1 (NLGN1) and SOX5 – were detected at variable intensities within a tissue, consistent with the heterogeneous transcriptional cell states (**Fig. 3A**). The neural phenotype manifested in the dendritic processes of HRS cells, as highlighted by SYN1 immunostaining (**Fig. 3A**). To better ascertain the presence of dendritic processes, we conducted 3D imaging of an HL tissue (via iDISCO^47^) after labelling the HRS cells with CD30 antibody. A subset of HRS cells displayed elongated cell cytoplasm with dendritic projections, while others maintained a round cytoplasmic border as expected of a B-cell neoplasm (**Fig. 3B**). These data suggested that the neural program may underlie the cytoskeletal organizations of HRS cells potentially to extend cell-cell interactions via dendritic processes.

**Fig. 3.**
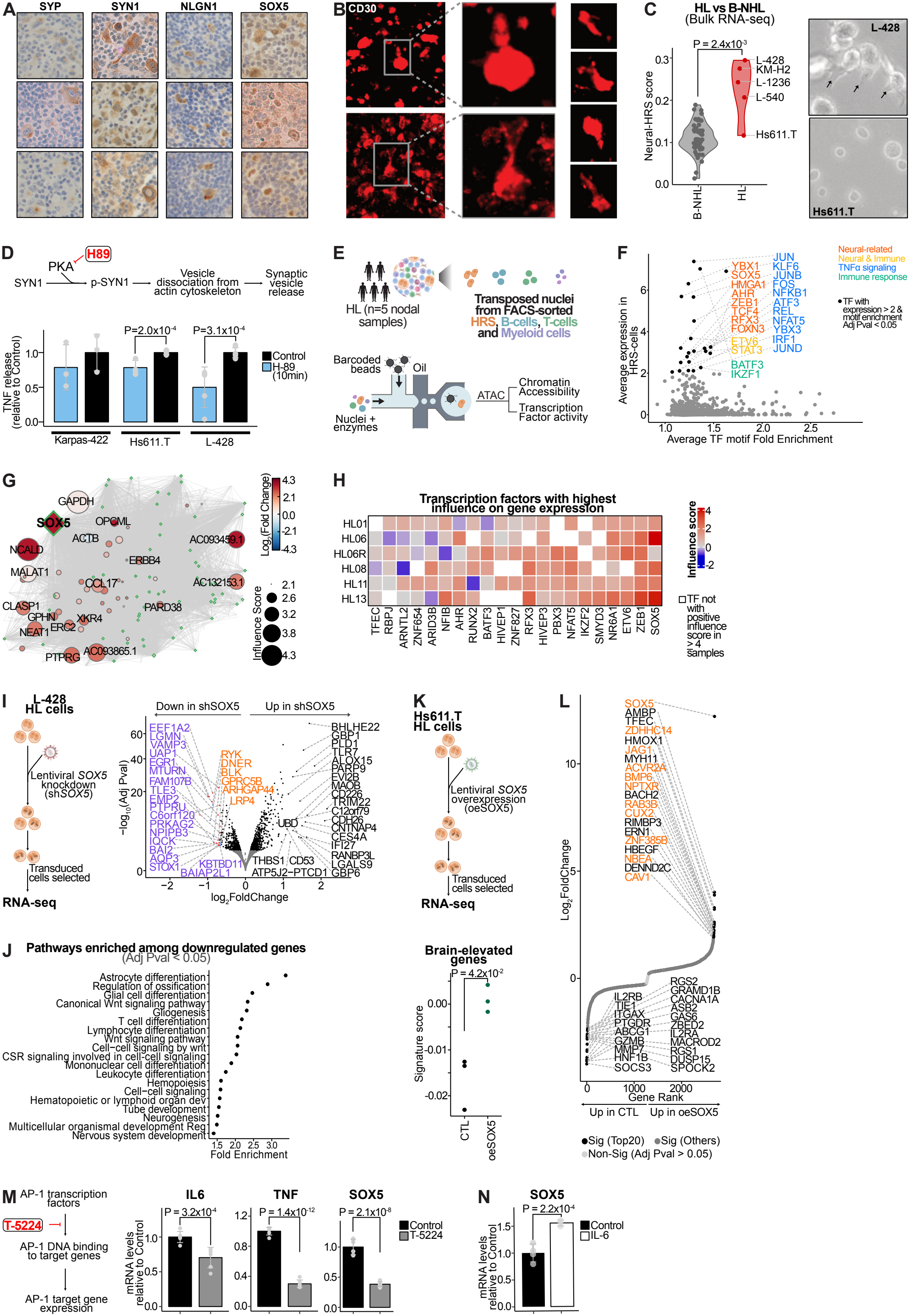
Neural lineage gene program is regulated by SOX5. **A**. Immunohistochemical staining of neural proteins in HL patient tissues: Synaptophysin (SYP), Synapsin I (SYN1), Neuroligin1 (NLGN1) and SOX5. Images from three representative samples shown. **B**. Immunofluorescent CD30 staining using the iDISCO 3D imaging technique reveals presence of projection-like structures in primary HL. Representative images from one sample. **C**. Violin plot showing neural HRS signature score in HL cell lines (n = 5) compared to B-cell Non-Hodgkin Lymphoma (B-NHL) cell lines (n = 58; left panel). Neural HRS signature genes as in **Fig. 2E**. Module score corresponds to ssGSEA scores from GSVA R package. Expression data from the Human Protein Atlas. P-value from two-sample Wilcox rank sum test. Representative images of L-428 and Hs611.T cells (right panel). Black arrows indicate cell projections. **D**. Schematic showing mode of action of H-89, a PKA inhibitor, on Synapsin I and vesicle release (top panel). Bar plots showing TNF-α cytokine release from HL (L-428, Hs611.T; n = 3-6 biological replicates each) and B-NHL (Karpas-422; n = 3 biological replicates) cells treated with DMSO (Control) or 50 μM H-89 for 10 min (bottom panel). Concentration of TNF-α in media after H-89 treatment normalized to concentration in DMSO-treated condition. Mean +/-SD shown. P-value from likelihood ratio test of LMM with/without treatment. **E**. Schematic of chromatin accessibility sequencing (ATAC-seq) of HRS-enriched cell populations from five HL samples. **F**. Motif enrichment and expression of transcription factors (TF) in HRS cells relative to B-cells from HL samples. Average gene expression derived from GoT-VDJ data. TF motif enrichment averaged across all samples. P-values from Wilcoxon rank sum test, two-sided, with BH FDR-correction (see **methods**). TF names colored based on known function or lineage specificity: neural (orange), TNF-α signaling (blue), immune response (green), and both neural and immune functions (yellow). **G**. Co-expression network of genes upregulated in neural HRS cells compared to B-cells. Transcription factors (diamond shape) set as seed for the network. Network from one representative sample depicted (HL06). Genes colored based on fold change of expression levels in neural HRS cells relative to that in B-cells. **H**. Heatmap showing the influence score for TF in all samples analyzed (n = 6 samples). TF with positive influence score in at least 4 of the samples depicted. Influence score corresponds to the converged gene scores calculated from network propagation on co-expression network as in **Fig. 3G. I**. Experimental design for *SOX5* knockdown using lentivirus expressing a scrambled short hairpin RNA (shCTL) or a shRNA directed against *SOX5* mRNA (sh*SOX5*; left panel). Volcano plot showing genes differentially expressed in sh*SOX5* cells compared to shCTL cells (n = 3 for each condition, right panel). Top 25 most up- or down-regulated genes are highlighted: in orange are downregulated neuro-glial genes, in purple other downregulated genes, and in black upregulated genes. **J**. Dot plot showing pathways enriched among genes significantly downregulated in sh*SOX5* L-428 cells compared to shCTL cells. Pathway over-representation analysis using genes from Gene Ontology Biological Processes. Significance level set at BH-adjusted P-value < 0.05. **K**. Experimental design for *SOX5* overexpression using lentivirus expressing an empty vector (CTL) or expressing *SOX5* mRNA (oe*SOX5*) in Hs611.T HL cell line (top panel). Plot showing brain-elevated signature score in oe*SOX5* cells compared to CTL cells (bottom panel, n = 3 biological replicates). Brain-elevated genes, genes upregulated in brain tissues from the Human Protein Atlas database. Signature score corresponds to ssGSEA score from GSVA R package. P-value from likelihood ratio test of LMM with/without *SOX5* overexpression. **L**. Rank plot showing genes deregulated in oe*SOX5* cells compared to CTL Hs611.T cells. Top 20 most up- or down-regulated genes are highlighted. In orange are upregulated neuro-glial genes. Only protein-coding genes included in rank plot. **M**. Scheme showing mode of action of T-5224, an AP-1 inhibitor (left panel). Bar plots showing *IL6, TNF* and *SOX5* mRNA levels in L-428 cells treated with DMSO (Control) or 40 μM T-5224 for 48 hours (right panel). mRNA levels assessed by RT-QPCR, n = 6 biological replicates. Mean +/-SD are shown. P-value from likelihood ratio test of LMM with/without treatment. **N**. Bar plot showing *SOX5* mRNA levels in L-428 cells treated with PBS 1x (Control) or 10 ng/mL IL-6 for 24 hours. mRNA levels assessed by RT-QPCR, n = 4 biological replicates. Mean +/-SD are shown. P-value from likelihood ratio test of LMM with/without treatment.

Given the upregulation of synapse-component genes and a robust secretory program, as reflected in the secretory HRS cell state (**Fig. 2A-C**), we postulated that HRS cells may adopt a neural phenotype in part to facilitate a synapse-like secretory program to facilitate release of the abundant chemokines and cytokines that HRS cells are known to secrete^14,16^. We first assessed whether HL cell lines retain the neural phenotype by comparing the expression level of neural HRS cell gene program in HL and B-cell NHL (B-NHL) cell lines. HL cell lines exhibited a significantly elevated expression of neural gene program compared to NHL cell lines (**Fig. 3C, Extended Data Fig. 8A**), revealing that the neural program is cell intrinsic and retained in most cell lines. Notably, the HL cell line with the highest neural score (L-428) exhibited dendritic processes, while an HL cell line with a low neural score (Hs611.T) maintained a round cytoplasmic border (**Fig. 3C**). To determine whether HL cells may utilize a synapse-like secretory system, we treated HL (L-428, Hs611.T) and B-NHL (Karpas-422) cell lines with a PKA inhibitor, H-89^48-51^, commonly used to reduce synaptic vesicle release from neurons via inhibition of synapsin I activity, and assessed their cytokine release (**Fig. 3D**). H-89 treatment decreased the release of TNF-α (the cytokine detected in the media of all cell lines) in the two HL cell lines (more significantly in L-428 cells), in contrast to the B-NHL cell line, without affecting gene expression (**Fig. 3D, Extended Data Fig. 8B-C**; MACSPlex Cytokine 12 kit, Miltenyi Biotec, **methods**). These data revealed that HRS cells exhibit neural lineage program that may facilitate cytoskeletal remodeling and a synapse-like secretion of chemokines and cytokines for inducing a pro-tumorigenic microenvironment.

### SOX5 regulates neural lineage gene program in HRS cells

Next, to determine the transcription factors that may regulate neural lineage gene expression, we performed single nuclei chromatin accessibility (snATAC-seq), a reliable surrogate of transcription factor (TF) activity based on the accessibility of their binding motifs^52^. We performed snATAC-seq on FACS-enriched HRS cells from HL samples (n = 31,521 nuclei from 5 patient samples; **Fig. 3E, Extended Data Fig. 9**). Compared to admixed B-cells, HRS cells displayed enhanced accessibility for binding motifs of NF-κB (NFKB1/REL) and AP-1 (c-JUN/c-FOS), as expected (**Fig. 3F**). Prioritizing TFs that are also highly expressed in HRS cells highlighted TFs in neural development and function such as SOX5^53-60^, YBX1^61-63^, HMGA1^64-66^ (**Fig. 3F, Extended Data Fig. 10A**). To nominate the master regulator of the neural differentiation of HRS cells, we leveraged a co-expression network analysis on genes upregulated in neural HRS cells compared to B-cells via the scRNA-seq data (**Fig. 3G, Supplementary Table 5, methods**). The most influential TF was SOX5, critical for neural cell development^53-59^ and highly expressed in neuronal-glial cell lineages (**Fig. 3H, Extended Data Fig. 10B**). We confirmed its protein expression in HRS cells (**Fig. 3A**). These findings nominated SOX5 in regulating the neural phenotype of HRS cells.

To evaluate the role of SOX5 in HL, we examined the impact of knocking down SOX5 expression (using short hairpin RNA directed against *SOX5* mRNA (sh*SOX5*)) in L-428 cells, **Fig. 3I**). Decreased SOX5 expression resulted in downregulation of neural pathways such as glial cell differentiation, genesis of neurons and glia, and nervous system development (**Fig. 3I-J, Extended Data Fig. 10C-D, Supplementary Table 6**). Expression of neural genes (i.e. genes elevated in the brain) also decreased upon SOX5 knockdown (**Extended Data Fig. 10E**). To assess whether SOX5 expression can induce the neural program, we over-expressed SOX5 in the HL cell line with the lowest neural score (Hs611.T) using lentiviruses, and observed an upregulation of numerous neural genes (**Fig. 3K-L, Extended Data Fig. 10F, Supplementary Table 7**). To determine whether SOX5 is sufficient to induce the neural phenotype in NHL, we over-expressed SOX5 in a diffuse large B-cell lymphoma (DLBCL) cell line (OCI-Ly7) and observed a similar upregulation of neural genes (**Extended Data Fig. 10G-I**). These findings indicated that SOX5 may de-repress neural programs in B-cell lymphomas.

As AP-1 plays a critical role in cellular plasticity^67-72^ and neurogenesis^73-75^, we posited that AP-1 complex expression including c-JUN and c-FOS of NF-κB^HIGH^ HRS cells may facilitate the de-repression of the neural gene program. We therefore treated the L-428 HL cell line with a selective inhibitor of the AP-1 complex (T-5224^76-78^) that blocks DNA binding of AP-1 to its target genes. As expected, AP-1 inhibition caused a downregulation of AP-1 inflammatory target genes, *TNF* and *IL6*, as well as inflammatory pathways (without global reduction in transcription; **Fig. 3M, Extended Data Fig. 10J-K, Supplementary Table 8**). AP-1 inhibition also induced a downregulation of neural pathways, including a decrease in *SOX5* expression (**Fig. 3M, Supplementary Table 8**). Conversely, treatment of L-428 cells with the pro-inflammatory cytokine IL-6 led to an increased *SOX5* expression (**Fig. 3N**). These data were consistent with the upregulation of neural genes in NF-κB^HIGH^ HRS cells (**Extended Data Fig. 5C**), prior to a full transition to neural HRS cells. Altogether, these results suggested that aberrant activation of the inflammatory NF-κB signaling may lead to the upregulation of neural lineage program in HL via SOX5.

### De-repression of retroelements regulates neural lineage program activation

De-repression of interspersed retroelements, a subfamily of transposable elements (TE), has been demonstrated to induce aberrant gene expression in cancer, including HL, by inducing an alternate transcriptional start site or by acting as regulatory elements (e.g. promoters, enhancers)^79-90^. We therefore postulated that retroelements may be involved in aberrant neural gene expression in HL. To test this, we aligned the GoT-VDJ RNA-seq reads to the transposable element genome^91^. We observed a robust upregulation of transposable elements, including retroelements, in HRS cells compared to immune cells (**Fig. 4A, Extended Data Fig. 11A**). NF-κB^HIGH^ and neural HRS cells expressed the highest levels of retroelements compared to HRS cells from other cell states (**Fig. 4B, Extended Data Fig. 11B**). More specifically, HRS cells expressed high levels of L1, ERV1, ERVL-MaLR, L2 and MIR TE families, especially NF-κB^HIGH^ and neural HRS cells (**Extended Data Fig. 11C**). Analysis of the TE subfamilies revealed a differential expression across HRS cell states, with NF-κB^HIGH^, neural and secretory HRS cells expressing high levels of L1 retrotransposition (e.g. L1PA3, L1M4c, L1PA4), known to drive neuronal maturation and diversity^92-94^(**Extended Data Fig. 11D**). On the other hand, proliferative HRS cells highly expressed LTR12D, a soloLTR upregulated during infection^95^, which activates interferon-signaling genes (e.g. *IFI6*^96^, *IFIT2*^96^, *IFIH1*^96^; **Extended Data Fig. 11D**).

**Fig. 4.**
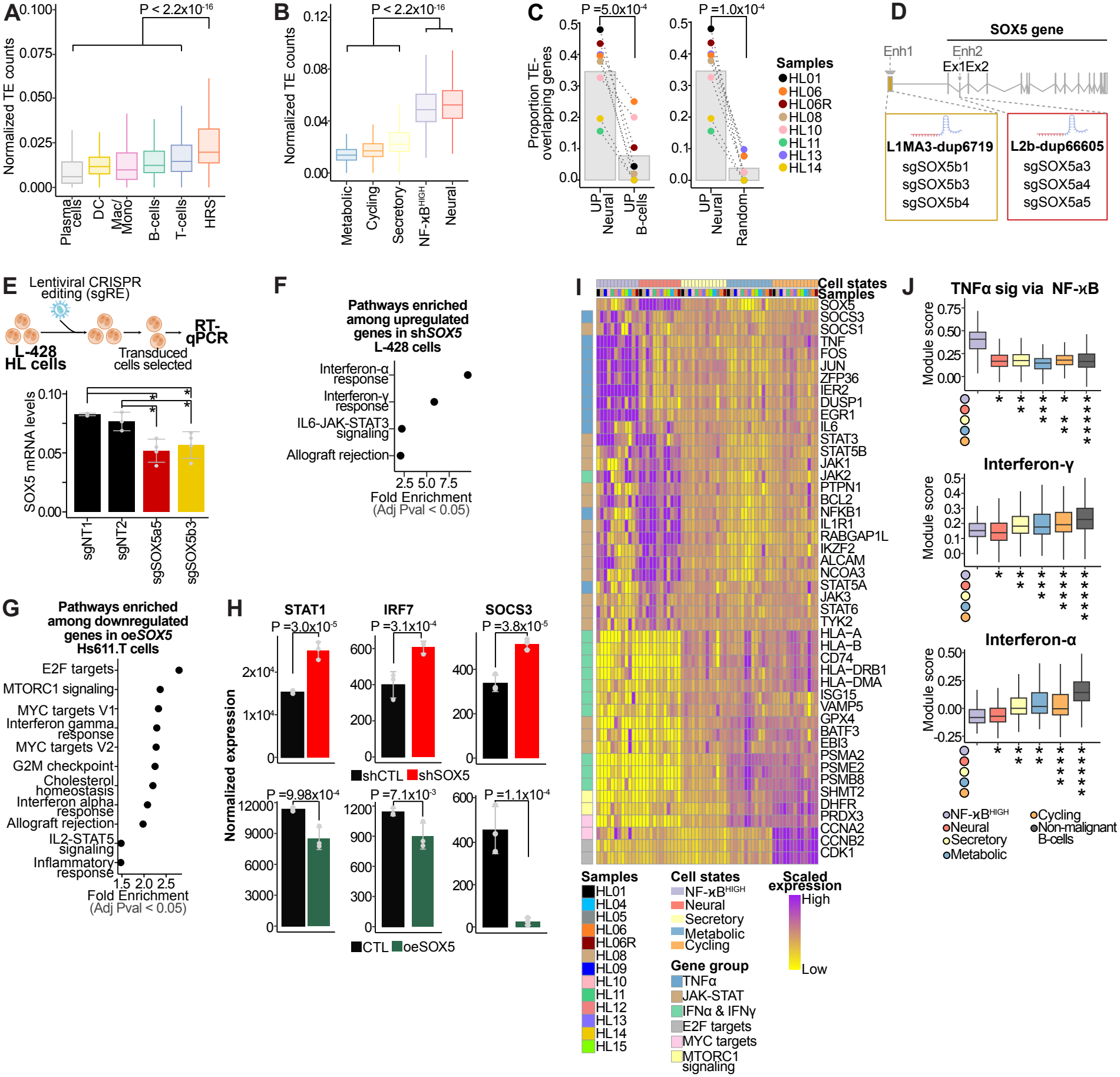
Transposable element derepression regulates neural differentiation. **A**. Box plots showing expression of all transposable elements (TE) in HRS cells compared to immune cell types from primary HL (n = 8 samples). Samples with at least 200 HRS cells retained. Cell types ranked by average normalized counts. Normalized counts correspond to total UMI mapping to transposable elements relative to total UMI mapping to human genes per cell. P-values from two-sample Wilcox rank sum test comparing counts in HRS cells to each immune cell type, *, P-value < 0.05. **B**. Box plots showing expression of all TE in HRS cell states from primary HL (n = 8 samples). Samples with at least 200 HRS cells retained. Cell states ranked by average normalized counts. Normalized counts correspond to total UMI mapping to transposable elements relative to total UMI mapping to human genes per cell. P-values from two-sample Wilcox rank sum test comparing counts in neural and NF-κB^HIGH^ HRS cells to all other HRS cell states, *, P-value < 0.0001. **C**. Bar plots showing proportion of genes upregulated in Neural-HRS or B-cells whose regulatory regions overlap with TEs upregulated in Neural-HRS or B-cells. P-values from Fisher’s exact test, *, P-value < 0.01. Genes upregulated in Neural-HRS compared to B-cells (and vice versa) identified using Logistic Regression model (BH-adjusted P-value < 0.05). **D**. Scheme of the two retroelements (RE) overlapping with the *SOX5* regulatory regions targeted by CRISPR editing. Enh, Enhancer; Ex, Exon. The coordinates of the RE are as follows: chr12:24478972-24479235 and chr12:24657922-24662314 for L2b_dup66605 and L1MA3_dup6719, respectively. **E**. Experimental design for CRISPR editing of specific RE (top panel). Bar plot showing *SOX5* mRNA levels in L-428 cells expressing non-targeting single-guide RNA (sgNT) or sgRNA targeting specific *SOX5*-related RE regions (sg*SOX5*) (bottom panel). mRNA levels assessed by RT-QPCR, n = 3-4 biological replicates. Mean +/-SD are shown. P-value from likelihood ratio test of LMM with/without *SOX5* CRISPR editing. *, P-value < 0.05. **F**. Dot plot showing pathways enriched among genes significantly upregulated in sh*SOX5* L-428 cells compared to shCTL cells. Pathway over-representation analysis using genes from MSigDB Hallmark pathways. Significance level set at BH-adjusted P-value < 0.05. **G**. Dot plot showing pathways enriched among genes significantly downregulated in oe*SOX5* Hs611.T cells compared to CTL cells. Pathway over-representation analysis using genes from MSigDB Hallmark pathways. Significance level set at BH-adjusted P-value < 0.05. **H**. *STAT1, IRF7* and *SOCS3* mRNA levels in sh*SOX5* and shCTL L-428 cells or oe*SOX5* and CTL Hs611T cells assessed by RNA-seq (top and bottom panels respectively, n = 3 biological replicates). Mean +/-SD are shown. P-value from likelihood ratio test of LMM with/without *SOX5* knockdown or overexpression. **I**. Heatmap showing mean expression levels in each HRS cell state (per sample) of *SOX5* and genes from TNF-α signaling via NF-κB, interferon response and JAK-STAT signaling. Genes shown correspond to those up- or down-regulated in NF-κB^HIGH^ HRS compared to other HRS cells, or in HRS cells compared to B-cells. Examples of genes involved in MTORC1 signaling, E2F targets and MYC targets are also included. All samples with HRS cells included. **J**. Box plots showing the module score of TNF-α signaling via NF-κB or interferon response pathways in each HRS cell state or in B-cells. Genes from TNF-α signaling via NF-κB, interferon gamma (IFN-γ) and alpha (IFN-α) pathways obtained from MSigDB Hallmark collection. P-values from LMM comparing score in one HRS cell state to that in another HRS cell state across patient samples. *, P-value < 0.01.

To test whether these retroelements may play a role in aberrant neural gene expression in HL, we tested the overlap of the upregulated retroelements to the regulatory regions of the genes elevated in neural HRS cells (**methods**). Indeed, a significant proportion of the upregulated retroelements overlapped with the regulatory regions of neural HRS cell state genes (**Fig. 4C**). In addition, transposable elements were more accessible in HRS cells compared to B-cells, including regions overlapping with regulatory regions of genes upregulated in neural HRS cells or in brain tissues (**Extended Data Fig. 11E-G**). These results indicated a global de-repression of transposable elements that may underlie the neural program activation in HRS cells.

We therefore assessed whether retroelements may regulate *SOX5* expression and in turn the neural phenotype in HL. We knocked out retroelements that overlapped with two enhancer regions of *SOX5*, using the CRISPR system by transducing HL cells with lentiviral constructs encoding single guide RNAs directed against the retroelements (**Fig. 4D-E, Extended Data Fig. 12A-C**). Knock out of these retroelements resulted in *SOX5* expression decrease (**Fig. 4E, Extended Data Fig. 12D**). These results demonstrated that retroelements are dynamically de-repressed in neural HRS cells and may regulate *SOX5* expression.

### Neural differentiation negatively regulates interferon signaling in HRS cells

Unexpectedly, SOX5 also regulated inflammation-related pathways, especially interferon response (**Fig. 4F-I**). *SOX5* knockdown specifically upregulated interferon stimulated gene expressions (**Fig. 4F, 4H**). Consistently, over-expression of *SOX5* downregulated interferon response genes, as well as metabolic and cell cycle related pathways i.e. E2F, MTORC1, MYC gene sets (**Fig. 4G-H**). These genes included *STAT1, IRF7* and *SOCS3* (**Fig. 4H**). The most significantly downregulated gene upon SOX5 over-expression was *SOCS3* (a negative regulator of JAK-STAT signaling), suggesting that other non-interferon signaled JAK-STAT pathways may be upregulated in SOX5-elevated HRS cells (**Fig. 3L, 4H, Extended Data Fig. 13A**). Thus, we evaluated the inflammatory pathways, including NF-κB, JAK-STAT and interferon gene sets (Hallmark), across the HRS cell states. NF-κB pathway genes were enriched in the NF-κB^HIGH^ HRS cells, as expected (**Fig. 4I-J**). *SOX5*-elevated neural HRS cells exhibited elevated JAK-STAT pathways including *STAT3/5B, JAK1/2* and anti-apoptotic *BCL2* (downstream of lymphoid growth promoting cytokines, such as IL6) and downregulated *SOCS3* (consistent with *SOCS3* downregulation upon *SOX5* over-expression in HL cell line, **Fig. 4I, Extended Data Fig. 13B**). In concordance with the *SOX5* knockdown and overexpression studies, neural HRS cells suppressed interferon stimulated genes (e.g. *ISG15* and MHC class I/II genes), suggesting that SOX5 modulates the JAK-STAT signaling toward fitness-promoting activities (e.g. *BCL2*) by suppressing anti-viral interferon response (**Fig. 4I-J**). Consistently, SOX5 downregulation in the metabolic and cycling HRS cells was associated with elevated expression of interferon response pathway genes, as well as the E2F, MTORC1, MYC pathways, phenocopying the SOX5 knockdown phenotype in **Fig. 4F** (**Fig. 2C, Fig. 4I-J**). Altogether, these results suggested that in addition to upregulating the aberrant neural program, SOX5 suppresses anti-viral interferon response, despite elevated retroelements, to promote fitness-promoting JAK-STAT signaling in HL.

### HRS cells express loss-of-function isoforms of genes frequently mutated in lymphomas

To determine whether post-transcriptional splicing of key transcripts may impact cell state programs, we performed long read sequencing (PacBio^97,98^) on the barcoded full length cDNA from GoT-VDJ experiments (samples HL06R, HL08, and HL11) and analyzed the data via IsoQuant^99^ (**Extended Data Fig. 13C-G**). HRS cells exhibited a greater number of isoforms per gene compared to B cells, both for canonical and novel isoforms (**Fig. 5A, Extended Data Fig. 13H-J**). 39% of isoforms (34,654) were identified as novel, following removal of isoforms that may represent a fragment of the known transcripts (**methods, Extended Data Fig. 13G**). To identify differentially expressed isoforms between HRS and B cells, we further restricted the reads to those that contain the isoform-defining junctions (**methods**). We identified 1,939 differentially upregulated novel isoforms in HRS cells, most of which (1,352) were predicted to result in loss-of-function due to exon exclusion of functional domains and/or early truncating stop codon (**Fig. 5B, Supplementary Table 9**). Approximately, 10% of the novel isoforms overlapped with de-repressed transposable elements (**Extended Data Fig. 13K**). Gene set enrichment analysis of the upregulated novel isoform genes in HRS cells revealed genes in the G2M checkpoint pathway (**Fig. 5C**). These isoform transcript count (UMI) relative to total transcript counts for the given gene were elevated in the NF-κB^HIGH^ and neural HRS cells (**Fig. 5D**, as were for all novel isoforms, **Extended Data Fig. 13L-M)** suggesting alternative splicing may represent another mechanism of cell cycle entry suppression. We further hypothesized that the loss-of-function isoforms may be enriched for genes frequently mutated in lymphomas^9,100^, and identified 24 upregulated novel isoforms of 17 such genes in HRS cells (**Fig. 5B**). These included *TNFAIP3, IRF4* and *PARP2* isoforms that excluded key functional domains and were dynamically expressed in HRS cell states (**Fig. 5B,E**). As noted above, *TNFAIP3* is one of the most frequently mutated genes in HL, whose loss-of-function results in elevated NF-κB signaling; whereas the mutant cell frequency in HRS cell states could not explain the presence of HRS cells with markedly elevated NF-κB pathway, dynamic expression of the novel *TNFAIP3* isoform missing key zinc finger domains^101,102^ may facilitate HRS cell state transitions between high and low NF-κB activation (**Fig. 5E**). Similarly, the novel *IRF4* isoform that lacks its DNA binding domain^103,104^ may help suppress interferon-stimulated genes in NF-κB^HIGH^ and neural HRS cells (**Fig. 5E**). These data demonstrated a dynamic regulation of novel alternative splicing events that may underlie the heterogenous HRS cell states.

**Fig. 5.**
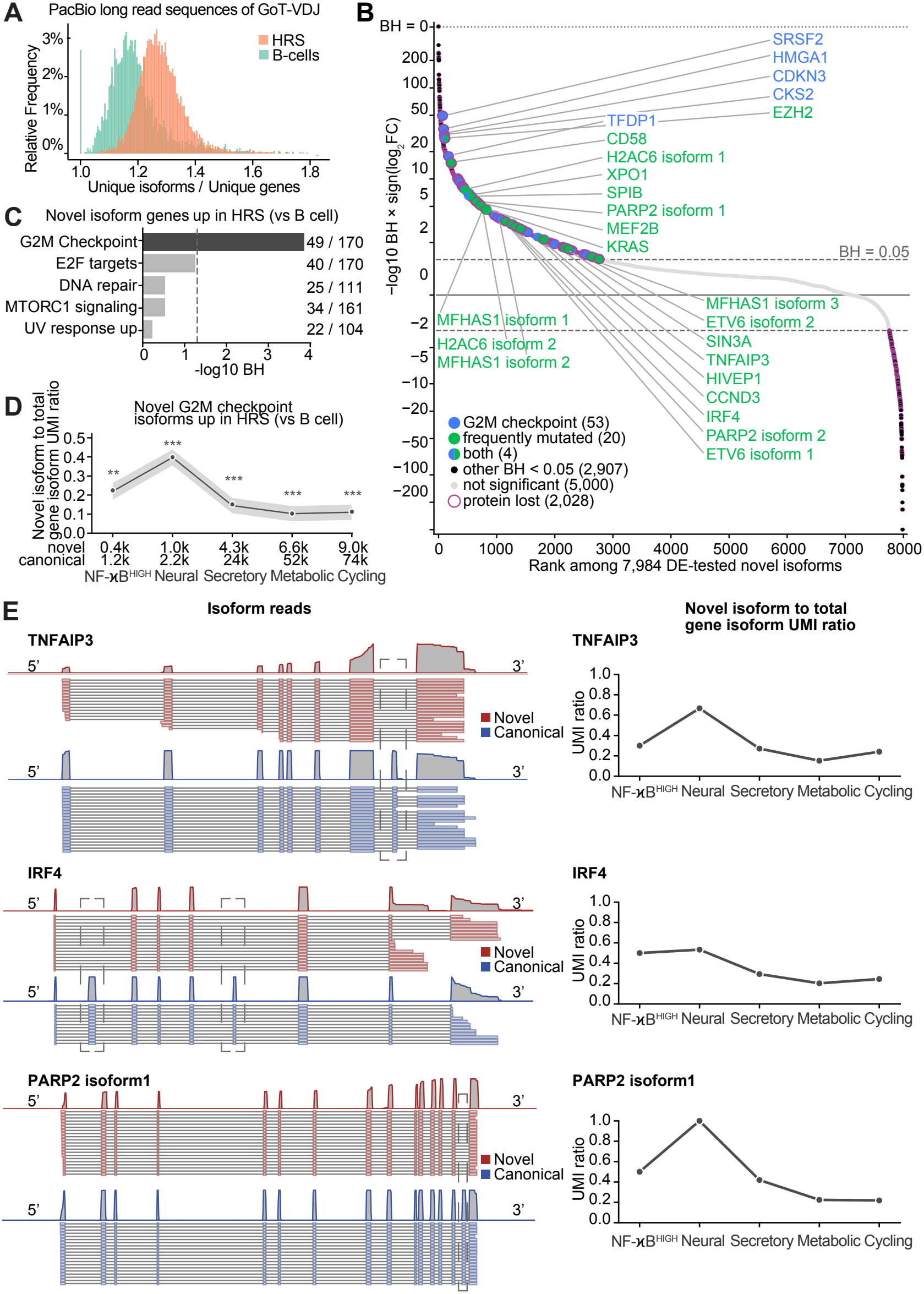
HRS cells express loss-of-function isoforms of genes frequently mutated in lymphoma. **A**. Histogram showing the ratio of the number of unique isoforms to the number of unique genes per cell across all profiled patients. **B**. Rank plot showing novel isoforms tested for differential expression between HRS cells and B-cells (n = 7,984 isoforms, 3 patient samples), ranked by sign of log fold change multiplied by -log_10_ of BH-adjusted P-value. P-values from LMM test. Isoforms upregulated in HRS cells colored by gene set: MSigDB Hallmark G2M checkpoint (blue), frequently mutated in lymphoma (green; see **methods**) or both. Black, other isoforms with BH-adjusted P-value < 0.05; grey, not significant. Purple outline (protein lost), significant isoforms whose longest open reading frame lacks part or all of the closest reference protein. BH, Benjamini-Hochberg-adjusted P-value. **C**. Bar plot showing over-representation pathway analysis of genes with novel isoforms upregulated in HRS cells compared to B-cells (n = 1,562 genes). Pathways from MSigDB Hallmark. Background, genes with any isoform detected in at least 5 HRS cells or 5 B-cells (n = 10,372 genes). Numbers at the right of each bar, genes with upregulated novel isoforms / background genes in each pathway. **D**. Line plot showing the ratio of novel isoform UMIs to novel plus canonical isoform UMIs per HRS cell in each state, for novel isoforms of G2M checkpoint genes upregulated in HRS cells (n = 57 isoforms from 49 genes). Band, 95% confidence interval. P-values from LMM comparing one HRS cell state with the other four states. *: BH-adjusted P-value < 0.05, **: BH-adjusted P-value < 0.01; ***: BH-adjusted P-value < 0.001. Numbers, total novel (top) and canonical (bottom) isoform UMIs. **E**. Long-read alignments supporting the novel (red) and canonical (blue) isoforms of *TNFAIP3* (top), *IRF4* (middle) and *PARP2* isoform 1 (bottom) (left panels). For each isoform, the coverage track (top) and representative reads (bottom) are shown from 5′ to 3′. Dashed brackets, regions that differ between the novel and canonical isoforms. Line plots showing the novel isoform UMI ratio for each of the novel isoforms in each HRS cell state (right panels).

### HRS cell states recruit distinct local immune microenvironment

Differential regulation of inflammatory signaling pathways in the HRS cell states suggested that the HRS cell states may occupy a distinct local TME. To address this hypothesis, we first leveraged the HRS-immune (HRS-T-cells and HRS-monocytes) that were also captured within the FACS-isolated cell populations (**Fig. 6A-B, Extended Data Fig. 14A**). While HRS-T-cell complexes (‘T-cell rosettes’) are well-appreciated to be present following FACS^105^, we assessed whether the HRS-T-cell complexes are native to the tumor or represent technical doublets (common in droplet-based scRNA-seq). We determined the proportion of clonally-expanded T-cells in groups with HRS-T-cell complexes compared to those with only dissociated T-cells by analyzing T-cell receptor clonality via V(D)J-seq of GoT-VDJ. We reasoned that technical doublets would demonstrate a similar proportion of clonally expanded T-cells as background T-cell singlets. Instead, clonally expanded T-cells were enriched in complexes with HRS cells, compared to background T-cells, suggesting that the HRS-T-cell complexes were derived from the tumor (**Fig. 6C, Extended Data Fig. 14B-C**). Analysis of the transcriptional profiles of the HRS-CD4^+^ T-cell complexes highlighted two main HRS populations interacting with distinct immune cell subtypes, one with the NF-κB^HIGH^ and neural transcriptional program and another in a proliferative and metabolic state (**Extended Data Fig. 14D-E**). Overlaying T-cell subtype signature scores onto the HRS-T-cell complexes revealed that the complexes with the NF-κB^HIGH^ and neural HRS cells displayed memory and helper CD4^+^ T-cell gene signatures (**Fig. 6D, Extended Data Fig. 14F-I**). In contrast, the cycling and metabolic HRS cells were associated with regulatory CD4^+^ T-cell (Treg) gene signatures, which also displayed elevated expression of PD-1, consistent with the upregulation of interferon signaling and MHC class II expression in these HRS cells (**Fig. 4I, Fig. 6D, Extended Data Fig. 14D-I**). This contrasting pattern of interaction was also consistent with the cytokines and chemokines expressed in each cell state (**Extended Data Fig. 14J**). Cycling HRS cells expressed higher levels of cytokines and chemokines that induce (*EBI3*)^106-109^ or attract (*CCL17, CCL22, CXCL10, CXCL9*)^110-115^ Tregs and those that suppress helper T-cells (*IL13*)^116^. On the other hand, NF-κB^HIGH^ HRS cells expressed pro-inflammatory cytokines that can induce a memory/helper CD4^+^ T-cell state (*TNF, IL6*)^117-121^ (**Extended Data Fig. 14J**).

**Fig. 6.**
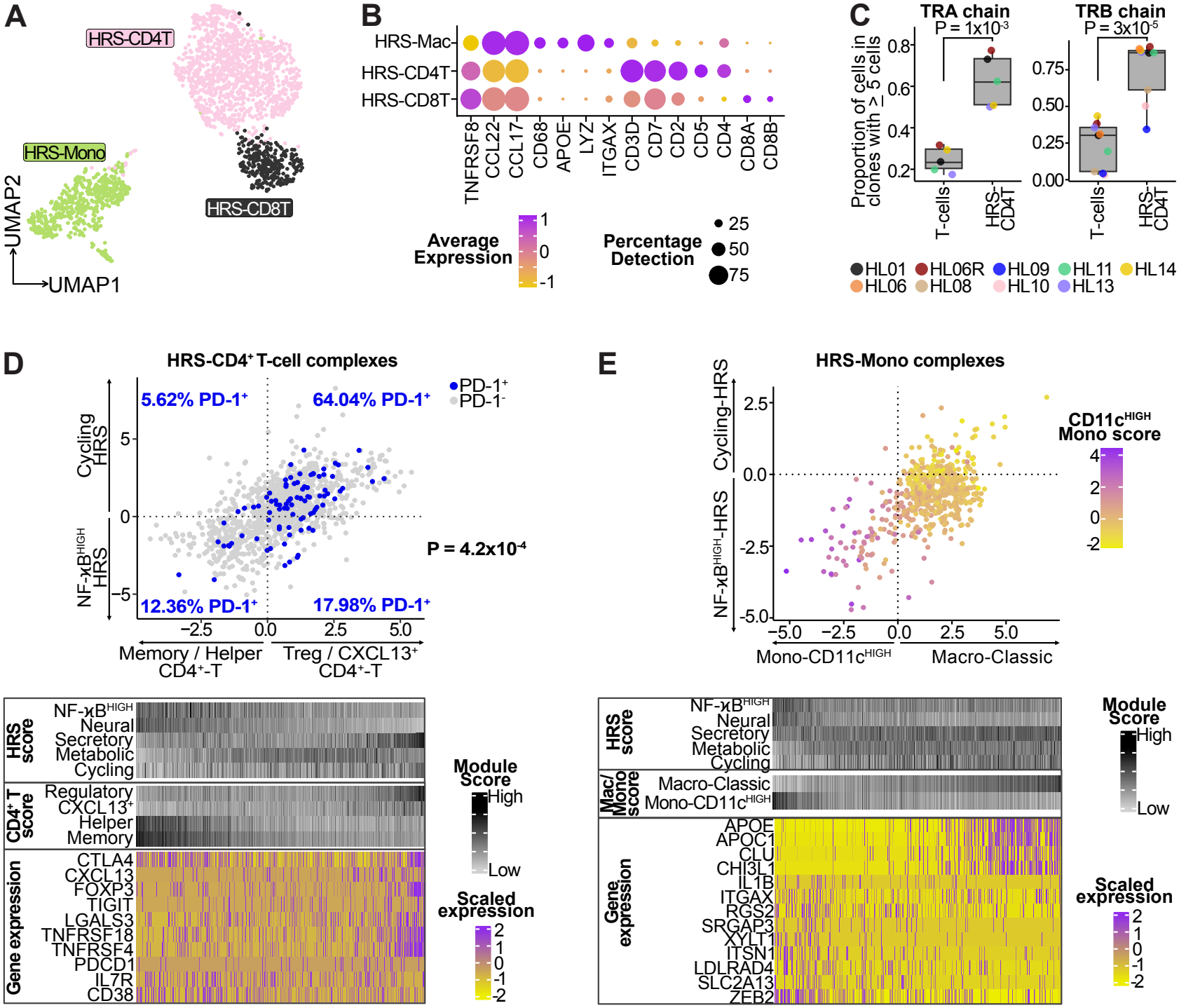
HRS cell states interact with distinct immune cells. **A**. UMAP of HRS-immune complexes captured using GoT-VDJ. HRS-Mono, HRS cells with interacting monocytes; HRS-CD4T, HRS cells with interacting CD4^+^ T-cells; HRS-CD8T, HRS cells with interacting CD8^+^ T-cells. **B**. Dot plot showing expression levels of classic HRS, T-cell and macrophage markers. **C**. Box plots showing proportion of cells in TCR clones with at least 5 cells. Clones are defined as a group of at least 5 cells sharing the same VJ or VDJ genes for the TRA or TRB chain. P-value from one-sided Fisher’s exact test comparing the proportion of cells in HRS-T-cell clones vs T-cell clones without HRS, considering only clones with at least 5 cells. **D**. Plots showing score difference of NF-κB^HIGH^ and cycling HRS states relative to score difference of regulatory/CXCL13^+^ and memory/helper CD4^+^ T-cells (top panel). Cells corresponding to HRS-CD4^+^ T-cell complexes shown. Module scores based on genes upregulated in one HRS cell state relative to all other HRS cells or in one T-cell subtype relative to all T-cells (LMM test, BH-adjusted P-value < 0.05, log_2_(fold change) > 0.5). Percentage of PD-1-expressing cells in each quadrant highlighted in blue. P-value from Fisher exact test comparing PD-1-expressing cells in each quadrant. Heatmap of HRS-CD4^+^ T-cell complexes showing signature scores and gene expression (bottom panel). **E**. Plots showing score difference of NF-κB^HIGH^ and cycling HRS states relative to score difference of classic macrophages and CD11c^HIGH^ monocytes (top panel). Cells colored by their module score for the CD11c^HIGH^ monocyte signature. Cells corresponding to HRS-monocytes complexes shown. Module scores based on genes upregulated in one HRS cell state relative to all other HRS cells or in one macrophage/monocyte subtype relative to all macrophage/monocytes (LMM test, BH-adjusted P-value < 0.05, log_2_(fold change) > 0.5). Heatmap of HRS-monocytes complexes showing signature scores and gene expression (bottom panel).

We also identified a population of HRS cells complexed with monocytes (HRS-monocytes, **Fig. 6A-B**). To determine whether these complexes may also be native to the tumor, we performed differential expression analysis between either HRS-monocytes versus dissociated HRS cells or HRS-monocytes versus dissociated monocytes/macrophages, and intersected the differentially expressed genes to identify genes specifically upregulated in HRS-monocytes. This analysis highlighted an extracellular matrix degrading enzyme, *CHIT1*, as highly expressed in macrophages interacting with HRS cells (**Extended Data Fig. 14K-L**). IHC of CHIT1 protein in HL patient tissues revealed CHIT1^+^ cells adjacent to HRS cells, supporting the enrichment of tumor-native HRS-monocyte complexes (**Extended Data Fig. 14M**).

Analysis of the HRS-monocyte complexes with respect to the monocyte subtypes and HRS cell states also highlighted two dichotomous groups, with NF-κB^HIGH^ and neural HRS cells associated with pro-inflammatory CD11c^+^ monocytes^122-127^, and cycling and metabolic HRS cells with classic macrophages with an anti-inflammatory profile (e.g. upregulation of *CLU, C1QB*^*128,129*^, *APOE*^*128,129*^, *ALOX15*^*130*^; **Fig. 6E, Extended Data Fig. 14N-P**). HRS-monocyte complexes with CD11c^*+*^ monocyte signature score also exhibited higher levels of *IL1B*, shown to characterize a subpopulation of monocytes resistant to anti-PD-1 therapy in HL patients^27^ (**Fig. 6E**). These data suggested that anti-PD-1 treatment may be effective in targeting the metabolic and cycling HRS cells that interact with PD-1^+^ T-cells, while NF-κB^HIGH^ and neural HRS cells may be protected in their TME niche, enriched with CD11c^+^ monocytes and depleted of PD-1^+^ T-cells, resulting in the frequently observed progression of disease following initial response to checkpoint inhibition monotherapy^27,131-134^.

### Genotyping of Spatial Transcriptomics reveals patterns of tumor organization and growth

To determine how the dynamics of HRS cell states and clones may shape the tumor architecture, we developed Genotyping of Spatial Transcriptomes (GoST; **Fig. 7A**) by adapting a probe-based spatial platform (Visium High Definition, 10x Genomics), which captures gene-specific probes in thousands of barcoded 2 µm spots^135^. Briefly, for each gene, a 25 bp left-hand side (LHS) probe and the adjacent 25 bp right-hand side (RHS) probe hybridize to the complementary sequence of mRNA and ligate; the ligated probes are subsequently barcoded and become the substrate for library construction^135^. We incorporated a custom pool of genotyping probes (both for wildtype and mutated sequence) that ligate at the mutation loci in addition to the standard transcriptomic probes (**methods**). GoST enabled us to determine the spatial localization of cell types and cell states and their mutational status (**Fig. 7A**). We applied GoST to formalin-fixed paraffin-embedded tissue from three diagnostic biopsies and one relapsed tumor (**Extended Data Fig. 15A-C**). We first annotated the barcoded spots as HRS cells and other main cell types via spot deconvolution (Stereoscope^136^) using scRNA-seq reference data through the GoT-VDJ experiments and publicly available datasets^24,137-141^ (for cell types not identified in the GoT-VDJ data; **Fig. 7B, Extended Data Fig. 15D-E, methods**). The results were validated via an orthogonal pipeline (RCTD^142^; **Extended Data Fig. 15F**). To further ascertain the HRS cell assignment, HRS cells were identified based on morphology using the corresponding H&E images, showing significant overlap in positions with HRS cells determined by transcriptomics data (**Extended Data Fig. 15G**). We also confirmed cell type identities by performing IHC of lineage-specific protein markers CD30 (HRS cells), CD20 (B-cells), CD3 (T-cells), CD68 (macrophages) and CD123 (pDCs) on tissue sections from the same tumor block, which revealed a similar pattern of cell distributions as the main cell types identified using GoST (**Extended Data Fig. 15H**).

**Fig. 7.**
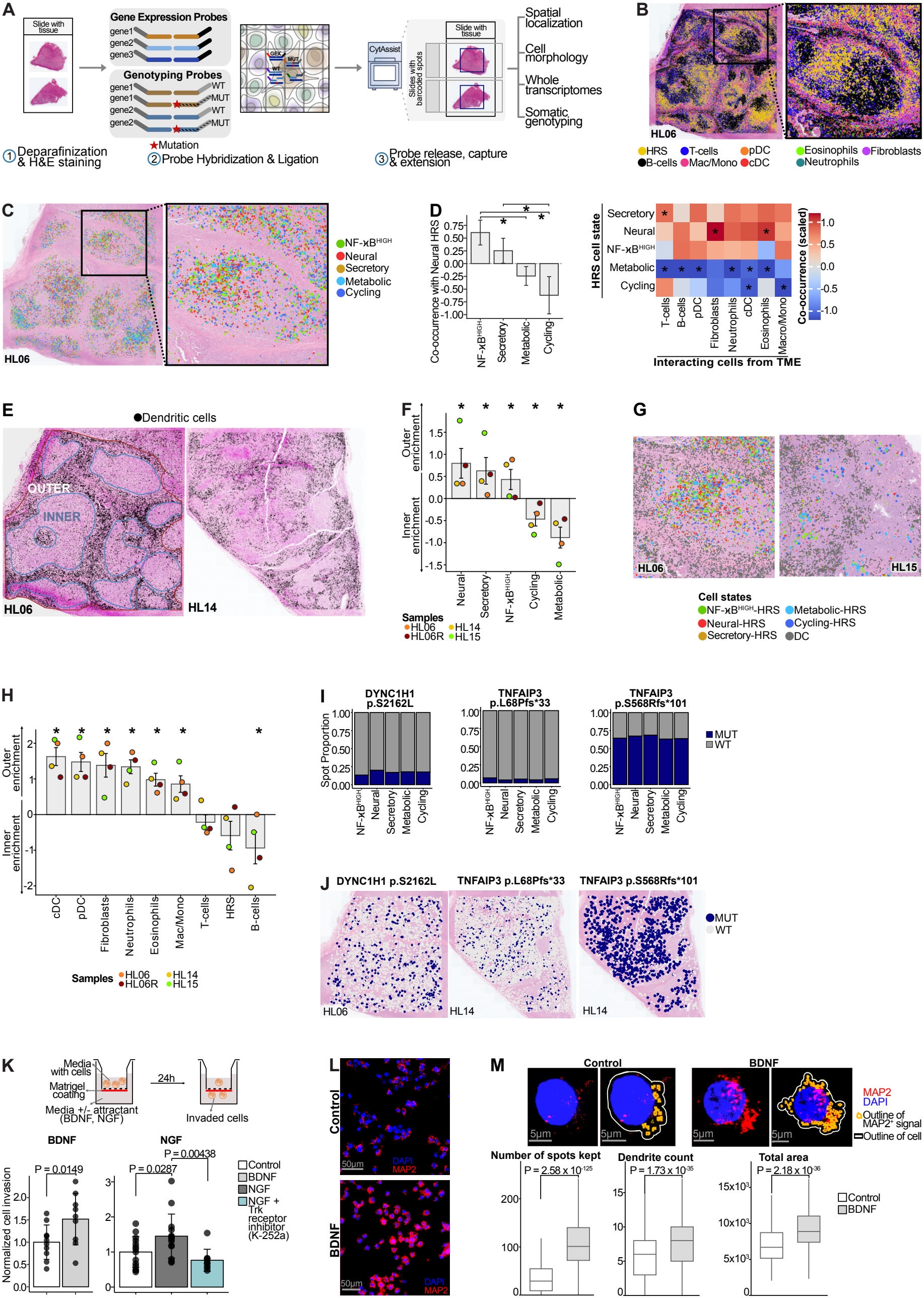
Genotyping of Spatial Transcriptomes provides evidence of HRS cell motility. **A**. Schematic of Genotyping of Spatial Transcriptomes (GoST) via Visium High Definition platform performed on HL samples. **B**. Tissue image overlaid with main cell type assignment after spot deconvolution using the Stereoscope analytical pipeline (see **methods**). One representative sample shown. **C**. Tissue image overlaid with HRS cell state assignment. HRS cell state assignment based on expression levels of genes differentially expressed between one HRS cell state and all other HRS states from the scRNA-seq data. One representative sample shown. **D**. Co-occurrence of HRS cell states or of HRS cells and immune cells. Left panel: Bar plot showing co-occurrence of neural HRS cells and other HRS cell states. P-values from t-test. *, P-value < 0.05. Right panel: Heatmap showing co-occurrence of HRS cell states and immune cells. P-values from likelihood ratio test of LMM comparing co-occurrence of each HRS cell state against each immune cell types. *, P-value < 0.05. **E**. Schematic illustrating selection of inner and outer regions based on dendritic cells. Representative sample with nodular foci detected (left panel) or not (right panel). **F**. Bar plot showing log_2_-transformed fold change of percentage of each HRS cell state between inner versus outer regions of nodules as defined in **Fig. 7E**. P-value from likelihood ratio test of LMM with/without region, *, P-value < 0.05. **G**. Tissue image overlaid with HRS cell state assignment for one nodule from two representative samples. **H**. Bar plot showing log_2_-transformed fold change of percentage of each main cell type between inner versus outer regions of nodules as defined in **Fig. 7E**. P-value from likelihood ratio test of LMM with/without region, *, P-value < 0.05. **I**. Bar plots showing proportion of mutant cells detected in each HRS cell state. **J**. Tissue image overlaid with mutational status for each mutation targeted via GoST. **K**. Scheme depicting experimental workflow for transwell cell invasion assay (top panel). Bar plots showing normalized number of L-1236 cells that invaded through matrigel-coated transwells when 10ng/mL BDNF or 25pg/mL NGF is used as attractant (bottom panel respectively). Cell counts relative to average counts in control condition (vehicle-treated). Right panel also includes normalized cell counts when cells are treated with 100nM of a Trk receptor inhibitor, K-252a. Mean +/-SD shown. n = 9-10 (control or BDNF) or 9-14 (control, NGF or NGF and K-252a-treated cells) biological replicates. P-value from likelihood ratio test of LMM with/without treatment. Only significant comparisons shown. **L**. Representative images of immunofluorescent (IF) MAP2 staining, a neural dendritic marker, in L-1236 cells treated with BDNF (20ng/mL, 24 hours) or not (bottom and top panels, respectively). Nuclei are shown in blue. **M**. Representative images of a control- or BDNF-treated cell as in **Fig. 7L** (top panels). For each condition, left image shows a cell and right image shows the metrics used to assess the cell’s dendritic measures. Yellow dots mark the spots retained in the analysis, whereby a spot corresponds to a positive MAP2 IF signal around the cell but not in nucleus. White line delineates the region considered for calculating the buffered union area (area covered by the nucleus and the kept spots). The cell area reflects the union of size for all positive signals and the cell. Box plots show cell-level measurements for Control and BDNF conditions (outliers hidden). Cells were downsampled to the same number per condition within each experiment (max 200; n = 179, 200, 200 and 84 cells for replicates 1–4). P values were calculated by likelihood-ratio tests of linear mixed-effects models with condition as a fixed effect and biological replicate as a random effect.

HRS cells were distributed in nodular foci (**Fig. 7B, Extended Data Fig. 15D**), as previously appreciated. To determine the spatial localization of the distinct HRS cell states, we assigned HRS cells to each state via cell state signature scores from the GoT-VDJ data. Distinct HRS cell states were admixed in close proximity to each other, supporting the presence of active cell state transition and plasticity, as revealed by endogenous lineage tracing via V(D)J-seq (**Fig. 7C, Extended Data Fig. 16A-D**). Co-localization analysis revealed that neural HRS cells were frequently identified together with NF-κB^HIGH^ and secretory HRS cells, away from metabolic and cycling HRS cells (**Fig. 7D**, left), consistent with the dichotomous interferon signaling status (**Fig. 4I-J**) and local microenvironments observed in immune complexes (**Fig. 6**). Consistently, neural HRS cells were associated with a distinct microenvironment that was enriched for eosinophils and fibroblasts while secretory HRS cells co-localized more frequently with T-cells (**Fig. 7D**, right). Furthermore, visual examination of the GoST data revealed that classic dendritic cells (DC) outlined nodular foci of HRS cells, even in those lymphomas without well-developed fibrosis outlining the nodules (**Fig. 7E, Extended Data Fig. 16E**). We therefore defined inner (DC-depleted) and outer (DC-enriched) regions and evaluated the HRS cell state and TME cell composition (**Fig. 7E-F**). Neural and secretory HRS cells were preferentially enriched in the outer regions in contrast to metabolic and cycling cell states which were enriched within the nodules (**Fig. 7F**). Consistent with the HRS cell-TME co-localization analysis (**Fig. 7D**), the periphery was enriched in macrophages, neutrophils, eosinophils and fibroblasts (**Fig. 7G-H**). Neural HRS cells specifically expressed *IL-15* and *IL-26* (**Extended Data Fig. 14J**), known to activate and recruit monocytes and neutrophils^143-149^. We further confirmed that PD-1^+^ CD4^+^ T-cells were enriched in nodular foci of HRS cell proliferation and associated with cycling and metabolic HRS cell states, rather than the neural HRS cells in the outer regions, consistent with what we observed in the HRS-immune cell complexes in **Fig. 6** (**Extended Data Fig. 16F-G**). These findings suggested that neural HRS cells extended beyond the nodular foci of proliferation, potentially through the dendritic processes that enable mobility through tissue.

To test the ability of HRS cells to migrate and admix between nodular foci of proliferation, we applied GoST to three subclonal somatic mutations, *DYNC1H1* p.S2162L, *TNFAIP3* p.L68Pfs*33 and *TNFAIP3* p.S568Rfs*101, from two HL samples (**Supplementary Table 1**). Identifying the spatial localization of the genotypes of HRS cells would provide insights into the manner of tumor growth. Tumor growth through local cell division alone would lead to enrichment of subclonal mutations private to the nodular foci, whereas the presence of subclonal mutations dispersed throughout the tissue would indicate the admixture of clones between nodular zones of proliferation and provide evidence for tumor cell motility. As validation of the method, overlaying the genotyping data to the spatial transcriptomics data demonstrated that the mutations were restricted to the expected sample (despite addition of genotyping probes to all samples) and to HRS cells (**Extended Data Fig. 16H-I**). Consistent with cell state plasticity, the mutations were not restricted to any HRS cell state (**Fig. 7I**). Importantly, subclonal mutations were distributed evenly throughout the tissue, and not clustered in individual nodules, providing evidence for dynamic motility of HRS cells and rather than growth by local cell division alone (**Fig. 7J**).

As HRS cells do not exhibit the typical hematogenous or lymphatic pattern of tumor spread, these data suggested that HRS cell motility may have been promoted through the dendritic cytoskeletal changes enabled by the neural lineage program. The motility of neural HRS cells may provide the mechanism of the contiguous pattern of tumor spread and invasion into adjacent tissue that is unique to HL. Consistently, brain-derived neurotrophic factor (BDNF)^150-153^ and nerve growth factor (NGF)^154^ promoted HL (L-1236) cell motility across matrigel-coated transwells, which was inhibited by an NGF receptor blocker (**Fig. 7K, Extended Data Fig. 16J**). BDNF also enhanced cytoplasmic size and density of dendritic structures, as measured by the neural cytoskeletal protein MAP2 (**Fig. 7L-M**), consistent with its role in neurite outgrowth^155,156^. These data indicated that neural differentiation facilitates cytoskeletal remodeling and dynamic mobility of HRS cells.

In summary, the integration of single-cell and spatial multi-omics data identified HRS cell state plasticity and neural lineage differentiation via dynamic transcription factor and alternative splicing regulation of inflammatory genes, providing a unifying molecular mechanism behind the pathognomonic tumor architecture and growth pattern of HL.

## DISCUSSION

HL was first systemically described by Sir Thomas Hodgkin almost 200 years ago in 1832. Deciphering the molecular drivers of HL has been challenged by the rarity of HRS cells. We overcame this limitation through FACS-isolation of HRS cells^3,6^. However, genetic interrogations through whole exome and genome sequencing did not reveal HL-specific mutational signature, but rather mutations shared by non-Hodgkin lymphomas^3-6^. Thus, mutations could not explain the pathognomonic features of HL. To uncover the molecular drivers of HL, we developed GoT-VDJ and GoST that provided a high-resolution co-mapping of HRS cell states with their somatic mutation status and lineage histories or spatial localization, respectively. GoT-VDJ revealed unprecedented HRS cell state heterogeneity that was de-coupled from the mutation status. While the neural lineage transcriptional program was globally upregulated in HRS cells compared to B-cells, it was robustly upregulated in a subset of HRS cells. It has long been appreciated that HRS cells lose B-cell defining phenotypes^16,157^; our studies showed that HRS cells exhibit not only the loss of cell identity features but the adoption of another. Importantly, the neural phenotype was cell intrinsic, as it was preserved in HL cell lines.

Our data indicated that the adoption of the neural lineage facilitated a synapse-like secretory program to efficiently secrete abundant cytokines and chemokines for recruiting the immune microenvironment. Additionally, unlike non-Hodgkin lymphomas that display lymphatic pattern of spread, HL exhibits a contiguous pattern of tumor invasion and spread. Development of the dendritic processes of HRS cells may enable the ability of HRS cells to migrate through tissue and invade adjacent tissue. The ability to map the spatial localization of cell state and genetic identities through GoST provided evidence for the dynamic motility of HRS cells. Neural HRS cells were enriched outside nodular foci of proliferation, suggesting their ability to migrate through tissue. Furthermore, evolutionarily recent subclones were not restricted to tissue subregions, but were dispersed throughout the tissue, supporting the active mobility of HRS cells. Neural HRS cells were associated with fibroblasts and myeloid cells, reminiscent of wound healing activities and implicating their recruitment for adjacent tissue invasion. Therefore, while lineage plasticity mediates therapy-resistance in advanced cancers, including ‘neuroendocrine’ differentiation of epithelial tumors^158-160^, neural differentiation in treatment-naive HL highlighted entirely distinct roles for lineage plasticity.

Major efforts are advanced to enable endogenous lineage tracing in primary cancer tissues, as they provide critical insights into the evolutionary steps in cancer development^161-165^. We leveraged the presence of ongoing somatic hypermutation to lineage trace primary tumor cells at an unprecedented resolution by incorporating V(D)J-seq to GoT. Co-mapping lineage histories and cell states demonstrated the presence of lineage and cell state plasticity. GoT-VDJ thereby identified cell state plasticity as the means to enable the activation of distinct cellular programs to co-exist, including NF-κB and JAK-STAT programs. While mutations in genes that activate the NF-κB and JAK-STAT signaling pathways are the two most frequent genetic anomalies in HL^14^, mutations in both pathways are not typically observed in the same tumors in non-Hodgkin lymphomas^100^. Our studies revealed that the two transcriptional programs are not uniformly activated but dynamically regulated in distinct cell states: NF-κB pathway elevated in the NF-κB^HIGH^ HRS cells and JAK-STAT signaling upregulated in the neural state. These distinct inflammatory signaling patterns could not be explained by their mutation status, but rather, at least in part, by the dynamic expression of novel loss-of-function isoforms of genes such as *TNFAIP3* and *IRF4*, frequently mutated in lymphomas.

SOX5, a transcription factor critical for neural cell development^53-60^, was highlighted as mediating neural differentiation and modulating interferon response. Notably, SOX5 has been implicated in proliferation, motility and therapy resistance in other cancer types, such as prostatic adenocarcinomas^166-168^. Targeting the neural phenotype therefore represents a potential avenue for a targeted treatment strategy. Inducing the loss of the neural features in HRS cells, for instance, may render a more durable response to checkpoint inhibitors. Mechanistically, SOX5 expression was partially regulated by de-repression of retroelements, consistent with previous studies demonstrating a regulatory element function of activated retroelements in cancer^79-90,169-171^. Significant overlap of the transcribed retroelements with the regulatory regions of neural genes suggested that neural gene expression may be globally facilitated by retroelements. Global de-repression of retroelements was specifically observed in the NF-κB^HIGH^ and neural HRS cell states. c-JUN/c-FOS was elevated in NF-κB^HIGH^ HRS cells and regulated SOX5 expression in an HL cell line. These data suggested that NF-κB^HIGH^ HRS cells may facilitate the induction of neural lineage gene program, consistent with studies showing cellular trans-differentiation in cancers under inflammation^160,172-175^.

Four histologic subtypes of HL are described based on the TME, i.e. nodular sclerosis, mixed cellularity, lymphocyte-rich, and lymphocyte-depleted, of which nodular sclerosis HL consists the majority and lymphocyte-depleted HL are rare. Only lymphocyte-depleted HL, or monocyte/macrophage enriched, is of clinical significance with a poor prognosis^176-180^. Our single-cell and spatial data indicated that HRS cell states and TME architecture were uniform regardless of the presence of mature fibrotic bands of nodular sclerosis HL, potentially explaining why the three pathologic subtypes (except lymphocyte-depleted) do not exhibit distinct clinically-relevant behaviors. Moreover, HL is frequently associated with EBV infection, especially HL cases from sub-Saharan Africa, and display EBV RNA expression in HRS cells^181-183^. Our studies identified consistent HRS cell state plasticity across EBV^+^ and negative cases. A prior report indicated that B-cells transformed with EBV exhibit aberrant neural gene expression^184^, suggesting that EBV infection may enhance the neural differentiation program in the lymphoma cells upon acquisition of somatic mutations, skewing the cancer phenotype toward HL. Indeed, EBV^+^ HL cases harbored fewer number of mutations compared to EBV-negative cases^185^, suggesting that gene expression de-regulations by EBV may facilitate HL development with fewer genetic aberrations.

HRS cell state heterogeneity with distinct local TME may help explain the observed therapy-response patterns. NF-κB^HIGH^ and neural HRS cells were enriched in the tumor regions with myeloid cells and specifically, inflammatory CD11c^+^ monocytes. The association of enriched monocytes/macrophages with poor prognosis^176-178^ may therefore be a surrogate for the enrichment of NF-κB^HIGH^ and neural HRS cells that may be less sensitive to standard chemo-radiation therapy, compared to the metabolic and cycling HRS cells. Our data may also explain why patients who respond to checkpoint inhibition appear to inevitably relapse, as NF-κB^HIGH^ and neural HRS cells are depleted of PD-1^+^ T cells. Further studies are required to establish these potential association with therapy response patterns.

To date, single-cell transcriptomic and proteomic studies of HL samples have been primarily focused on the TME, providing invaluable insights into its cellular composition (e.g. native TME composition, differences with reactive lymph nodes or NHL, differences between histology-based HL subtypes), as well as on the changes in circulating immune cells following PD-1 blockade therapy^26-28,186-193^. However, these studies did not specifically enrich for HRS cells, limiting their ability to reveal insights into the molecular underpinnings of HL pathobiology.

In conclusion, our single-cell and spatial multi-omics studies of primary HL identified neural lineage plasticity in HRS cells as the unifying molecular mechanism underlying HL tumor architecture. While genetics could not fully explain the cancer phenotype, lineage infidelity and aberrant isoform generation mediated cancer plasticity and behavior, in cooperation with genetic aberrations. This innovative conceptual framework of neural lineage adoption by a B-cell lymphoma extends beyond the current frontier of cancer neuroscience. Whereas prior literature on de-repression of neural genes has been largely studied in the context of therapy-resistance (e.g., as in neuroendocrine differentiation), these data in treatment-naïve HL reveal novel functional consequences of the neural differentiation program intrinsic to tumorigenesis. Specifically, these data provide a cohesive molecular mechanism underlying HL development wherein neural differentiation regulates immune-related signaling, tumor microenvironment and cytoskeletal remodeling for secretion and mobility. These findings support new therapeutic strategies that target the neural lineage program.

## METHODS

### Patient samples

The study was approved by the local ethics committee and by the Institutional Review Board of Weill Cornell Medicine and conducted in accordance with the Declaration of Helsinki protocol. Classic Hodgkin Lymphoma (HL) biopsy samples from 18 individuals were collected fresh or were viably cryopreserved at Weill Cornell Medicine or Memorial Sloan Kettering Cancer Center. All patients provided informed consent. Cells from 16 biopsy samples were included for GoT-VDJ experiments (from 15 individuals) and from five samples for snATAC-seq experiments. Four FFPE tissues from three individuals were included for GoST experiments. One representative sample was included for iDISCO experiment. **Supplementary Table 1** includes detailed clinical and sample information collected. Patients were chosen on the basis of sample availability. The cohort included 31.6% males and 68.4% females of median 21 years old, with 21.0% EBV-positive and 68.4% EBV-negative samples. Most samples were of the nodular sclerosis histological subtype, the most common HL subtype (**Supplementary Table 1**).

### Cell cultures

Hodgkin lymphoma (L-428, L-1236, Hs611.T) and B-cell Non-Hodgkin lymphoma (OCI-Ly7, Karpas-422) cell lines were cultured in defined medium at 37°C in 5% CO_2_. The L-428 and L-1236 cell lines were cultured in RPMI 1640 (Gibco #11668019) supplemented with 10% heat-inactivated FBS (Rockland Immunochemical, USA, #FBS-01-0500). The Hs611.T cell line was cultured in DMEM (Gibco #11995065) supplemented with 20% heat-inactivated FBS. OCI-Ly7 cell line, established from a patient with diffuse large B-cell lymphoma (DLBCL), was cultured in IMDM (Gibco #12440053) supplemented with 20% heat-inactivated FBS. Karpas-422 cell line, another DLBCL cell line, was cultured in RPMI 1640 (Gibco) supplemented with 10% heat-inactivated FBS and 1% penicillin/streptomycin. Number of viable cells was assessed once a week using the Trypan blue exclusion test (Trypan blue solution, ThermoFisher Scientific #T10282), whereby dead and live cells appear as blue and white cells respectively on the Countess3 automated cell counter (ThermoFisher Scientific). Dry cell pellets were prepared as follows for subsequent RNA or protein extraction. Cells were first collected in low-binding tubes and centrifuged at 300g for 5 min. Pellets were resuspended in PBS 1X and centrifuged again at 300g for 5 min for a total of three washes. Dry cell pellets were then stored at -80°C until use.

To evaluate the role of inflammation on the neural phenotype acquisition, L-428 cells were treated with DMSO or 40 μM T-5224 (Aladdin Scientific, #T414301), an AP-1 inhibitor^76-78^, for 48 hours and then collected as dry pellets for RNA extraction and bulk RNA-sequencing (see sections below for details). L-428 cells were also treated with 10ng/mL IL-6 (Miltenyi Biotec, #130-093-929) or PBS 1x as control for 24 hours and then collected as dry pellets for RNA extraction and RT-qPCR.

### Cell sorting

The HRS cell, B-cell, and T-cell sorting were performed as described previously^3,17^. Briefly, single-cell suspensions from HL tumors were either taken fresh or rapidly defrosted at 37°C and washed in 50 mL of RPMI-1640/20% fetal bovine serum solution. The cells were stained with an antibody cocktail composed of CD64 FITC (Beckman Coulter (BC), #IM1604U), CD30-PE (BC, #IM2033U), CD5-BV510 (BioLegend, #364018); CD40-PerCP-eFluor 710 (Invitrogen, #46-0409-42); CD20-PC7 (BC, #IM3629U); CD15-APC (Beckton-Dickinson (BD), #551376); CD71 APC-A700 (BC, #A97051); CD45 APC-H7 (BD, #641408), and CD95-Pacific Blue (Invitrogen, #MHCD9528). HRS cells were identified based on (1) bright expression of CD30, CD40, and CD95, (2) dim to negative CD20, variable CD45 and CD5 (due to rosetting), and (3) with increased forward and side scatter. In most cases, CD15 and/or CD71 expression were also used to confirm the HRS cells. B-cells were gated using bright CD20 expression, and T-cells using bright CD5 expression within the lymphoid cells. Bright CD15 was used to exclude granulocytes, if present. All sorting experiments were performed on an FACSAria-Fusion sorter (BD Biosciences) using a 130-μm nozzle at 12 psi and a 4-way purity, collecting HRS cells, B-cells, T-cells and others from the tumor using a 3-way sort.

### DNA-sequencing and somatic variant calling

DNA from sorted HRS-cells and paired T-cells or FFPE tissues was extracted using QIAmp DNA Micro Kit (Qiagen, #56304) following manufacturer’s recommendations. Targeted DNA-sequencing was performed for a lymphoma 481-gene panel via Cancer Personalized Profiling by Deep Sequencing (CAPP-Seq) as described previously^32,33^. Sequencing was performed using paired-end 150 bps on a NovaSeqXplus sequencer (Illumina).

Raw sequencing reads in BCL format were processed through bcl2fastq (Illumina, v.2.20) for FASTQ conversion and demultiplexing. After trimming the adaptors with cutadapt^194^ (v1.18), reads were aligned and mapped to the GRCh37/hg19 human reference genome by BWA MEM^195^ (v0.7.17). Picard Tools MarkDuplicates^196^ (v2.23.3) was then used to remove duplicated reads and GATK BQSR^197^ (v4.2.0.0) for base quality scores recalibration. Next, somatic variants were called on paired tumor and germline (T-cells) samples from each patient using VarScan2^198^ (v2.4.4) and Mutect2 (from GATK tool). The variants from the two tools were compared against a reference pool of variant calls for background correction and then annotated using Nirvana^199^ (v3.5.0). Finally, annotated variants were filtered to keep only those (1) located within the assay target regions, (2) that do not appear in the 1000 Genomes Project or gnomAD at a frequency greater than 5 x 10^-6^, and (3) that have a Varscan2 somatic p-value less than 10^-8^ and less than 40x variant reads in the normal sample; or have a somatic p-value between 10^-8^ and 10^-4^ as well as at least 6 alternate reads in the tumor sample and no alternate reads in the normal sample, or a tumor variant allele frequency at least 8 times larger than the normal variant allele frequency.

We focused on driver somatic mutations present in exonic regions of expressed genes and that are less than 1000 bp from the 5’ transcript end. Selected genotyping targets were a mix of clonal (e.g. *B2M* p.A8Lfs*36, *NONO* p.R153*) and subclonal (e.g. *EEF1A1* p.D97N, *NFKBIA* p.R245Sfs*39) mutations based on the bulk variant allele frequency (VAF) in cancer cells (**Supplementary Table 1**). Given the significant amount of DNA from non-neoplastic cells in the input for bulk sequencing, cancer cell fraction (CCF) was calculated by normalizing the VAF of a mutation to that of mutation with the highest VAF (clonal mutation) detected in the sample.

### GoT-VDJ experimental workflow

To simultaneously capture whole transcriptomes, genotypes and B-cell or T-cell receptor sequences (via V(D)J-sequencing) from the same cells, we advanced upon Genotyping of Transcriptomes (GoT)^10^ by incorporating V(D)J-sequencing to the same experiment (GoT-VDJ). HRS cells, B-cells, T-cells and remaining cells (i.e. myeloid cells) from the same individual were FACS-sorted as described above and pooled such that 75-100% of the sorted HRS cells were included together with B-cells and T-cells. Some samples were run on two lanes (**Supplementary Table 1**). The remaining HRS cells were used for DNA-sequencing as described above. The standard 10x Genomics Chromium 5′ (v.2 chemistry) was implemented according to the manufacturer’s recommendations up to the cDNA amplification step (10x Genomics, Pleasanton, CA). After cDNA amplification and SPRI bead (Beckman Coulter #B23317) cleanup, 10x scRNA-seq and V(D)J libraries were generated as recommended. A portion of the cDNA was used for somatic genotyping as previously described^10^. Briefly, to capture the somatic genotypes of cells, cDNA was amplified with a locus-specific amplification (11-13 PCR cycles), using the generic forward SI-PCR primer and a locus-specific reverse primer for each targeted mutation (see **Supplementary Table 10** for primer sequences). The amplified locus-specific cDNAs are then cleaned using SPRI purification to remove unincorporated primers. Finally, the targeted amplicon libraries are generated through a PCR performed with a P5 generic forward PCR primer together with an RPI-x primer as previously described^10^. The targeted amplicon libraries were spiked into the remainder of the gene expression and immuno-profiling libraries to be sequenced together on a NovaSeq 6000 (Illumina, San Diego, CA). The cycle settings were as follows: 28 cycles for Read 1, 90 cycles for Read 2, 10 cycles for i7 sample index and 10 cycles for i5 sample index.

### GoT-VDJ scRNA-seq data processing, alignment, cell-type classification and clustering

The pooled scRNA-seq and V(D)J libraries were processed with Cell Ranger (v7.0.0) using cellranger-multi pipeline and default parameters. The reads were aligned to the human genome GRCh38 with default parameters. To determine the Epstein-Barr virus (EBV) status of the samples, we captured reads mapping to EBV by aligning the scRNA-seq libraries to a custom Epstein-Barr virus (EBV) genome built using Cell Ranger (v7.0.0) and an EBV gtf file obtained from Dr. M. Luftig. To capture reads mapping to transposable elements (TE), the scRNA-seq libraries were aligned to the transposable elements (TE) genome reference^91^ using cellranger-count pipeline (default parameters) from Cell Ranger (v7.1.0). The TE genome contained the TE classes presented in **Extended Data Fig. 11A-D**.

The Seurat package^21^ (v4.3.0) was used for downstream analysis using default parameters unless specified. In brief, for individual datasets, cells with more than 20% mitochondrial gene percentage and less than 100 genes were filtered (**Extended Data Fig. 1A**). Gene expression matrices for individual samples were normalized, and top 2000 variable genes selected. Expression data was next scaled and principal component analysis (PCA) was performed such that the most variable genes were summarized into 30 principal components (PCs) and the cells visualized in a two-dimensional UMAP embedding. Graph-based Louvain clustering was implemented to distinguish transcriptionally distinct cell clusters. Clusters were manually assigned based on differentially expressed genes using the FindAllMarkers function using default settings (using top 2000 variable genes, in a minimum of 25% of cells, and log-transformed fold change of 0.25 as the threshold, using Wilcoxon rank sum test). The clusters were annotated according to expression of known canonical lineage markers (**Fig. 1C, Extended Data Fig. 1C**). Doublets were predicted using the scDblFinder^37^ (v1.12.0) and DoubletFinder^38^ (v2.0.3) R packages. To reduce the false positive rate in doublet calling, only cells marked as doublets by both tools and showing mixed lineage marker expression were removed from downstream analysis. Doublets were also identified based on B-cell or T-cell receptor sequences and excluded (see VDJ data analysis section for details).

For lineage subtype identification (**Fig. 2A, Extended Data Fig. 2-3**), cells from each main cell type lineage from each patient were integrated and underwent batch-correction within Seurat, which implements canonical correlation analysis (CCA) and the principles of mutual nearest neighbor. For HRS cells, the difference between the G2M and S phase scores was regressed out during the data scaling step, such that differences in cell cycle phase among proliferating cells are regressed out while maintaining the separation between cycling and non-cycling cells. Principal component analysis was performed using variable genes using recommended settings (i.e., top 2000 variable genes using variance stabilizing transformation). Clusters were manually assigned based on differentially expressed genes using the FindAllMarkers function using default settings (using top 2000 variable genes, in a minimum of 10% of cells, using Wilcoxon rank sum test). Lineage subtypes were annotated according to expression of known canonical markers (**Fig. 2B, Extended Data Fig. 2-3**). During this step, a subset of HRS cells displayed expression of mixed lineage markers (HRS and macrophage markers, HRS and T-cell markers or HRS and B-cell markers). Another subset of HRS cells expressed canonical B-cell genes and were excluded since we could not rule out the possibility that these cells are technical doublets rather than HRS cells with maintained B-cell features. On the other hand, HRS cells with macrophage or T-cell markers were separated out and labelled as HRS-immune complexes (HRS-macrophages, HRS-CD4^+^T or HRS-CD8^+^T) and further investigated. HRS-immune complexes were not included in **Fig. 2 and 3**. They were instead analyzed separately in **Fig. 6**. The T-cell population comprised of a majority of CD4^+^ T-cells including naive cells, memory cells, Th cells and three populations of Treg cells (*FOXP3*^+^, *CTLA4*^+^ and *LAG3*^+^) (**Extended Data Fig. 2A-C**), consistent with previous reports^16,187,200-203^. We also identified two immune-responsive CD4^+^ T-cell subpopulations, one upregulating the *CXCL13* cytokine and the other expressing high levels of interferon genes (**Extended Data Fig. 2A-C**). Among the CD8^+^ T-cell subpopulations, a higher proportion of cytotoxic T-cells was observed, in addition to the naive and memory cells (**Extended Data Fig. 2A-C**). Natural killer (NK) cells, characterized by high *XCL1, CTSW* and *GNLY* expression, represented another effector cell population present in many patient samples (**Extended Data Fig. 2A-C**). The myeloid cell population comprised of classic macrophages and monocytes, other subtypes characterized by high expression of extracellular matrix (ECM)-degrading enzymes (Macro-ECMdeg) and CD11c (Mono-CD11c^HIGH^) as well as dendritic cell (DC) subpopulations including plasmacytoid DCs, conventional DCs (cDC1 and cDC2) (**Extended Data Fig. 2D-F**). CD11c^+^ monocyte or monocyte-derived macrophage proportion has been shown to increase during inflammation in mice, macaques and humans^122-127^. Some DCs displayed an activated profile with high *FSCN1, LAMP3* and *CCR7*, similar to activated DC previously reported in HL^28^. A small subset of DCs was characterized by high *RORC* expression, and another one by *AXL* and *SIGLEC6* (RORC^+^ DC and A^+^S^+^ DC, respectively; **Extended Data Fig. 2D-F**). These two DC subpopulations were reported to stimulate T-cells and more specifically Th1 and Th17 effector function via differentiation to CD1c^+^ DCs (cDC2), a cell type reported to be near HRS cells^18,28,30,204,205^. Finally, among the non-malignant B-cells, we identified germinal center (GC) B-cells, B-cells in a pre-GC state, memory B-cells and plasma cells (**Extended Data Fig. 3A-C**). The HL samples also contained a high proportion of B-cells with an immune-responsive profile, i.e. activated B-cells and B-cells with high expression of immediate early response genes (Naive-IER), interferon signaling (IFN response) or stress response genes (HSP response) (**Extended Data Fig. 3A-C**).

### IronThrone-GoT for processing targeted amplicon sequences from GoT-VDJ and mutation calling

Analysis of the genotyping library was carried out as described previously^10^ using IronThrone pipeline v2.1^206^. Briefly, amplicon reads (Read 2) were screened for the presence of the primer sequence and the shared sequence (i.e., the expected sequence between the primer sequence and the mutation locus). Reads (Read 1) from GoT-VDJ experiments were also assessed for matching to the cell barcode list of the 10x dataset. A mismatch of 20% was allowed for all sequence matching steps. Only UMIs with at least 2 or more supporting reads were retained for genotyping assignments, after the UMI collapse algorithm, as previously described^206,207^. Filtered cells were then genotyped as follows: cells with at least one mutant UMI were categorized as mutant cells whereas cells with no mutant UMI and at least one wildtype UMI were identified as wildtype. The above thresholds (minimum reads per UMI and minimum mutant UMI per cell) were adjusted for some targets by using the immune cells (B, T and myeloid cells) as reference such that the specificity reaches at least 90%.

### Differential expression and gene set enrichment analysis

For statistical analysis, when the variable in question was cell type identity (e.g. HRS vs B-cells, neural HRS vs other HRS), cell type/state identity was entered as the fixed effect and samples as random effects in a linear mixed model. P-values were obtained from likelihood ratio tests of the full model with the effect in question against the model without the effect in question. Linear mixed effects analysis was performed using the lmerTest R package^208^ (v.3.1-3), as previously described for downstream GoT analyses^10,206^. The tested genes included the top 2,000 variable genes, which were filtered for those expressed in at least 10% of either group (unless specified otherwise). For comparison of secretory HRS cells to other HRS cells and of metabolic HRS cells to other HRS cells, individual genes with abs(avg_log_2_FC)> 0 and Benjamini-Hochberg (BH) adjusted p-value <0.05 were considered as significant. For all other comparisons, individual genes with abs(avg_log_2_FC)> 0.5 and Benjamini-Hochberg (BH) adjusted p-value <0.05 were considered as significant and kept for further analysis such as module scoring for neural-HRS upregulated genes.

Differential gene expression testing between two groups within an individual experiment (e.g. for identifying TEs deregulated in neural HRS versus B-cells) was performed using the logistic regression framework^209^. Heatmap and volcano plot visualizations of differentially expressed genes (DEGs) were generated using the ComplexHeatmap^210^ (v2.14.0) and EnhancedVolcano^211^ (v1.16.0) R packages, respectively.

Pathway enrichment analysis was performed using two strategies: over-representation analysis (ORA) or pre-ranked gene set enrichment approach (GSEA). The ORA was performed on up- or down-regulated genes, and all genes considered in the DE analysis as background using the clusterProfiler^212^ (v4.6.2) R package. Pre-ranked GSEA was performed on gene ranking based on the sign of the fold change * -log_10_(P-value), using the fgsea^213^ (v1.24.0) R package. Pathways considered included the canonical Hallmark pathway genes from MSigDB database or genes from Gene Ontology Biological Processes, unless specified otherwise.

### Gene module scoring

For examining gene module expression (e.g., neural-HRS upregulated gene signature), the function AddModuleScore within the Seurat package was used to calculate the relative expression of genes of interest for each cell. To calculate the module expression of cell-cycle related genes, G2M phase and S phase marker genes were used as available in Seurat with CellCycleScoring function. Briefly, all analyzed genes were classified into bins based on average expression, and for each gene in the module, random genes from the same expression bin as the gene of interest were selected as control genes, as previously described^214^. The expression of the control gene module was then subtracted from the average gene module expression of interest and considered as the module score.

### Single-nuclei ATAC-seq experimental workflow

Nuclei were isolated from FACS-sorted HRS cells, B-cells and T-cells according to 10x Genomics Demonstrated Low Cell Input Nuclei Isolation protocol. Single-nuclei ATAC-seq (snATAC-seq) was then performed using the 10x Genomics Single Nuclei ATAC chemistry (v.1.1), according to the manufacturer’s recommendations. In brief, nuclei were isolated, counted using the Countess automated cell counter, transposed and then loaded into the Chromium Chip H for droplet formation. DNA fragments were barcoded within the droplets. Libraries were then constructed and sequenced on a NovaSeq 6000, with cycle settings: 50 cycles for Read 1 and Read 2, 8 cycles for i7 sample index and 16 cycles for i5 sample index.

### snATAC-seq data preprocessing, alignment and cell type identification

Sequencing reads were aligned to the human reference genome GRCh38 (hg38) and quantified using cellranger-atac (v2.1.0). Mapped Tn5 transposase insertion sites were analyzed for each patient sample using Signac^215^ (v1.11.0) R package using default parameters unless otherwise specified. Cell quality in individual samples was assessed by examining the enrichment of fragments at transcriptional start sites compared to TSS-flanking regions (TSS enrichment), the ratio of mono-nucleosomal to nucleosome-free fragments (Nucleosome signal), the fraction of reads mapping to regions with artefactual signal (blacklist ratio) and the total number and percentage of fragments falling within ATAC-seq peaks (peak region fragments and percentage reads in peaks, respectively). Cells with fewer than 1000 distinct fragments or more than 50000 fragments, with < 40-50% reads in peaks, with blacklist ratio > 0.025-0.05, with enrichment at transcriptional start sites (TSSs) < 2-2.5 and with nucleosome signal > 2 were filtered out (**Extended Data Fig. 9A-C**). Peaks were called in individual samples using MACS2 peak caller^216^, and genes were annotated using EnsDb.Hsapiens.v86. Data normalization was performed using term-frequency inverse-document-frequency (TFIDF) and dimensionality reduction via singular value decomposition (SVD) followed by a non-linear dimension reduction, UMAP. Cells from each sample were then grouped based on chromatin accessibility profiles using graph-based clustering. Cell groups were manually labelled by performing differential chromatin accessibility analysis (using the FindMarkers function) and examining the accessibility at canonical lineage marker genes (**Extended Data Fig. 9D-F**). Copy number variation (CNV) inference via EpiAneuFinder^217^ (v0.1.0; default parameters) was used to confirm identity of HRS cells. Doublets were predicted using the scDblFinder pipeline and the amulet^218^ pipeline implemented within scDblFinder R package. Cells predicted to be doublets by both tools (combined p-value < 0.01) and showing mixed lineage marker accessibility were removed from downstream analysis.

To identify the TE regions differentially accessible between HRS cells and B-cells, differential chromatin accessibility analysis was performed focusing only on regions overlapping with TE coordinates.

### Motif enrichment analysis in snATAC-seq

Per-cell Transcription Factor (TF) motif activity score was calculated by running chromVAR^219^ (v1.20.2). We used the curated Cis-BP motif database^220^ which contains 1141 human TF motif position frequency matrices (PFMs). The function matchMotifs was first called to identify the motifs present in each peak (p-value = 5×10^-5^). A set of background peaks with similar GC content and average accessibility was internally picked and used for normalizing the deviation scores. Deviation Z-scores, namely bias-corrected deviation z-scores in accessibility from the expected accessibility based on the average of all the cells, were then calculated for each TF motif and each cell. To perform differential motif enrichment analysis, within a sample and on the deviation z-score computed by chromVAR, we applied the function FindMarkers in Signac (Wilcoxon Rank Sum test), where the average difference in z-score between the groups was calculated. To find over-enriched motifs for a group of genomic features (e.g. those more accessible in HRS-cells), the FindMotifs function was used, accounting for accessibility and GC content bias by randomly selecting accessible background peaks with similar GC content for each feature set.

### Transposable element analysis

A Fisher’s exact test was performed to compare the proportion of genes upregulated in Neural-HRS or B-cells whose regulatory regions overlap with TEs upregulated in Neural-HRS or B-cells (**Fig. 4C**). A random gene set was also used as control. The list of regulatory regions (promoter or enhancer regions) and their target genes was obtained from the GeneHancer database^221^, which merges annotations from multiple sources (e.g. ENCODE, FANTOM5, Ensembl Regulatory Build) with computational predictions and gene–enhancer associations supported by expression correlation, eQTLs, and chromatin interaction data. To identify and retain only high-confidence gene targets for each promoter/enhancer, we applied K-means clustering with k=2 to the list to group the inferred genes into two categories: high-confidence and low-confidence.

The proportion of TE regions more accessible in HRS cells (compared to B-cells or to random regions) that overlap with regulatory regions of genes upregulated in Neural-HRS (compared to other HRS cells) or with brain-elevated genes was compared using a likelihood ratio test of Linear Mixed Model (**Extended Data Fig. 11E-G**). For comparison to random regions, analysis was repeated 100 times (= 100 sets of random regions).

### Network-based influence analysis

To identify key transcription factors, we performed a co-expression network analysis on genes upregulated in neural HRS cells compared to B-cells via the scRNA-seq data. Pairwise gene correlations were first calculated using two complementary approaches: Pearson correlation coefficient (PCC) and Spearman correlation coefficient (SCC) for robust measure of co-expression. PCC captures linear relationships between gene expression levels, while SCC measures rank-based monotonic associations, thereby accommodating non-linear relationships. For each gene pair, PCC and SCC values were computed independently, then aggregated into a single correlation value by taking the mean of both coefficients. In the co-expression network, gene pairs were represented as edges, with genes as nodes. Next, the edges and nodes were filtered as follows: (1) edges with PCC and SCC of opposite signs were excluded, as these likely indicated spurious associations; (2) edges with correlation cutoff threshold < 0.1 were excluded to retain only edges with high aggregated correlation values; (3) only the major connected components comprising 40 or more nodes were retained in order to filter out small, isolated network fragments.

To quantify the centrality or influence of genes (i.e. the topological importance and functional relevance in the network) within the co-expression network, we employed network propagation with restart algorithm weighted by edge correlations^222^. The algorithm was implemented as described in Kong et al 2022^223^ using the NetworkX Python library^224^ (v3.5) with a restart rate of 0.15, consistent with default parameters in NetworkX and prior studies^223,225^. Differentially expressed genes identified through comparison of neural HRS cells versus B-cells were used as seed nodes for network propagation. Network propagation scores were standardized into z-scores to enable comparisons across genes and samples, and genes were ranked to provide a quantitative metric for assessing gene influence within the co-expression network.

### B-cell receptor (BCR) sequence analysis

Single-cell V(D)J-seq was incorporated in GoT (GoT-VDJ) for HL samples with sufficient number of HRS cells. B-cell receptor (BCR) analytical pipeline consists of five main steps: generating the BCR repertoire, removing doublets, detecting the expanded clone, refining the V(D)J assignments in HRS cells, and building the phylogenetic tree. The analytical pipeline we developed is available at https://github.com/AnnaNamLab/VDJ-Seq-Processing. All analyses were run on a high-performance computing (HPC) cluster located within the Scientific Computing Unit at Weill Cornell Medicine to provide adequate computational resources.

TRUST4^44^ (v1.0.12-r465) was first applied on BCR sequencing reads from each HL sample to reconstruct the BCR repertoire. TRUST4 is an open-source algorithm for reconstruction of immune receptor repertoire in αβ/γδ B-cells and T-cells from bulk and scRNA-seq data^44^ for assembling full-length sequences based on V(D)J assignments. This algorithm rapidly extracts high-quality TCR/BCR candidate reads from BAM or FASTQ files and employs a de novo approach for assembling these reads. It implements a greedy strategy by aligning candidate reads to existing contigs. For contig annotations, TRUST4 utilizes the ImmunoGeneTics (IMGT) database^226^. Contigs with partial or incomplete CDR3 sequences are removed within TRUST4. The resulting clustering file was used for downstream analysis.

Next, doublets were identified based on the principle of allelic exclusion. The analysis was performed separately for each chain, once for the light chains and once for the heavy chain (IGH), using the output file from TRUST4 containing all contigs and the number of supporting reads (CDR3 raw file). For each cell, BCR contigs with complete V, D, or J gene segments and their corresponding supporting reads were extracted. To assign preliminary doublet/singlet cell status, we applied excess kurtosis, a statistical measure reflecting the ‘tailedness’ of the per-cell contigs distribution compared to a normal distribution^227^. Also, we used an additional measure called Normalized Shannon Entropy (NSE), which indicates how evenly reads are distributed among multiple contigs for each cell^228^. The doublet/singlet labels were defined based on a combination of factors, including the number of contigs per cell, excess kurtosis, NSE, and the confidence level of V(D)J assignments: (1) Any B-cell or HRS cell with a single contig is considered a singlet; (2) B-cells or HRS cells with multiple contigs supported by more than 7 reads, were classified as singlet or doublet according to excess kurtosis and NSE: a cell with excess kurtosis greater than zero (but not +Inf) is labelled as a singlet whereas a cell with excess kurtosis less than or equal to zero (but not –Inf) is classified as a doublet. In cases of +Inf, –Inf or NaN, excess kurtosis is not reliable for interpretation and NSE is used as an extra measure to identify the cell status. Cells with a low NSE value (i.e. less than 0.8) were labelled as singlets and those with higher NSE values were labelled as potential doublets or cells with insufficient data (“Unassigned”); (3) Cells with multiple contigs supported by 7 or fewer reads were considered singlets if either NSE is low (less than 0.8), or the CDR3 Levenshtein distance between contigs is less than 0.2; otherwise, they were labeled “Unassigned”; (4) For cells labeled as doublets, V(D)J assignment confidence was evaluated based on the completeness of CDR1 and CDR2 regions: contigs with complete CDR1 and CDR2 were labeled “high confidence,” and those with incomplete or missing CDR1/CDR2 “low confidence.” For each doublet, the two contigs with the highest read counts were examined: if both were assigned as high confidence, the cell remained a doublet; if at least one contig was labeled low confidence, the CDR3 Levenshtein distance was evaluated, and cells with CDR3 sequences with distance ≤ 0.2 were reclassified as singlets. (5) Any non-B-cell or HRS cell (e.g. T-cell, macrophages, dendritic cells) with at least four reads supporting a BCR contig were considered as doublets. To validate the BCR-based doublets, expression of lineage-specific markers was evaluated in the doublet population compared to the singlets. They displayed aberrant expression of cell type lineage markers, confirming their doublet status. Only B-cell and HRS cell singlets were retained in downstream analyses.

Next, the expanded clone for each chain was identified, and the dominant V(D)J recorded for downstream analysis. The expanded clone was defined as any group of at least 10 HRS cells with the same CDR3 sequence. This analysis revealed that some HRS cells were assigned a different V(D)J repertoire compared to that of the expanded clone, due to high rates of somatic hypermutation in their immunoglobulin genes, a well-established phenomenon^42,229,230^. To refine the V(D)J assignments, the V(D)J genes of contigs from HRS cells were re-assigned using the full-length BCR sequence for each contig and IgBlast. The top three V(D)J gene matches were extracted from IgBlast. For each HRS cell, if any of the top three V(D)J genes obtained from IgBlast matched the dominant V(D)J, the original assignment was changed to the dominant V(D)J. Another resource for refining V(D)J assignments is the FASTA file generated by TRUST4, which contains all identified V(D)J sequences for each contig. We examined the top three V(D)J genes from IgBlast corresponding to the dominant V(D)J of each contig. If any of these V(D)Js were present in the TRUST4 FASTA file, regardless of whether they were initially reported by TRUST4, we updated the assignment accordingly.

To reconstruct the evolutionary history of HRS cells, we leveraged the somatic hypermutations in BCR sequences, specifically within the variable CDR3 sequences, and generated a phylogenetic tree using the IgPhyML^45^ algorithm (v2.1.0 031225) with the GY94 codon substitution model^231^. IgPhyML is specifically designed for modeling the molecular evolution of BCR sequences and incorporates features of B-cell receptor evolution, such as the ability to account for selection at the codon level and lineage-specific substitution patterns^45^. The GY94 codon substitution model was chosen because the model treats all codons uniformly^232^. Thus, the model does not pre-assign different mutation probabilities to any position in the CDR3 sequence. In addition, the phylogenetic trees were inferred without specifying a root node, allowing the topology to represent relative relationships among sequences without assuming an ancestral sequence. Since IgPhyML uses a codon-based model for phylogenetic tree reconstruction, each CDR3 sequence was preprocessed as follows to ensure correct codon structure before building the phylogenetic tree : (1) unique CDR3 sequences were collected; (2) sequence length was verified to ensure it corresponds to a multiple of three nucleotides; (3) the sequence had to begin with the expected cysteine codon (encoded by “TGT” or “TGC”) and end with either tryptophan (“TGG”) or phenylalanine (“TTT” or “TTC”), as expected^233^; (4) any stop codon (“TAA,” “TAG,” or “TGA”) detected within the CDR3 sequence was replaced with “NNN” to preserve the reading-frame consistency for codon-based modeling, as required by IgPhyML. Once the sequences were preprocessed, alignment of the validated CDR3 sequences was performed with the Multiple Alignment using Fast Fourier Transform (MAFFT) alignment algorithm^234^ (v7.526 (2024/Apr/26)), widely used for multiple sequence alignment of DNA, RNA, or protein sequences due to its speed and accuracy. Finally, IgPhyML was applied on the aligned sequences with its default settings, which included estimation of codon equilibrium frequencies from the data, optimization of the transition/transversion rate ratio (κ), and estimation of the nonsynonymous/synonymous substitution rate ratio (ω).

Gaps in the sequence alignment were treated as missing data, and all model parameters - including branch lengths, κ, ω, and codon frequencies - were estimated automatically using standard maximum-likelihood procedures of IgPhyML. Cellular features (e.g. cell state) were mapped onto each node (i.e. each cell) of the resulting tree to explore their relationship with the evolutionary trajectories. The trees were then visualized using ggtree^235^ and phytools^236^ R package (v3.14.0 and v2.5.2, respectively). Also, heatmaps of pairwise distances between CDR3 sequences were computed using functions from the phangorn^237^ (v2.12.1) and DECIPHER^238^ (v3.2.0) R packages. These packages handle DNA sequence alignment, conversion to phylogenetic data formats, and calculation of nucleotide substitution-based distances for downstream clustering and visualization.

### Cell state timing analysis

The branch length in the BCR-based phylogenetic tree at each node was used as an estimate for timing (ape^239^ R package, v5.8-1). Longer branch lengths indicate later timing, and shorter branches earlier timing. We fitted two linear mixed models (LMM) to assess the impact of cell state on timing, accounting for variation across samples (random effects variable). The null model included only a random intercept for samples, while the full model added cell state as a fixed effect. P-values were obtained by likelihood ratio tests of the full model with the effect in question against the model without the effect in question. For this analysis, the timing of each cell state was compared against each of the cell states using LMM.

### CDR3 divergence analysis

To calculate the CDR3 sequence divergence score of the BCR sequences, we aligned all sequences and computed the Levenshtein distance (Biostrings^240^ R package, v2.78.0) between each cell and all other cells. The divergence score for a given cell was defined as the average of these distances. We performed linear mixed model to evaluate the relationship between cell state and CDR3 diversity. The null model included only a random intercept for samples to account for variation across individuals. The full model added cell state as a fixed effect while retaining the sample-level random intercept. P-values were obtained by likelihood ratio tests of the full model with the effect in question against the model without the effect in question.

### T-cell Receptor (TCR) sequence analysis

Sequencing reads from the TCR library from GoT-VDJ were first processed using the TRUST4 algorithm, as described for the BCR library. Doublets were identified for each TCR chain (TRA and TRB), as described above for BCR sequences. Only cells with at least 3 TCR reads were considered in the doublet identification analysis. Given the existence of biological HRS-T cell rosettes in patient tumors, HRS cells were also excluded from this analysis. A T-cell was classified as a singlet if only one dominant V(D)J gene was detected, and a doublet if no dominant V(D)J gene was detected (similar strategy as for defining B-cell and HRS singlets using BCR data). Any B-cell or myeloid cell with at least 3 TCR reads supporting a contig was also considered as a doublet. TCR clones were defined as groups of cells sharing the same V(D)J segments. Clone size was defined as the number of cells with the same V(D)J segments.

### Single-cell long-read sequencing

Single-cell long-read RNA sequencing was performed on a fraction of the cDNA from the GoT-VDJ workflow for 3 patient samples to characterize transcriptome complexity, full-length transcript isoforms, and alternative splicing at single-cell resolution. Sequencing libraries were prepared for Pacific Biosciences (PacBio) sequencing and sequenced on the Revio platform as per manufacturer’s instructions.

To process the PacBio long-read data, we developed a pipeline with six main steps. **Step 1, IsoSeq**. IsoSeq (v4.3.0) is the core computational platform used to clean the sequenced HiFi output for downstream analysis^241^. Processing included primer removal, poly(A) tail trimming, cell barcode and UMI tagging and correction, and PCR deduplication by cell barcode- and UMI-based read clustering. The resulting BAM files were aligned to the human genome (GRCh38) using pbmm2, a minimap2 wrapper designed for PacBio data. **Step 2, IsoQuant**. IsoQuant (v3.4.1) quantifies and reconstructs transcript isoforms from long-read RNA-seq data^99^. Using default settings, IsoQuant removes alignments that are inconsistent with the annotation and have a mapping quality below 5, corrects minor splice-junction shifts, assigns each read to a transcript model based on its exon–intron structure, and reports novel transcripts only when they have sufficient read support. The output is a GTF file containing all detected canonical and non-canonical isoforms. IsoQuant was first run on each sample separately; the distribution of UMI counts per isoform is shown in **Extended Data Fig. 13E**, and the structural categories of the isoforms in each sample, assigned with SQANTI3^242^ (v6.0.2), are shown in **Extended Data Fig. 13F**. The three samples were then processed together by running IsoQuant on a BAM file merged from the IsoSeq output of each sample. **Step 3, quality control**. In addition to IsoQuant’s built-in filters, we applied a UMI-based filter to its output. A transcript was removed if it was supported by fewer than two UMIs, or if any of its UMIs lacked at least one full-length read. After filtering, the merged dataset contained 88,744 isoforms (**Extended Data Fig. 13G**), and only these transcripts were used in the following steps. **Step 4, structural classification**. Each isoform was assigned a category by comparing its exon structure with that of its closest matching reference transcript. Canonical isoforms comprised two subcategories. An isoform was called a full-splice match if all its exons exactly matched the complete reference exon set. It was called a possible canonical fragment if it contained fewer exons than the reference. **Step 5, SQANTI3 refinement**. Some reference transcripts used by IsoQuant do not correspond to the most up-to-date genome annotation. We therefore re-classified the isoforms with SQANTI3 against the updated reference, which reassigned a subset of isoforms initially labelled non-canonical to the canonical-fragment category. **Step 6, predicted protein sequence**. For each non-canonical isoform, we reconstructed a predicted coding sequence and compared it with the canonical protein. Exon-level differences were identified by aligning the isoform’s exon structure with its closest reference transcript and classifying exons as novel (present only in the isoform) or skipped (present only in the reference). This comparison also accounted for exons upstream of the canonical start codon and for partial 5′ UTR sequence within the start-codon exon. The isoform’s coding sequence was then reconstructed by removing skipped regions from the canonical CDS and inserting novel regions taken from the reference genome. Because the true start site of a novel, unvalidated isoform cannot be assumed, we used a longest open reading frame (ORF) approach^243^: every ATG codon was evaluated as a candidate start, and the frame giving the longest sequence before an in-frame stop codon was kept as the predicted ORF, since long ORFs are much less likely to arise by chance. The predicted protein was compared with the canonical protein using an exact-match sliding-window alignment (minimum 6 amino acids), merging colinear matching blocks along a shared diagonal to avoid false merges from short repeated motifs. Matched blocks shorter than 20 amino acids were discarded as noise, as were blocks contained within a larger block. For each isoform, we recorded the start and end positions of matched regions in both proteins and the canonical protein length, to determine whether the predicted protein preserves, truncates or otherwise changes the canonical reading frame.

### Differential isoform expression analysis

To count each isoform only from reads that distinguish it from the other isoforms of its gene, we used the aligned, UMI-deduplicated long reads and the isoforms of annotated genes in the IsoQuant isoform count data. The defining splice junctions of an isoform were those absent from all other isoforms of its gene, from its closest reference transcript and from the canonical transcript of the gene (MANE Select^244^, or Ensembl canonical; GENCODE v39^245^), with junction positions matched within 6 bp. If no single junction was unique, pairs of junctions not found together in any other transcript were used. A read was counted for an isoform when it contained a defining junction (or both junctions of a pair) and was compatible with the isoform’s intron chain: every splice junction of the read was an intron of the isoform, and every intron of the isoform within the read was spliced. The resulting matrix had 32,155 rows and 16,010 cells annotated as in the GoT-VDJ scRNA-seq data (including 6,674 HRS cells and 2,649 B-cells). UMI counts were log-normalized as ln(1 + 10^4^ × UMI count / library size), with library size being the total UMI count of the cell in the matrix (as in Seurat LogNormalize^21^). Novel isoforms detected (at least one UMI) in at least 5 HRS cells or 5 B-cells were tested for differential expression between HRS cells and B-cells (n = 7,984 isoforms). As for the scRNA-seq data (see **Differential expression and gene set enrichment analysis**), the normalized expression of each isoform was modeled by LMM with patient sample as a random intercept. Isoforms with BH-adjusted P-value < 0.05 and higher mean normalized expression in HRS cells than in B-cells, in each patient sample, were considered upregulated in HRS cells (n = 1,939 isoforms from 1,562 genes). Over-representation of MSigDB Hallmark pathways among their genes was tested by hypergeometric test (GSEApy^246^, v1.1.9), with the genes having any isoform detected in at least 5 HRS cells or 5 B-cells as background (n = 10,372 genes). Genes frequently mutated in lymphoma (**Fig. 5B**) were obtained from Chapuy et al.^9^ and Schmitz et al.^100^ (158 genes in total). Isoforms labeled as protein lost (**Fig. 5B**) lacked part or all of the closest reference protein.

### GoST experimental workflow

We developed Genotyping of Spatial Transcriptomes (GoST), a platform that detects somatic mutation status in spatial transcriptomics. We adapted the 10x Visium High Definition (Visium-HD) platform^135^, a probe-based spatial transcriptomics platform, by integrating custom genotyping probes. The Visium-HD platform allows capture of thousands of gene-specific probes complementary to targeted gene sequences through barcoded spots with a diameter of 2 µm each, a resolution ideal for single-cell analyses as well as cell-cell interaction analyses^135^. For each gene, a 25 bp left-hand side (LHS) probe and the adjacent 25 bp right-hand side (RHS) probe hybridize to the complementary sequence of mRNA and ligate. The ligated probes are subsequently barcoded and become the substrate for library construction. We designed and incorporated genotyping probes that ligate at specific mutation loci, as we recently described for co-profiling whole transcriptomes and somatic mutations in single cells using GoT-Multi^247^. To allow for specific amplification of the genotyping probes, they were designed with a different PCR handle (Read 2T: 5’-GTGACTGGAGTTCAGACGTGTGCTCTTCCGATCT) than the gene expression probes (Read 2S). 5 µm sections from FFPE tissues were obtained for four HL biopsy samples (**Supplementary Table 1**). RNA was extracted using the RNeasy FFPE kit (Qiagen, #73504) and quality assessed using the RNA 6000 Nano Kit (Agilent, #5067-1511). DV200 values were at least 50% from each sample. The standard Visium-HD Spatial Gene Expression was implemented, according to the manufacturer’s recommendations with the following modifications. At the probe hybridization step, custom probes targeting specific mutation loci (i.e. genotyping probes) were included in addition to the human whole transcriptome probes (see **Supplementary Table 10** for genotyping probe sequences). The genotyping probes were designed to have a PCR handle distinct from that of the gene expression probes. To enrich for the genotyping probes, an additive primer was spiked in during the pre-amplification step (**Supplementary Table 10**). Gene expression libraries were prepared according to the manufacturer’s recommendations. Genotyping libraries were generated in parallel in a similar manner with the following differences: Dual Index Plate TT Set A plate (PN-1000215, 10x Genomics) and 19-22 cycles were used at the Sample Index PCR step. The targeted genotyping libraries were spiked into the remainder of the gene expression libraries to be sequenced together on a NovaSeq 6000 (Illumina, San Diego, CA). The cycle settings were as follows: 150 cycles for Read 1, 150 cycles for Read 2, 10 cycles for i7 sample index and 10 cycles for i5 sample index.

### GoST gene expression data preprocessing, alignment and cell type identification

Loupe Browser (v8.0.0) was first used to manually identify bins containing tissue sections (excluding empty ones) and align the CytAssist and microscope images (**Extended Data Fig. 15A-B**). The output JSON file was then passed into the loupe-alignment parameter of the spaceranger-count pipeline from Space Ranger (v3.0.0) using default parameters.

The Seurat^248^ (v5.2.1) package was next used for downstream analyses using default parameters unless specified. In brief, for individual samples, spots with more than 10% mitochondrial gene percentage, less than 25 genes, or less than 25 UMIs were filtered out as being poor-quality spots (**Extended Data Fig. 15C**). Genes were filtered to keep only those expressed in more than 15 spots for all samples, except for HL06R. For that sample, the threshold was set to 10 spots. Gene expression matrices for individual samples were normalized, and top 2000 variable genes selected. To annotate the spots, a probabilistic model-based deconvolution method, Stereoscope^136^ (scvi-tools v1.3.1), was applied. Stereoscope uses a generative negative binomial model to link single-cell expression profiles to spatial spot counts and estimates cell type proportions per spot by optimizing the likelihood of the observed data. This tool requires transcriptomic profiles of reference cells for deconvoluting the spots and annotating them. We therefore used the GoT-VDJ data as reference for the expected transcriptomic profiles of HRS cells and immune cells. For other cell types from the HL micro-environment (e.g. fibroblasts, neutrophils) that were not FACS-sorted and profiled using GoT-VDJ, we used publicly-available^24,137-141^ for spot deconvolution and assignment.

To orthogonal validate the cell type predictions from Stereoscope, RCTD^142^ – another probabilistic model-based spot deconvolution method – was used. The RCTD method (v2.2.1) was implemented from Seurat R package. A subset of 50,000 spots was first used to create a new ‘sketch’ assay. Sketch-based clustering workflow is recommended to deal with large datasets by subsetting to a smaller number of spots while preserving the presence of both abundant and rare spots. This is accomplished by determining each spot’s contribution to the gene-covariance matrix, and its importance to the overall dataset. Expression data was then scaled and the dimensional reductions (PCA and UMAP) were performed within the sketch assay, which was then projected to the entire dataset. Cell types were assigned to spots within the sketch assay based on similarity to transcriptomic profiles of reference cells (same as for Stereoscope), and then projected to the full dataset.

### GoST genotyping processing for mutation calling

As for GoST gene expression data analysis, Loupe Browser (v8.0.0) was first used to manually identify bins containing tissue sections and align the CytoAssist and microscope images. The resulting JSON file was then passed into the loupe-alignment parameter of the spaceranger-count pipeline from Space Ranger (v3.0.0). To capture the genotypes, the expected probe set file from 10x Genomics was modified so as to include the probe sequences for all genotyping targets, and passed into the probe-set parameter of the spaceranger-count pipeline.

Next, as per standard procedure of Space Ranger, the aligned reads were filtered to keep only one representative high quality read per UMI (labeled with “xf:i:25” tag in Space Ranger BAM files). The Read 2 sequences were then extracted and checked to determine if the forward or reverse complement probe sequence was captured, as position and allele were verified, the reads were validated to ensure that they contained the correct allele at the mutation position given their assigned probe label of wild-type (WT) or mutant (MUT). Reads that harbored a discrepancy between their probe label and expected allele sequence were filtered out, except for those with cross-matched assignments (WT-probe label with MUT allele, or vice versa). These cross-matched reads are reassigned to the correct probe label. The analytical pipeline we developed is available at https://github.com/AnnaNamLab/HL_SpaceRanger_Genotyping.

### H&E-based validation of GoST labels

HRS cell labels obtained following spot deconvolution using Stereoscope (‘GoST-based HRS cells’) were validated using the high resolution H&E images. For each sample, the H&E image was overlaid onto the CytoAssist image containing the squared region profiled using GoST to select a region of interest (ROI) containing clearly visible HRS cells. Using Fiji (v2.3.0), the H&E image was then split into three channels: red, blue and green. The green channel was used to segment the cytoplasm of HRS cells. After adjusting the contrast and brightness, a gamma noise removal filter was applied to the green-channel image. The processed image was then analyzed using the Big-FISH package^249^ to identify HRS cells. We leveraged cytoplasmic H&E stain intensity to define HRS cells, which correspond to cells with high intensity (‘H&E-based HRS’). Briefly, Big-FISH detects spots by performing three main steps: (1) image cleaning to reduce noise and make spots clearer using a Laplacian of Gaussian (LoG) filter, (2) identification of peaks in the filtered image using a local maximum detection method, and (3) separation of real spots from background noise by applying an intensity cutoff.

To assess the overlap between coordinates of the GoST-based HRS spots and the H&E-based HRS spots, Euclidean distance was calculated between each pair of coordinates. Given the presence of dendritic projections and large size of HRS cells (up to 100 μm in diameter), we allowed a distance of up to 20 μm between the coordinates to determine the overlap between GoST-based and H&E-based HRS cell assignments.

### Region cell composition analysis

Upon visual examination, we identified that DCs were enriched outside the nodular foci of HRS cells (**Fig. 7E, Extended Data Fig. 16E**). Using Napari-SpatialData^250^ Python package (v0.5.7), we outlined along the DC-enriched regions to delineate the boundary between inner and outer regions. After extracting and annotating the spots by region, we analyzed the cell type and cell state compositions between the inner and outer regions by calculating their respective proportions.

### Cell type/state proximity analysis

To investigate the spatial relationships between HRS cell states and immune cell populations, we performed co-occurrence analysis using Squidpy^251^ (v1.6.5). The co-occurrence score quantifies whether a given cell type is found more or less frequently than expected by chance in the neighborhood of another cell type, and is defined as the ratio of conditional probability to marginal probability *p*(*exp*|*cond*)/*p*(*exp*), where *p*(*exp*|*cond*) is the conditional probability of observing cell type “exp” given the presence of cell type “cond”, and *p*(*exp*) is the overall probability of observing cell type “exp” in the radius of interest. A co-occurrence score greater than 1 indicates positive spatial association (cell types tend to localize together), while a score less than 1 indicates spatially distant relationship. The co-occurrence score was computed across increasing radial distances to capture how spatial relationships vary at different length scales within the tissue. We performed all-pairwise co-occurrence analysis computing co-occurrence between HRS cell states and immune cell types as well as among HRS cell states. For each source cell type (e.g. HRS cell state), co-occurrence scores were calculated for all other cell types or states across multiple distance thresholds of 0 to 50 µm divided into 10 intervals. To summarize spatial relationships, we computed the mean co-occurrence score across all distance intervals for each cell type or state pair.

### iDISCO 3D imaging of HL tissues

To visualize HRS-cell structures within HL tissues in three dimensions, we performed a whole-mount immunolabelling of CD30 protein using the iDISCO method^47^. Briefly, HL tissue fragments were fixed in PBS/1%PFA/10%sucrose at room temperature for 4 hours, washed with PBS at room temperature for 10 min three times, and dehydrated with sequential washes of 20%, 40%, 60%, 80% and 100% methanol. They were then bleached with 5% H_2_O_2_ at 4°C overnight, and rehydrated through sequential washes of 80%, 60%, 40%, 20% methanol. Next, the tissues were washed three times, blocked at room temperature overnight and then immunolabeled at room temperature for 4-5 days with anti-CD30 antibody (1:1000, Cell Signaling Technology #54535). After three washes, the tissues were immunolabeled with donkey anti-rabbit IgG Alexa Fluor™ 647 secondary antibody (1:1000; ThermoFisher Scientific #A-31573) at room temperature for 4-5 days. After three washes, the immunolabeled tissues were embedded in PBS/1% agarose. To achieve optical clearing, a sequential methanol incubation at room temperature was first performed with 20% (1 hour three times), 40% (1 hour), 60% (1 hour), 80% (1 hour), and 100% (1 hour, then overnight) methanol. Next, the tissues were incubated at room temperature with a mixture of dichloromethane and methanol (2:1) for 3 hours, followed by 100% dichloromethane for 30 min three times, and finally with 100% dibenzyl ether for 12 hours twice. Whole mount tumor immunolabeling was imaged on a Miltenyi UltraMicroscope II light sheet microscope. The tissue was immersed in an imaging chamber filled with 100% dibenzyl ether, and then scanned by three combined lightsheets from both left and right side with a step size of 2 mm. 3D projection was performed using the Imaris software (v10.1).

### Lentivirus Production

Lentiviruses were generated from plasmids encoding short hairpins (shCTL, sh*SOX5*), overexpression vectors (CTL, oe*SOX5*) and single guide RNA (sgNT, sgRE) as follows. HEK-293T cells were seeded at a density of 2×10^6^ cells in DMEM, 10% FBS and 1% Pen/Strep in a 10cm plate. After 24 hours culture, media was changed to DMEM and 10% FBS (no Pen/Strep). 9 μg plasmid of interest was added to 1mL Opti-MEM (ThermoFisher Scientific, #31985062) containing 3 μg pMD2.G plasmid (gift from Dr N. Brady) and 8 μg psPAX2 plasmid (gift from Dr N. Brady) and incubated with Lipofectamine 2000 (Invitrogen, #11668019) in 1 mL of Opti-MEM for 15 min at room temperature. Mixture was then added dropwise to the cells and incubated at 37°C for 24 hours. Media containing virus was collected over the next 48 hours. Lentivirus was then concentrated using Lenti-X Concentrator (Clontech, #631231) according to manufacturer’s protocol. Viral titer was determined using the qPCR Lentivirus Titer Kit (Applied Biological Materials, #LV900).

### sgRNA design and vector cloning

Three sgRNA targeting different regions of each selected retroelement (sgRE) were designed using the custom gRNA design tool from Integrated DNA Technologies (IDT). sgRNA with low off-target and high on-target scores were selected to favor CRISPR editing specificity. Two non-targeting sgRNA (sgNT), designed by VectorBuilder, were used as controls. The lentiCRISPRv2-puro cloning vector consists of two expression cassettes, hSpCas9 and the chimeric guide RNA, as well as a puromycin-resistance insert (gift from Dr N. Brady). sgRNA vector cloning was done following the protocol from Feng Zheng’s group^252^. Briefly, sgRNA oligonucleotides were ordered from IDT. Oligonucleotides were phosphorylated and annealed with the following reaction: 10 μM sgRNA forward oligo, 10 μM sgRNA reverse oligo, 10 U T4 polynucleotide kinase (NEB, #M0201S), and 1x T4 ligation buffer (NEB, #B0202S) under the following conditions: 37°C for 30 min, 95°C for 5 min, then ramp down to 25°C at 5°C/min. The sgRNA cloning vector was digested by incubating 5 µg of vector at 37°C for 30 min with a digestion mix composed of 0.05X FastDigest BsmBI (Esp3I) enzyme (ThermoFisher Scientific, #FD0454), 1X FastDigest Buffer (ThermoFisher Scientific, #FD0454) and 0.05X FastAP enzyme (ThermoFisher Scientific, #EF0654). The digested vector was then gel-purified using the NucleoSpin Gel and PCR Clean-Up Kit (Macherey-Nagel, #740609). Next, annealed sgRNAs (1:200 dilution) was ligated to 50 ng digested lentiCRISPRv2-puro vector in a quick ligation reaction using the Quick Ligation™ Kit (NEB, #M2200S). Finally, the ligation product was transformed into NEB® Stable Competent E. coli (NEB, #C3040H) following the manufacturer’s protocol. Each completed sgRNA vector was verified by whole plasmid sequencing (Plasmidsaurus). Finally, lentiviruses for validated sgRNA vector were produced as described above. sgRNA oligonucleotide sequences can be found in **Supplementary Table 10**.

### SOX5 expression modulation (knockdown and overexpression experiments)

A lentiviral knockdown plasmid vector and its corresponding control vector were designed and obtained from VectorBuilder (see **Supplementary Table 10** for oligonucleotide sequences). The constructs included a lentivirus backbone (pLV) with a neutral insert (shCTL) or a short hairpin insert targeting human *SOX5* transcripts (sh*SOX5*), the EGFP fluorophore and a puromycin-resistance insert for transduced cell selection. Lentiviruses for each vector were produced as described above. L-428 cells were seeded in 6-well plates at 1×10^6^ cells/well and then transduced with either shCTL or sh*SOX5* lentivirus by adding the viruses directly to the cells (at 5 MOI) for 48 hours. Cells were next cultured in fresh media for 3-7 days. Cells were then treated with puromycin (2 µg/mL, Sigma Aldrich #P9620) for 6-7 days to eliminate non-transduced cells. After selection was completed, cells were collected as dry pellets as described above for RNA assays. Experiments were conducted 4 times to ensure reproducibility. The sh*SOX5* lentivirus specifically decreased *SOX5* expression, with no impact on expression levels of the other closely related SoxD family members, *SOX6* and *SOX13* (**Extended Data Fig. 10D**).

Similarly, lentiviruses were produced as described above for a lentiviral overexpression plasmid vector and its corresponding control vector designed and obtained from VectorBuilder (see **Supplementary Table 10** for oligonucleotide sequences). The constructs included a lentivirus backbone (pLV) with an empty ORF stuffer (Control) or a human *SOX5* ORF insert (NM_006940.6, oe*SOX5*), the mCherry fluorophore and a puromycin-resistance insert for transduced cell selection. Hs611.T or OCI-Ly7 cells were transduced with either Control or oeSOX5 lentivirus (5 and 10 MOI, respectively), selected with 0.5 µg/mL puromycin and collected as dry cell pellets as described above. Experiments were conducted 2-3 times to ensure reproducibility.

### CRISPR editing of target regions

L-428 cells were seeded in 6-well plates at 1 ×10^6^ cells/well, transduced with either sgNT or sgRE lentivirus (5 MOI), selected using puromycin (2 µg/mL) and collected as dry pellets as described above. DNA was extracted from the cells using the QuickExtract DNA Extraction solution (BioSearch Technologies, #QE0905T). Each targeted region was amplified with region-specific primers (**Supplementary Table 10**) and amplicons sequenced by Sanger sequencing to check for presence of edits in targeted regions (primers in **Supplementary Table 10**). For conditions with edits, amplicon sequencing was performed to identify the exact edits for each sgRNA. Amplicon sequencing reads were analyzed using amplican^253^ (v1.20.0) R package. Experiments were conducted 3-4 times to ensure reproducibility.

### RT-QPCR

Total RNA was extracted using the RNeasy Plus Micro kit (Qiagen, #74034) according to the manufacturer’s instructions. One-step RT-QPCR assays were then performed using the Power SYBR™ Green RNA-to-CT™ 1-Step Kit (ThermoFisher Scientific, #4389986) according to manufacturer’s instructions, and a QuantStudio™ 3/5 Real-Time PCR System (Applied Biosystems). The thermal cycling conditions comprised a reverse transcription step at 48°C for 30 min, an initial denaturation (enzyme activation) step at 95°C for 10 min and 40-50 cycles at 95°C for 15 sec and 60°C for 1 min. Transcripts of the *TBP* gene encoding the TATA box-binding protein (a component of the DNA-binding protein complex TFIID) were quantified as an endogenous RNA control. Quantitative values were obtained from the cycle number (Ct value), according to the manufacturer’s manuals (Applied Biosystems) and 2^-ΔCT^ values were calculated relative to *TBP*. Each PCR reaction was performed in triplicates, and the data were averaged. Results are shown as the mean ± SD of the biological replicates. Sequences of primers used for QPCR are provided in **Supplementary Table 10**.

### Bulk RNA-sequencing

Total RNA was prepared using the RNeasy Plus Micro kit (Qiagen, #74034) according to the manufacturer’s instructions. Strand-specific sequencing libraries were prepared from total RNA using poly(A) capture of transcripts with the NEBNext® Ultra™ II Directional RNA Library Prep Kit for Illumina (NEB, #E7760). Libraries were sequenced on the Illumina NovaSeq X Plus.

RNA-seq reads in fastq format were first processed using the nf-core pipeline (nextflow^254^ v.22.04.1). Briefly, read quality was assessed using FastQC, and adapters trimmed using the Trim Galore wrapper. After removal of genomic contaminants, the reads were aligned to the human reference genome GRCh38 (hg38) using STAR and quantified using Salmon. Aligned data were quality-controlled using RSeQC. Next, count values were processed using DESEQ2^255^ R package (v.1.38.3). Raw counts matrix was filtered to remove genes not detected in at least 3 samples and then normalized by size factors estimated using the median ratio method. Differential gene expression analysis was carried out on raw count data using Wald test from DESEQ2 R package. Significance level was set at Benjamini-Hochberg (BH) adjusted p-value < 0.05. Gene signature enrichment was performed using the ssGSEA method from the GSVA^256^ (v1.50.5) R package.

### Cytokine level measurement

To assess whether HL cells may adopt the neural state to enhance their secretory profile for improved cell-cell communication, cells were treated with DMSO or 50 μM H-89 (Tocris, # 2910), a PKA inhibitor reducing Synapsin I phosphorylation^48-51^, for 10 min. Cells were then spun down and supernatants and cell pellets collected in separate low-binding tubes. RNA was extracted from the cell pellets and RT-QPCR performed to assess gene expression changes following treatment.

The level of cytokines released by cells into the culture media was measured from the supernatant fraction using the MACSPlex Cytokine 12 kit (Miltenyi Biotec, #130-099-169) as per manufacturer’s instructions. This fluorescent-based assay contains a cocktail of capture beads each coated with a specific antibody that recognizes 12 distinct cytokines (GM-CSF, IFN-α, IFN-γ, IL-2, IL-4, IL-5, IL-6, IL-9, IL-10, IL-12p70, IL-17A and TNF-α). Briefly, culture media collected following H-89 or vehicle treatment are spun at 10000g for 10 min at 4°C to remove cellular debris. They are then incubated with the cocktail of capture beads for 2 hours at room temperature, during which the cytokines will be captured. Next, the beads are washed twice before incubation with MACSPlex Cytokine 12 Detection Reagent for 1 hour at room temperature. The Detection Reagent contains APC-conjugated antibodies that recognize the different cytokines captured. After the incubation, beads are washed once and then analyzed by flow cytometry using the FACSymphony A1 Cell Analyzer (BD Biosciences).

### Immunohistochemical (IHC) staining

5 µm sections from FFPE tissues were mounted on glass slides and baked at 70°C for 1 hour. They were next incubated with hydrogen peroxide to quench endogenous peroxidase activity. Tissue slides underwent heat-induced epitope retrieval at (1) pH 6 for 20 min (CD30, CD20) or 30 min (SYN1), or (2) at pH 9 for 20 min (CD3, CD68, NLGN1, CHIT1, SYP, SOX5) or 30 min (CD123). The slides were incubated with corresponding primary antibody for 60 min (CD30, NLGN1, CHIT1) or 15 min (CD3, CD20, CD68, CD123, SYP, SYN1) at room temperature. Details on antibodies are provided in **Supplementary Table 10**. Next, slides were either incubated with corresponding Rabbit anti mouse IgG reagent for 8 min (CD30, CD3, CD20, CD68, CD123) and revealed using Poly-HRP IgG reagent, or directly revealed using Poly-HRP IgG reagent (NLGN1, SYP, SYN1, CHIT1, SOX5). Leica Bond Refine detection kit DS9800 was used for visualization of the complex via a brown precipitate which uses a DAB (HRP substrate) for 10 min at room temperature. Multiple Bond wash and DI wash steps were performed as per the default protocol. Finally, slides were counterstained with hematoxylin (blue) for 5 min to allow nuclei visualization and mounted with cover slip. Primary antibodies were diluted as follows prior to incubation: undiluted (CD30, CD3, CD20, CD68), and 1:100 (CD123, NLGN1, SYP, SYN1, SOX5, CHIT1). Protocol for each antibody was validated and optimized using Leica Bond Rx immunostainer on tonsil (CD3, CD20, CD68, CD123), spleen (CHIT1), pancreatic islet cells (SYP), HL (CD30), prostate cancer (SOX5) or human cerebral cortex (NLGN1, SYN1).

### MAP2 immunofluoresecnt (IF) staining and analysis

1*10^4^ L-1236 cells were seeded per well into a 24-well plate and treated with 20ng/mL BDNF (ThermoFisher Scientific, #450-02-10UG) or not for 24 hours. Cells were then fixed with 4% paraformaldehyde in PBS for 20 min at room temperature. Cells were then collected in a low-binding tube and washed 2-3 times with PBS. Cells were finally put onto glass SuperFrost microscope slides (VWR, #48311-703) and allowed to dry. Once dried, slides were stored at 4°C in PBS until immunostaining is performed. Prior to immunostaining, cell permeabilization and blocking were performing by incubating cells with 0.1% Triton X-100 and 0.5% FBS in PBS (blocking buffer) for 1 hour at room temperature. Cells were next incubated overnight at 4°C with 2 μg/mL anti-MAP2 antibody (Millipore Sigma, #MAB3418) diluted in blocking buffer. After three washes with PBS, samples were incubated for 1 hour at room temperature with a donkey anti-mouse Alexa Fluor™ Plus 647 secondary antibody (Invitrogen, #A32787) diluted in blocking buffer and protected from light. Samples were then washed three times with PBS. Nuclei were stained with 1 μg/mL DAPI (ThermoFisher Scientific, #62248) for 20 min at room temperature, followed by three final washes with PBS. Slides were mounted with coverslips using an antifade mounting medium. Fluorescence images were acquired using the Pannoramic Confocal Digital Scanner (3DHistech) with a 40x/1.2NA water immersion objective.

Images were processed and analyzed using QuPath. First, each image’s brightness and contrast were adjusted to make cellular structures easier to see. Cells were then detected via the DAPI staining, keeping only nuclei between 10 and 400 µm^2^ in size and expanding a 5 µm boundary around each nucleus to mark out the territory each cell claims as its own. To find cells that weren’t crowded together, we grouped cell centers using 2D Delaunay triangulation, connecting cells within 20 µm of each other - this let us identify and later focus on cells that were spatially isolated, with no close neighbors. Within the area outside the nucleus but belonging to that cell, we looked for positive spots by thresholding pixel intensity in the channel of interest, keeping only spots between 0.2 and 0.5 µm^2^ in size and using an intensity cutoff of 8 to classify a spot as “positive.” Spots located within the nucleus were excluded from these measurements; only spots outside the nucleus but still within the cell boundary were considered. For cells that were spatially isolated (no neighboring cells nearby), we then cleaned up the detected spots and calculated two measurements: how many positive spots were kept per cell, and the buffered union area. To decide which spots to keep, we checked whether each spot had at least one other spot nearby — within 10 pixels (1.625 µm) of it. Spots with no nearby neighbors were dropped, since far isolated spots are more likely to be noise or artifacts rather than real signal, while spots clustered near each other are more likely to represent genuine staining. The buffered union area was calculated by merging the nucleus with all the kept spots into one shape, then expanding that shape outward by 6 pixels (0.975 µm) to close up any small gaps between nearby-but-not-quite-touching pieces, like a spot sitting right next to, but not overlapping, the nucleus. To count dendrites, we looked at the empty spaces between the cell’s extensions. First, we drew the convex hull around the buffered union (the smallest convex shape that contains the nucleus and all kept spots, including the 6 pixel buffer). The hull was then clipped to the cell boundary, so that empty space outside the cell was not counted. We subtracted the buffered union from this clipped hull, which left a set of separate gaps, each sitting between two extensions of the cell. A gap was counted as one dendrite if its area was larger than 50 pixels^2^ (about 1.3 µm^2^) and smaller than 500 pixels^2^ (about 13.2 µm^2^). Smaller gaps were ignored as noise, and larger gaps were ignored because they usually come from the flat side of the cell and not from a space between dendrites. The dendrite count is the number of gaps that passed this filter, and the concavity area is the sum of their areas.

### Transwell cell invasion assay

Cell invasions assays were performed as described by Renault-Mihara *et al*^*257*^. Transwells (Corning, #3464) were coated with Matrigel (1:100, Corning, #356237) for 30-60 min at 37°C. Coated transwells were then transferred to wells containing culture media without serum in the presence or absence of BDNF 20ng/mL (ThermoFisher Scientific, #450-02-10UG) or NGF 25pg/mL (Alomone Labs, #N-245). 1*10^4^ cells were then seeded in culture media without serum into each transwell. After 24 hours at 37°C, cells on the top side of the transwell membrane were removed, and the transwells were fixed with 4% paraformaldehyde (ThermoFisher, #28906) for 20 min at room temperature, followed by three washes with PBS 1x (5 min each, room temperature). Cells that invaded through the matrigel coating stay on the bottom side of the transwell membrane. Cells were then stained with 1 μg/mL DAPI (ThermoFisher Scientific, #62248) to label the nuclei, followed by three washes with PBS 1x (5 min each, room temperature). Transwells were then cut, mounted on SuperFrost microscope slides (VWR, #48311-703) and imaged using the BioTek Lionheart FX Automated Microscope. Finally, nuclei were counted on Fiji v2.14.0. For this assay, L-1236 HL cells was selected, being the cell line expressing high levels of receptors for both BDNF and NGF (*NTRK2* and *NTRK1*, respectively; **Extended Data Fig. 16J**).

To test the effect of a Trk receptor inhibitor, K-252a, on NGF-driven cell motility, L-1236 cells were pre-treated with 100nM K-252a (MedChemExpress, #HY-N6732) or not at 37°C for 1 hour and then seeded into transwells with K-252a still in the media. The cell invasion assay was then performed as described above.

### Public dataset and gene list download

scRNA-seq data from healthy donors and bulk RNA-seq data from B-cell lymphomas were obtained from the Human Protein Atlas (downloaded on 2024/05/06 and 2024/02/03, respectively). Genes involved in Gene Ontology Biological Processes (Hs v2023.2) were obtained from the Gene Ontology database (downloaded on 2024/01/19) while those in HALLMARK pathways (Hs v2023.2) were obtained from the MSigDB collection (2024/01/19). Brain-elevated genes were obtained from the Human Protein Atlas (downloaded on 2024/02/12).

### Quantification and statistical analysis

Statistical details are indicated in the corresponding figure legends. P-values were adjusted with Benjamini-Hochberg (BH) FDR-correction unless specified otherwise. Statistical significance was defined as a BH-adjusted p-value < 0.05 unless otherwise specified in the figure legends or Methods Details section. Linear mixed modeling (LMM) was implemented with/without cell types or cell mutational status, as specified in the figure legends to include random effects that account for biological variation. We included patient sample as random effects in our statistical comparisons. P-values were obtained by likelihood ratio tests of the full model with the effect in question against the model without the effect in question. *In vitro* experiments were performed independently multiple times (2-4 biological replicates) to ensure reproducibility. Results are shown as the mean ± SD. LMM was performed with/without gene knockdown, overexpression or editing to include biological replicates as random effects that account for biological variation.

## RESOURCE AVAILABILITY

### Data Availability

The processed sequencing data for GoT-VDJ, snATAC-seq and GoST are available via Gene Expression Omnibus (GEO) under the accession number GSE312558, GSE312568 and GSE312550, respectively. Raw and processed bulk RNA-seq data is available via GEO under the accession number GSE312589. Data will be released upon publication.

### Code Availability

Custom analysis codes designed can be found at https://github.com/AnnaNamLab/VDJ-Seq-Processing and https://github.com/AnnaNamLab/HL_SpaceRanger_Genotyping.

## Acknowledgements

We acknowledge the WCM flow cytometry core supported by the NIH S10 award 1S10OD032397 and the WCM Genomics Core. We also acknowledge the Weill Cornell Medicine High-Performance Computing Core for providing computational resources and support that contributed to the results reported in this paper (RRID:SCR_028969). In addition, we thank Matthew Greenblatt for his critical review of the manuscript and for his valuable feedback.

## Funding

This work was supported by funding from the Burroughs Wellcome Fund Career Award for Medical Scientists (A.S.N.), the National Institutes of Health Director’s Early Independence Award (DP5 OD029619, A.S.N.), the Starr Cancer Consortium (A.S.N, L.G.R., M.R.), and the Commonwealth Standard Grant Agreement 4-F26M8TZ (L.G.M., K.W.).

## Author Contributions

A.S.N., M.R., L.G.R., E.C. and L.G.M. co-supervised the work and acquired funding. A.S.N. and E.C. conceived the study. A.S.N. and L.G.M. conceived the methods design. M.S.S., X.S., Q.G., K.W., O.S., T.L., S.D.S., M.T., S.G.R., R.K., A.S., M.A.A., K.N. and M.B. performed experimental investigations. M.S.S., S.M., M.P., T.A., T.K., C.L. and N.P. performed analyses. A.S.N., L.G.M., J.M.M., A.C., G.I., J.X., W.T., D.J.S., M.R., E.C., C.F. and L.G.R. contributed resources. A.S.N. and M.S.S. contributed to writing of the original draft of the manuscript. A.S.N., M.S.S., L.G.M. and M.R. contributed to review and editing of the manuscript. All authors reviewed and approved the manuscript.

## Competing Interests Declaration

ASN received research funding from PharmaEssentia, unrelated to current study. MR received professional services from AstraZeneca and Auron Therapeutics and funding for travel from Genentech, all unrelated to the current study. The remaining authors declare that they have no competing interests.

## Additional Information

## SUPPLEMENTARY TABLE LEGENDS

**Supplementary Table 1 (related to Fig. 1 and 7)**. Clinical and mutational information of classic Hodgkin Lymphoma (HL) patient samples profiled.

**Supplementary Table 2 (related to Fig. 1)**. Differential gene expression analysis between HRS cells and B-cells profiled using GoT-VDJ. Deregulated genes and significantly-enriched pathways from over-representation analysis are provided.

**Supplementary Table 3 (related to Fig. 1 and 7)**. Mutations identified in each patient sample using whole exome sequencing (Table A) or targeted DNA sequencing (CAPP-seq, Table B).

**Supplementary Table 4 (related to Fig. 2)**. Differential gene expression analysis between one HRS cell state and all other HRS cells. Deregulated genes and significantly-enriched pathways from over-representation analysis are provided. Significance level set at BH-adjusted P-value < 0.05.

**Supplementary Table 5 (related to Fig. 3)**. Network influence score for all tested genes for each sample.

**Supplementary Table 6 (related to Fig. 3)**. Differential gene expression analysis between L-428 sh*SOX5* and shCTL cells. Deregulated genes and significantly-enriched pathways from over-representation analysis are provided. Significance level set at BH-adjusted P-value < 0.05.

**Supplementary Table 7 (related to Fig. 3)**. Differential gene expression analysis between Hs611.T oe*SOX5* and CTL cells. Deregulated genes are provided.

**Supplementary Table 8 (related to Fig. 3)**. Transcriptional differences between L-428 cells treated with DMSO or T-5224 for 48 hours. Deregulated genes and significantly-enriched pathways from over-representation analysis are provided. Significance level set at BH-adjusted P-value < 0.05.

**Supplementary Table 9 (related to Fig. 5)**. Differential isoform expression analysis between HRS cells and B-cells profiled using long-read sequencing.

**Supplementary Table 10 (related to methods)**. List of oligonucleotides, antibodies, cell lines and other reagents used in this study.

## EXTENDED FIGURE LEGENDS

**Extended Data Fig. 1.**
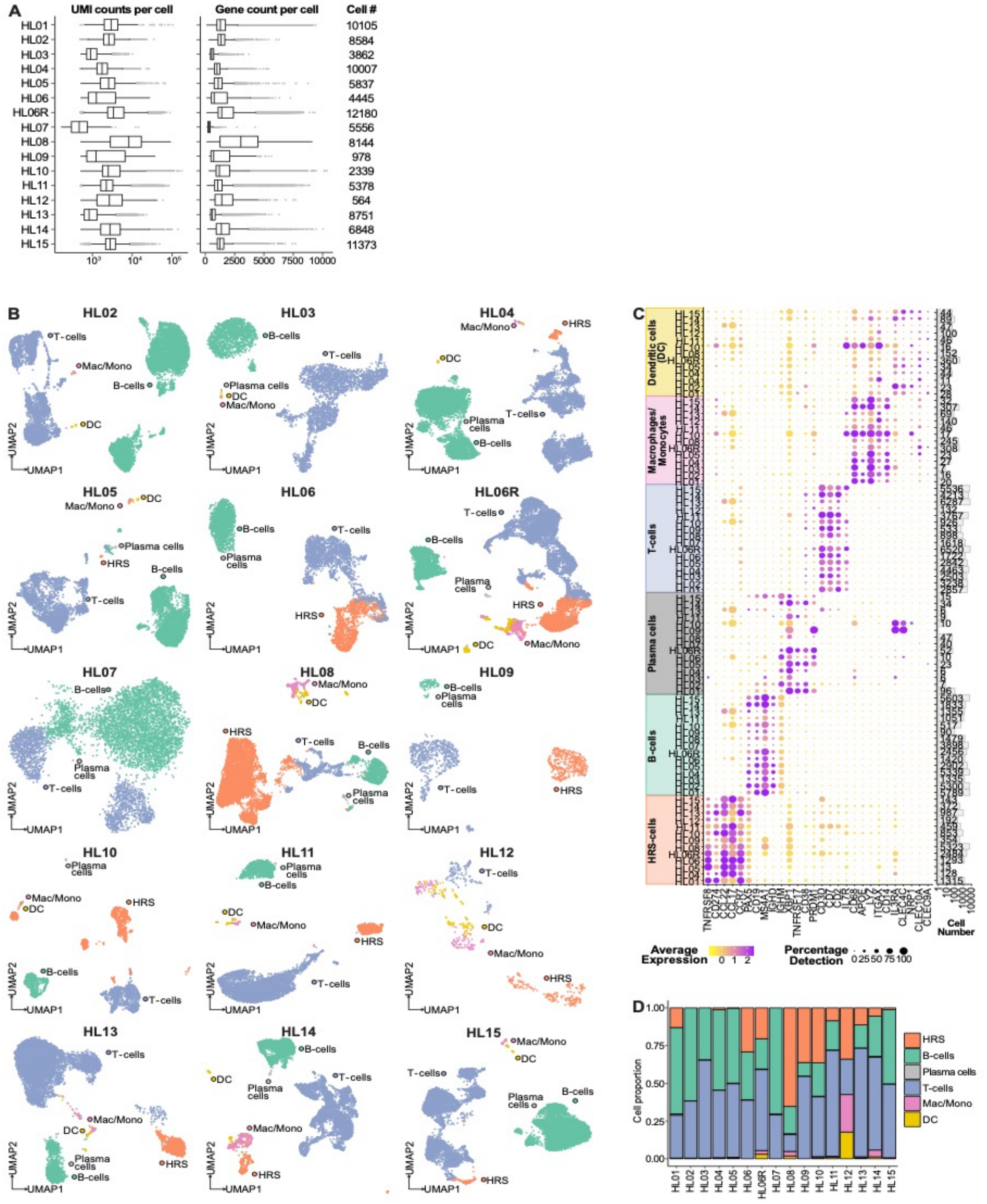
GoT-VDJ analysis of malignant and non-neoplastic cells from HL biopsies. **A**. Box plots showing number of UMIs (left panel), and genes (right panel) detected per cell in HRS-enriched cell populations from each patient sample after filtering based on quality control (QC) metrics (see **methods**). **B**. UMAP of HL cells from each patient sample, overlaid with cell type assignment. Mac, macrophages; Mono, monocytes; DC, dendritic cells. HRS, Hodgkin Reed-Sternberg cells. **C**. Dot plot showing expression levels of lineage-specific gene markers in each cell group in each patient sample (left panel). Bar plot showing number of cells per cell group per sample (right panel). **D**. Bar plot showing proportion of each cell type identified in each patient sample.

**Extended Data Fig. 2.**
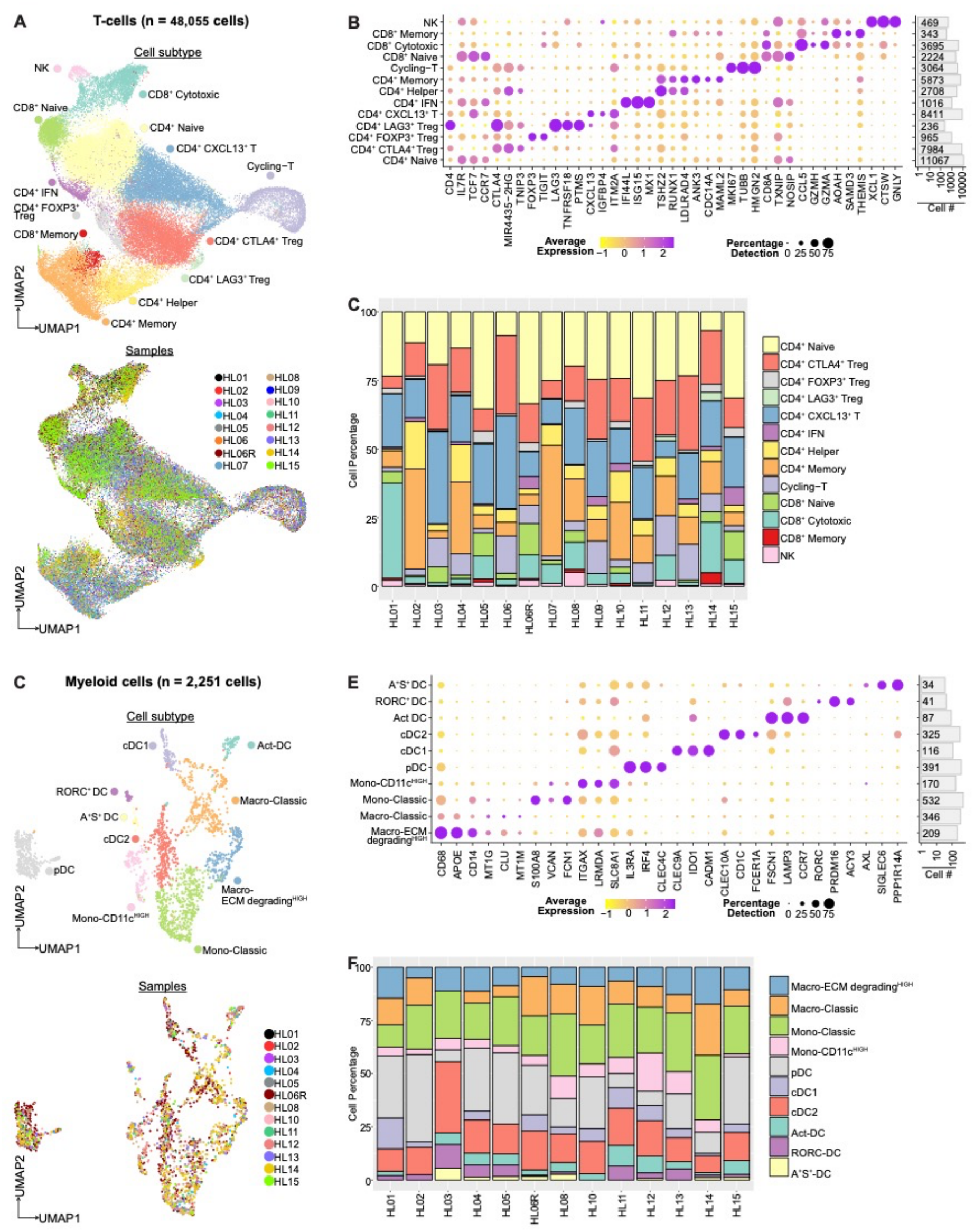
Heterogeneous T-cell and myeloid subtypes identified across HL samples. **A**. UMAP of T-cells (n = 48,055 cells, 16 patient samples), overlaid with subtype assignment (top panel) and sample identity (bottom panel). Treg, regulatory T-cell; NK, Natural Killer cells. **B**. Dot plot showing expression levels of T-cell subtype gene markers in each cell group (left panel). Bar plot showing number of cells per cell group (right panel). **C**. Bar plot showing proportion of each T-cell subtype identified in each patient sample. **D**. UMAP of myeloid cells (n = 2,251 cells, 12 patient samples), overlaid with subtype assignment (top panel) and sample identity (bottom panel). DC: Dendritic Cells; A^+^S^+^ DC: *AXL*^+^ *SIGLEC6*^+^ DC; *RORC*^+^ DC: RORγt^+^ DC; Act DC: Activated DC; cDC: Conventional DC; pDC: Plasmacytoid DC, Mono: monocytes; Macro: macrophages; Macro-ECMdeg: Macrophages expressing high levels of extracellular matrix (ECM)-degrading genes. **E**. Dot plot showing expression levels of myeloid cell subtype gene markers in each cell group (left panel). Bar plot showing number of cells per cell group (right panel). **F**. Bar plot showing proportion of each myeloid cell subtype identified in each patient sample.

**Extended Data Fig. 3.**
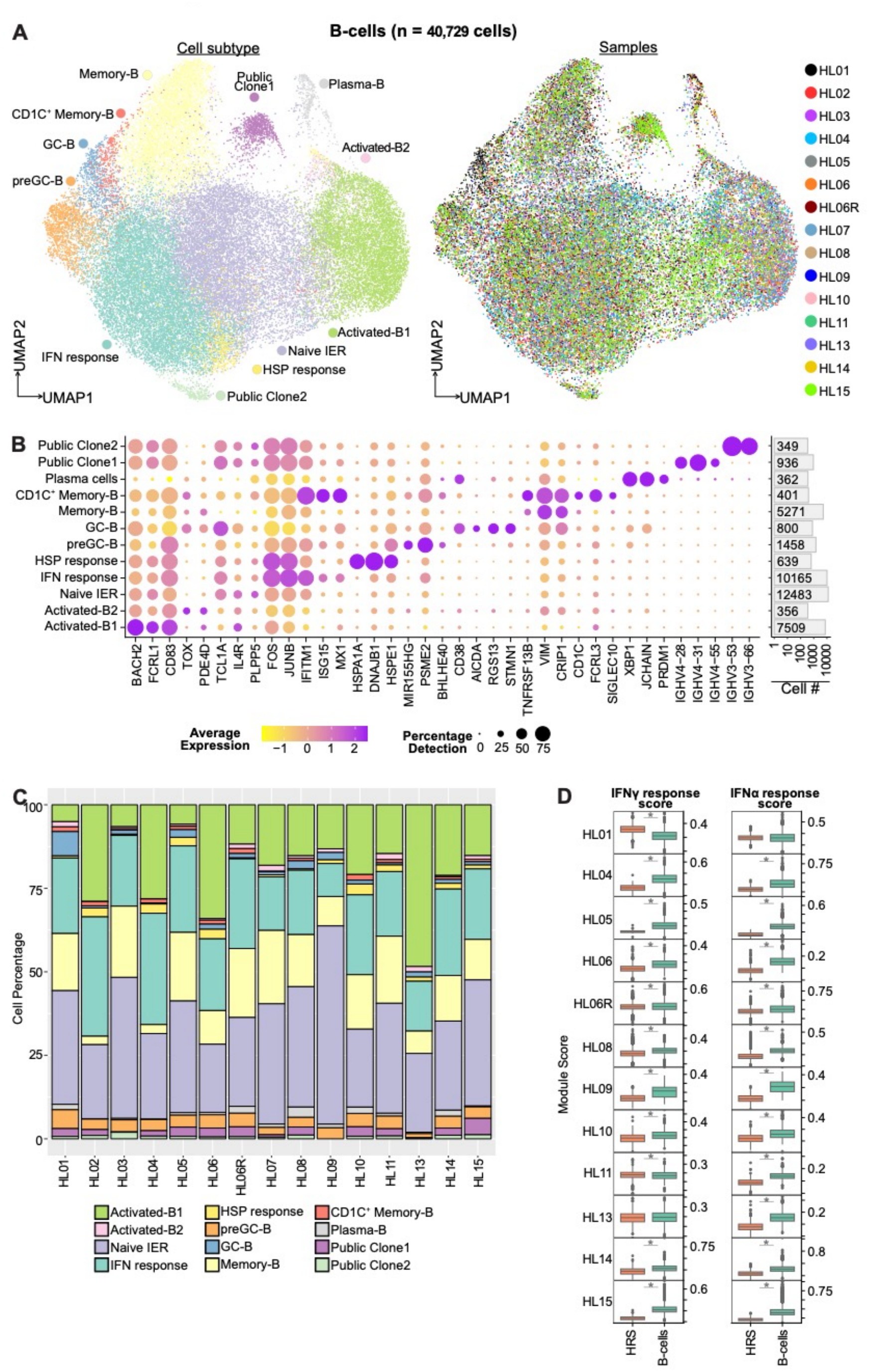
Heterogeneous subtypes and interferon upregulation identified from B-cells across HL samples. **A**. UMAP of B-cells (n = 40,729 cells, 15 patient samples), overlaid with subtype assignment (left panel) and sample identity (right panel). GC-B, Germinal Center B-cells; HSP, heat shock protein; IFN, interferon; IER, immediate-early response. **B**. Dot plot showing expression levels of B-cell subtype gene markers in each cell group (left panel). Bar plot showing number of cells per cell group (right panel). **C**. Bar plot showing proportion of each B-cell subtype identified in each patient sample. **D**. Box plots showing module score of interferon gamma (IFN-γ) and alpha (IFN-α) pathways in HRS cells and B-cells. P-value from Wilcox Rank sum test. *, P-value < 0.05. Pathway genes from MSigDB Hallmark collection.

**Extended Data Fig. 4.**
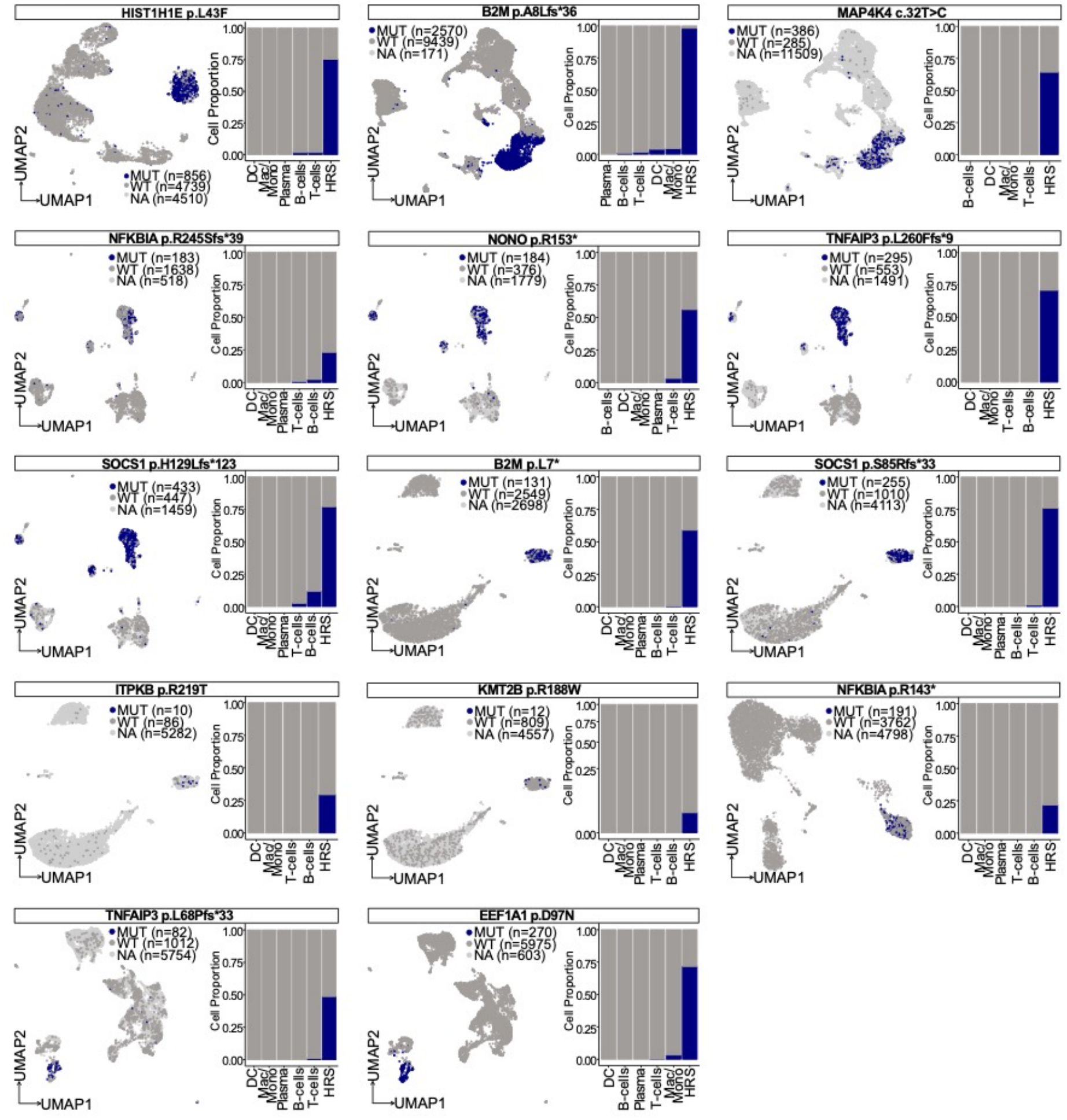
Somatic mutations detected in HRS cells. UMAP of HL cells from each genotyped patient sample, overlaid with mutational status (left panel). Bar plot showing proportion of mutated (MUT) or wildtype (WT) cells in each cell type (right panel). Cell types ranked by proportion of mutated cells on bar plot.

**Extended Data Fig. 5.**
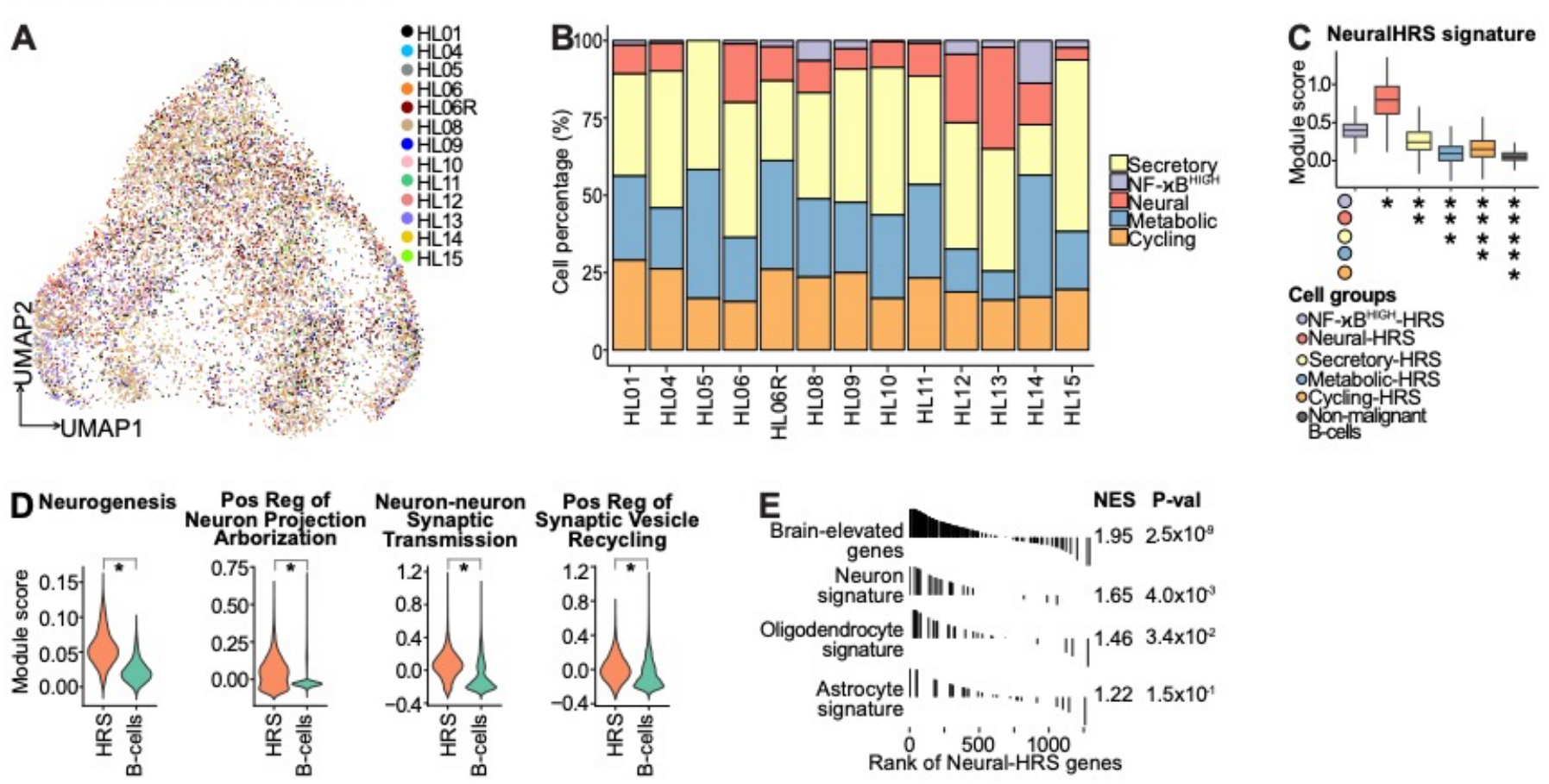
HRS cells adopt heterogeneous cell states, including neural reprogramming. **A**. UMAP of HRS cells from all profiled samples, overlaid with sample identity. **B**. Bar plot showing proportion of each cell state identified in each patient sample. **C**. Box plots showing the module score of neural-HRS signature in each HRS cell state or in B-cells. Neural-HRS signature genes as in **Fig. 2E**. P-values from LMM comparing score in one HRS cell state to that in another HRS cell state across patient samples. *, P-value < 0.01. **D**. Violin plots showing the module scores for neural-related pathways in HRS cells and B-cells across patient samples. P-value from LMM. *, P-value < 0.01. Pathway genes from Biological Processes of the Gene Ontology database. **E**. Plot showing results from the pre-ranked gene set enrichment analysis of neural genes among genes deregulated in neural HRS cell state compared to all other HRS cells across HL patient samples. Gene ranks based on results from LMM. Brain-elevated genes, genes upregulated in brain tissues from the Human Protein Atlas database; Neuron, oligodendrocyte and astrocyte signatures from McKenzie et al 2018^258^.

**Extended Data Fig. 6.**
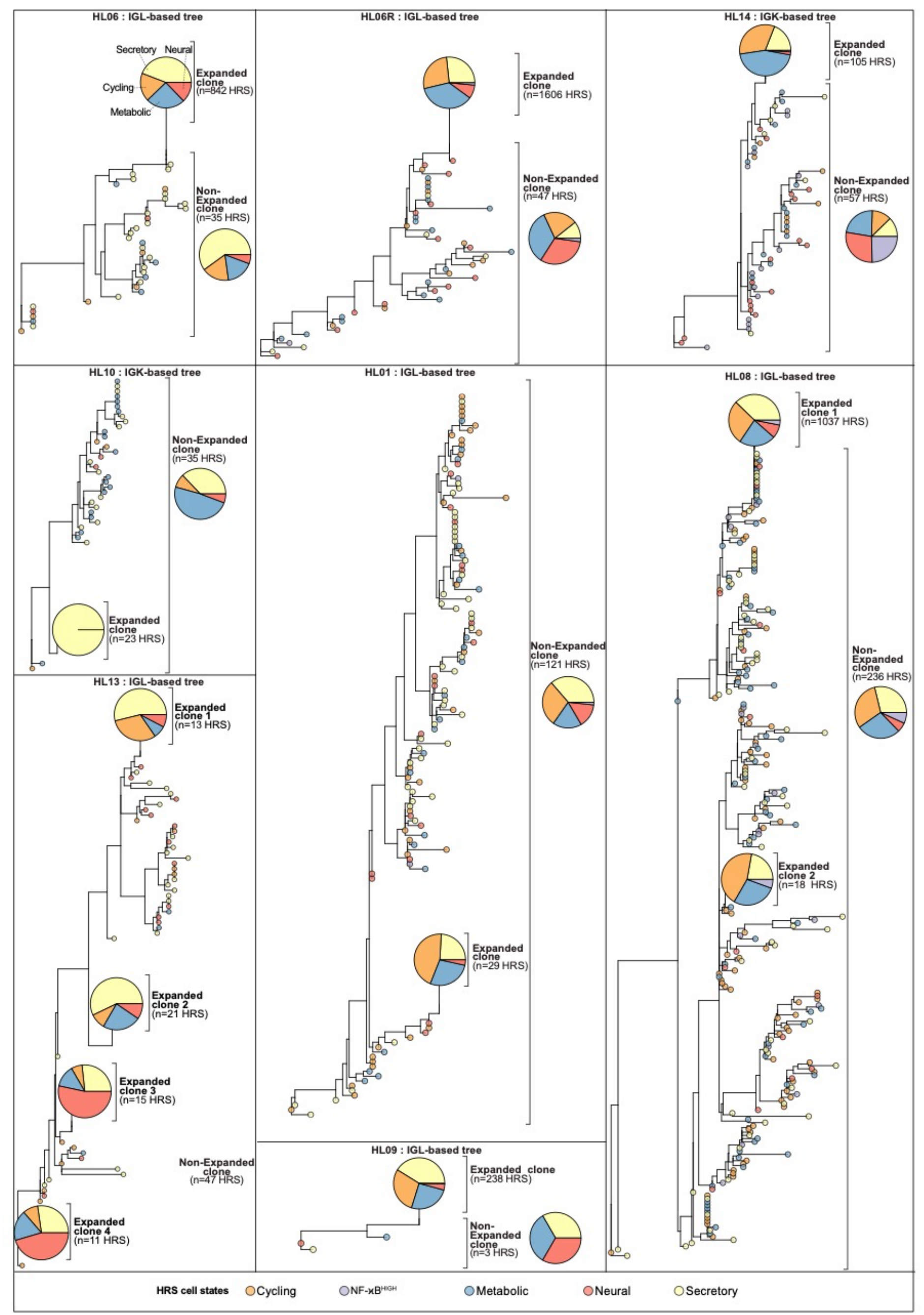
HRS cells exhibit cell state plasticity. CDR3 sequence-based phylogenetic tree overlaid with HRS cell states. Trees were constructed from light-chain (IgK/IgL) CDR3 sequences for each HL sample, with branch relationships reflecting inferred clonal lineages and the accumulation of somatic hypermutations.

**Extended Data Fig. 7.**
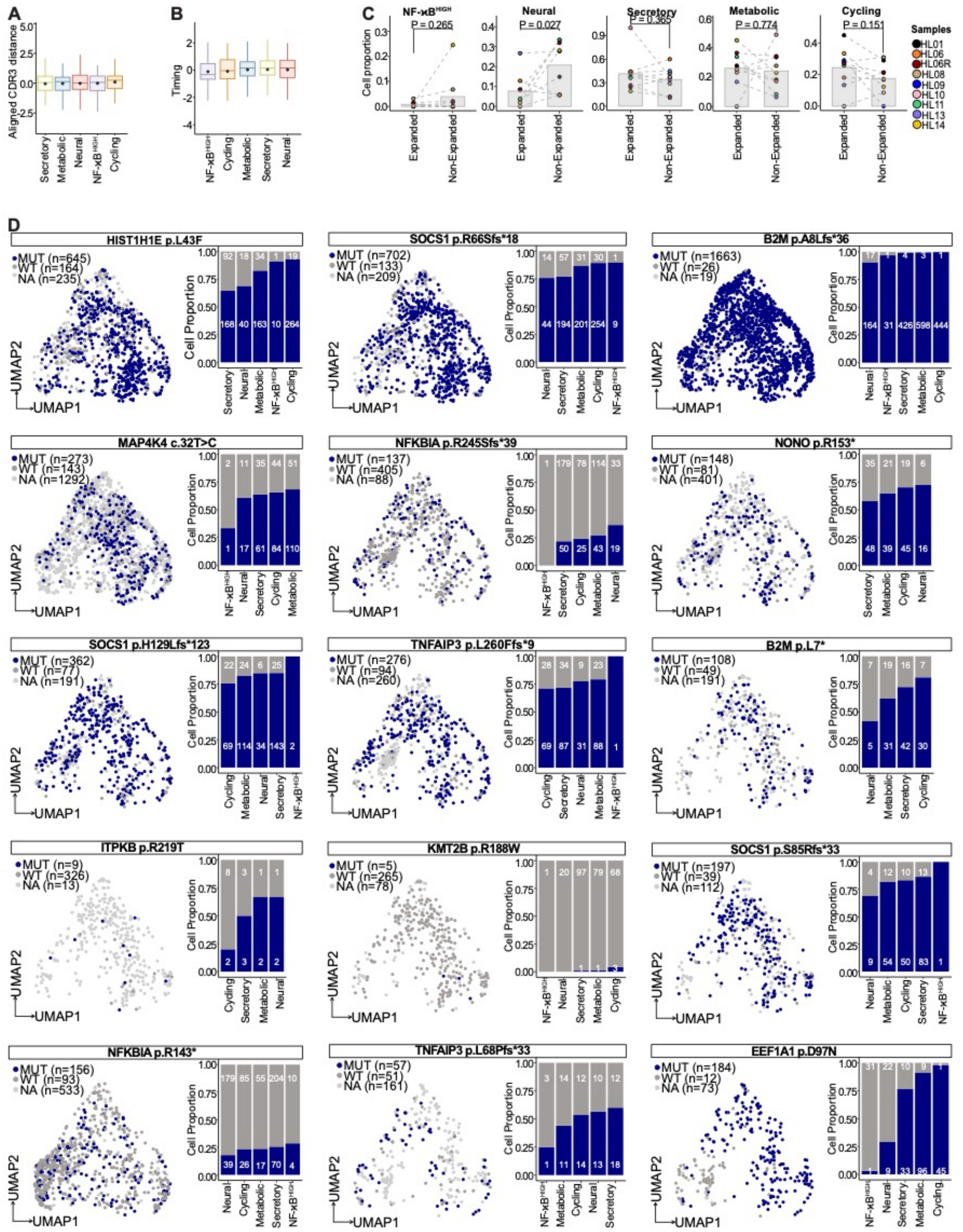
V(D)J sequence analysis. **A**. Box plots showing the divergence of the CDR3 sequence of each HRS cell from that of all other cells. Divergence corresponds to average Levenshtein distance of aligned CDR3 sequences per each cell. Only cells from non-expanded clones included. Diamond corresponds to mean value. No significant difference observed. P-value from ANOVA test comparing two linear mixed-effects models predicting z-scored CDR3 divergence, both including sample as a random effect, to test whether adding each of the cell state as a fixed effect significantly improves model fit. **B**. Box plots assessing evolutionary timing based on branch lengths in each HRS cell state. Included are HRS cells with detected IgK/IgL chain from all samples. Timing reflects the genetic distances or evolutionary changes separating each node in the non-expanded clones of the phylogenetic trees. Diamond corresponds to mean value. No significant difference observed. P-value from ANOVA test comparing two linear mixed-effects models predicting z-scored timing, both including sample as a random effect, to test whether adding each of the cell state as a fixed effect significantly improves model fit. **C**. Plots showing proportion of HRS cells from each cell state in the expanded versus non-expanded clones of the phylogenetic tree across all patient samples. P-value from LMM including sample as the random effect. **D**. UMAP of HRS cells from each genotyped patient sample, overlaid with mutational status (left panel). Bar plot showing proportion of mutated (MUT) or wildtype (WT) cells in each HRS cell state (right panel). Cell states ranked by proportion of mutated cells on bar plot.

**Extended Data Fig. 8.**
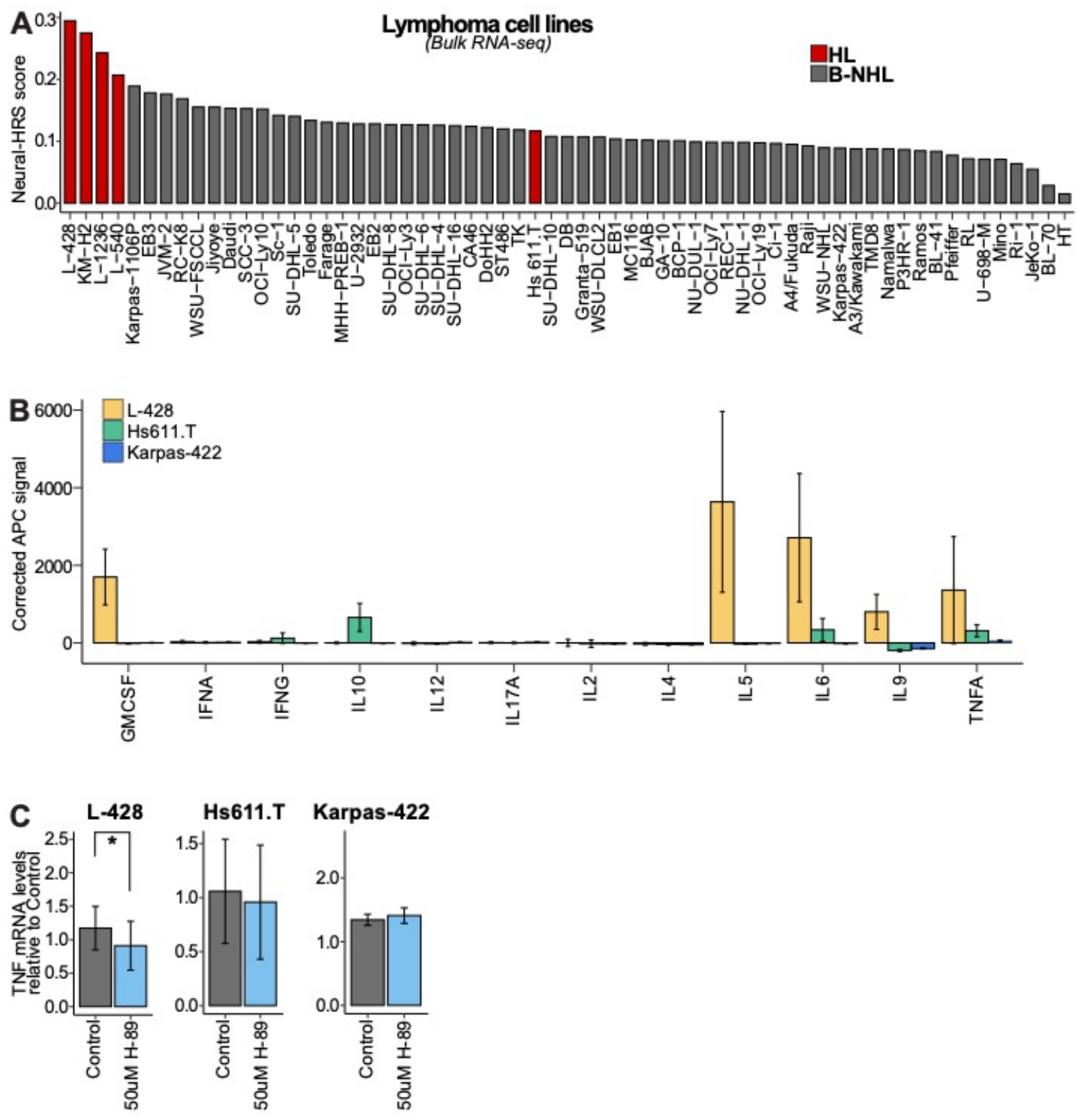
Neural and secretory profiles in classic Hodgkin Lymphoma and non-Hodgkin Lymphoma. **A**. Bar plot showing neural-HRS signature score in each HL and B-cell Non-Hodgkin Lymphoma (B-NHL) cell line. Neural-HRS signature genes as in **Fig. 2E**. Module score corresponds to ssGSEA scores from GSVA R package. Expression data from the Human Protein Atlas. **B**. Bar plots showing fluorescence (APC) intensities detected by flow cytometry for each cytokine per cell line. Each APC signal value was normalized by the baseline APC signal (no cytokine) for each value. Values for vehicle-treated cells shown. n = 3-8 (L-248), 3-6 (Hs611.T), and 3 (Karpas-422) biological replicates. Mean +/-SD are shown. **C**. Bar plots showing *TNF* mRNA levels in L-428, Hs611.T and Karpas-422 cells treated with DMSO (Control) or H-89 50 μM. mRNA levels assessed by RT-QPCR. n = 3-8 (L-248), 3-6 (Hs611.T), and 3 (Karpas-422) biological replicates. Mean +/-SD are shown. P-values from likelihood ratio test of LMM with/without treatment, *, P-value < 0.05.

**Extended Data Fig. 9.**
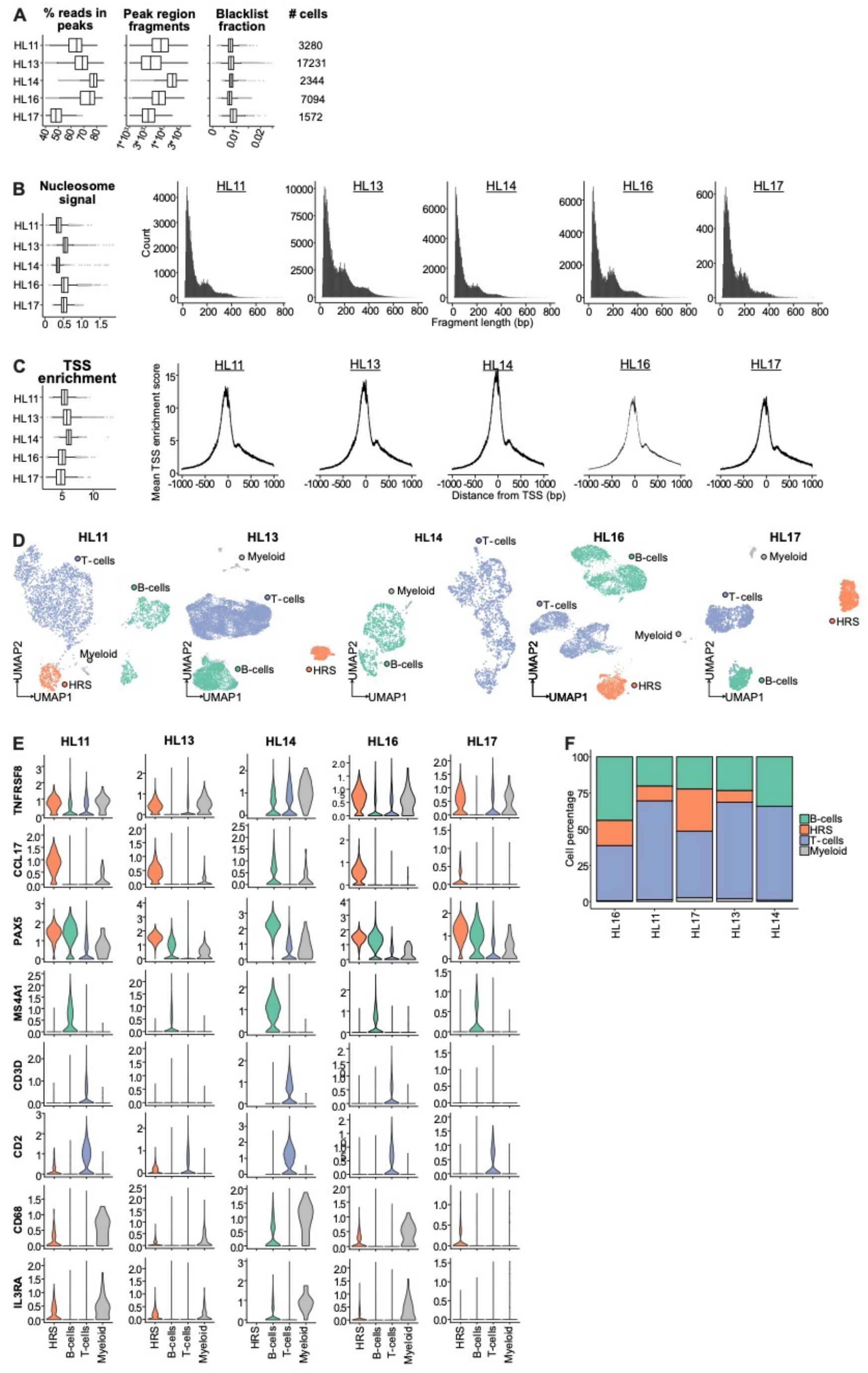
Single-nuclei ATAC-seq of HRS and immune cells from HL samples. **A**. Box plots showing percentage of reads in peak regions (left panel), number of fragments that fall within ATAC-seq peaks (middle panel), and fraction of reads in genomic blacklist regions (right panel) per cell in HRS-enriched cell populations from each patient sample after filtering based on quality control (QC) metrics (see **methods**). **B**. Nucleosome signal QC metric distribution (left panel) and DNA fragment length distribution (right panels) for each patient sample. **C**. TSS enrichment score distribution (left panel) and Tn5 insertion frequency at TSS sites (right panels) for each patient sample. **D**. UMAP of HL cells, overlaid with cell type assignment, from each patient sample. **E**. Violin plots showing gene activity score of cell type-specific gene markers in each patient sample. **F**. Bar plot showing proportion of each cell type identified in each patient sample.

**Extended Data Fig. 10.**
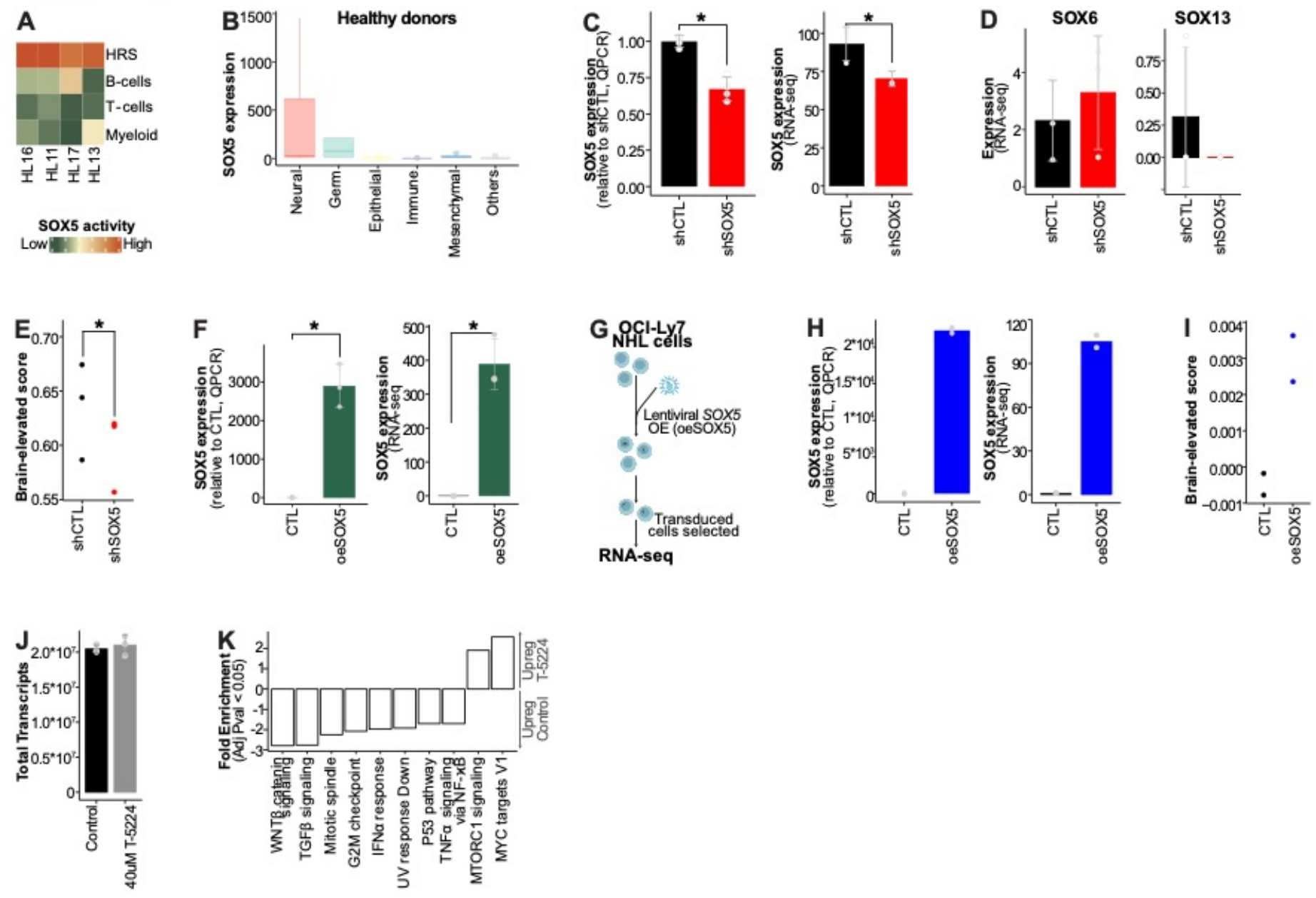
*SOX5* mediates the neural phenotype of HRS cells. **A**. Heatmap showing *SOX5* gene activity in HRS and immune cells in each patient sample. Gene activity predicted from chromatin accessibility data. **B**. Box plot showing expression of *SOX5* in normal cell types from healthy donors (single-cell RNA-seq data from the Human Protein Atlas). Cell types as in **Fig. 2E. C**. mRNA levels of *SOX5*, a transcription factor (TF) from the SoxD family, in sh*SOX5* and shCTL L-428 cells assessed by RT-QPCR (left panel, n = 4 biological replicates) or RNA-seq (right panel, n = 3 biological replicates). Mean +/-SD are shown. P-value from likelihood ratio test of LMM with/without *SOX5* knockdown. *, P-value < 0.01. **D**. mRNA levels of *SOX6* and *SOX13*, the other two TF from the SoxD family, following *SOX5* knockdown in L-428 cells assessed by RNA-seq (n = 3 biological replicates). Mean +/-SD are shown. P-value from likelihood ratio test of LMM with/without *SOX5* knockdown. Effect of *SOX5* knockdown on expression of the other TF from the same family assessed to ensure that the sh*SOX5* construct specifically decreased *SOX5* expression only. **E**. Plot showing brain-elevated signature score in sh*SOX5* cells compared to shCTL L-428 cells. Brain-elevated genes, genes upregulated in brain tissues from the Human Protein Atlas database. Signature score corresponds to ssGSEA score from GSVA R package. P-value from likelihood ratio test of LMM with/without *SOX5* knockdown. *, P-value < 0.001. **F**. *SOX5* mRNA levels in oe*SOX5* and CTL Hs611.T cells assessed by RT-QPCR (left panel) or by RNA-seq (right panel). n = 3 biological replicates. Mean +/-SD are shown. P-value from likelihood ratio test of LMM with/without *SOX5* overexpression. *, P-value < 0.0001. **G**. Experimental design for *SOX5* overexpression using CTL or oe*SOX5* lentivirus in OCI-Ly7 DLBCL cell line. **H**. *SOX5* mRNA levels in oe*SOX5* and CTL OCI-Ly7 cells assessed by RT-QPCR (left panel) or by RNA-seq (right panel). n = 2 biological replicates. **I**. Plot showing brain-elevated signature score in oe*SOX5* cells compared to CTL OCI-Ly7 cells. Brain-elevated genes, genes upregulated in brain tissues from the Human Protein Atlas database. Signature score corresponds to ssGSEA score from GSVA R package. **J**. Total number of transcripts detected in L-428 cells treated with DMSO (Control) or 40 μM T-5224 for 48 hours. Transcript count assessed by RNA-seq (n = 3 biological replicates). Mean +/-SD are shown. No significant difference detected. P-value from likelihood ratio test of LMM with/without treatment. **K**. Over-representation pathway analysis of genes up- or down-regulated in L-428 cells treated with DMSO (Control) or 40 μM T-5224 for 48 hours. Canonical Hallmark pathways from MSigDB collection (BH-adjusted P-value < 0.05). IFN, interferon.

**Extended Data Fig. 11.**
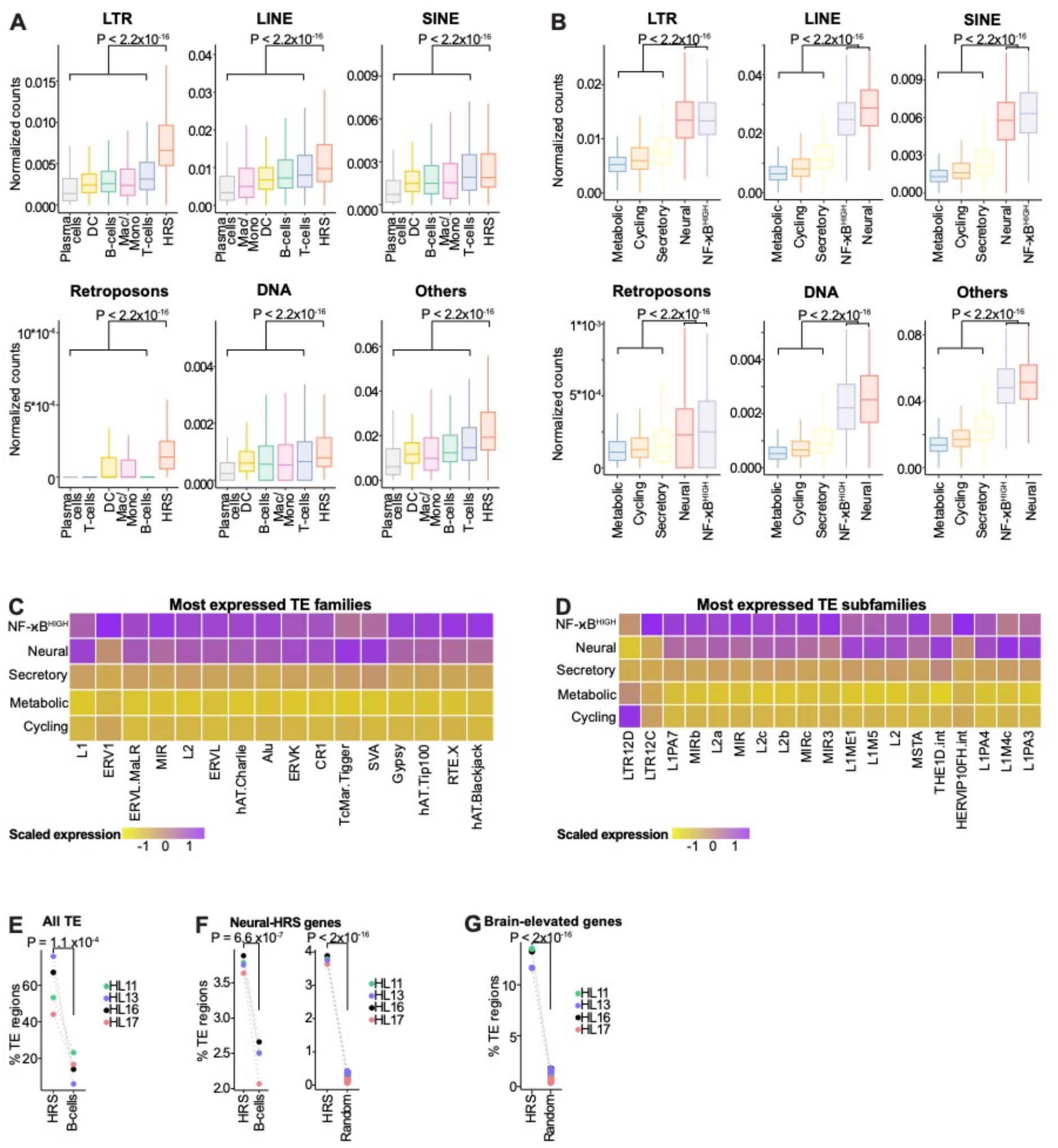
Expression of different transposable element classes, families and subfamilies in classic Hodgkin Lymphoma. **A**. Box plots showing expression of transposable element (TE) classes in HRS cells compared to immune cells from primary HL (n = 8 samples). Samples with at least 200 HRS cells retained. TE classes from Flynn and colleagues^91^. Only detected TEs shown. Cell types ranked by average normalized counts. Normalized counts correspond to total UMI mapping to transposable elements relative to total UMI mapping to human genes per cell. P-values from two-sample Wilcox rank sum test comparing counts in HRS cells to each immune cell type. LTR, Long Terminal Repeats; LINE, Long Interspersed Nuclear Elements; SINE, Short Interspersed Nuclear Elements. Retroposons correspond to retroelements others than LTR, LINE and SINE. ‘Others’ correspond to TEs belonging to unknown classes. **B**. Box plots showing expression of detected TE classes in HRS cell states from primary HL (n = 8 samples). Samples with at least 200 HRS cells retained. TE classes as in **Extended Data Fig. 11A**. Cell states ranked by average normalized counts. Normalized counts correspond to total UMI mapping to transposable elements relative to total UMI mapping to human genes per cell. P-values from two-sample Wilcox rank sum test comparing counts in neural and NF-κB^HIGH^ HRS cells to all other HRS cell states. **C**. Heatmap showing most expressed TE families per HRS cell state. Values correspond to average of total UMI mapping to TE relative to total UMI mapping to human genes per cell. Average calculated across HRS cells from 8 samples with at least 200 HRS cells. Top 15 TE families most expressed in each sample shown. **D**. Heatmap showing most expressed TE subfamilies per HRS cell state. Values correspond to average of total UMI mapping to TE relative to total UMI mapping to human genes per cell. Average calculated across HRS cells from 8 samples with at least 200 HRS cells. Top 15 TE subfamilies most expressed in each sample shown. **E**. Plot showing percentage of TE regions that are more accessible in HRS cells or B-cells. All TE regions considered. Region accessibility assessed using snATAC-seq data. P-value from likelihood ratio test of LMM. **F**. Plots showing percentage of TE regions overlapping with regulatory regions of genes upregulated in HRS cells (neural-HRS genes) that are more accessible in HRS cells compared to those more accessible to B-cells (left panel) or to random regions (right panel). Region accessibility assessed using snATAC-seq data. For comparison to random regions, analysis was repeated 100 times (with 100 sets of random regions). P-value from likelihood ratio test of LMM. **G**. Plots showing percentage of TE regions overlapping with regulatory regions of brain-elevated genes that are more accessible in HRS cells compared to random regions. Region accessibility assessed using snATAC-seq data. Brain-elevated genes, genes upregulated in brain tissues from the Human Protein Atlas database. 100 sets of random regions tested. P-value from likelihood ratio test of LMM.

**Extended Data Fig. 12.**
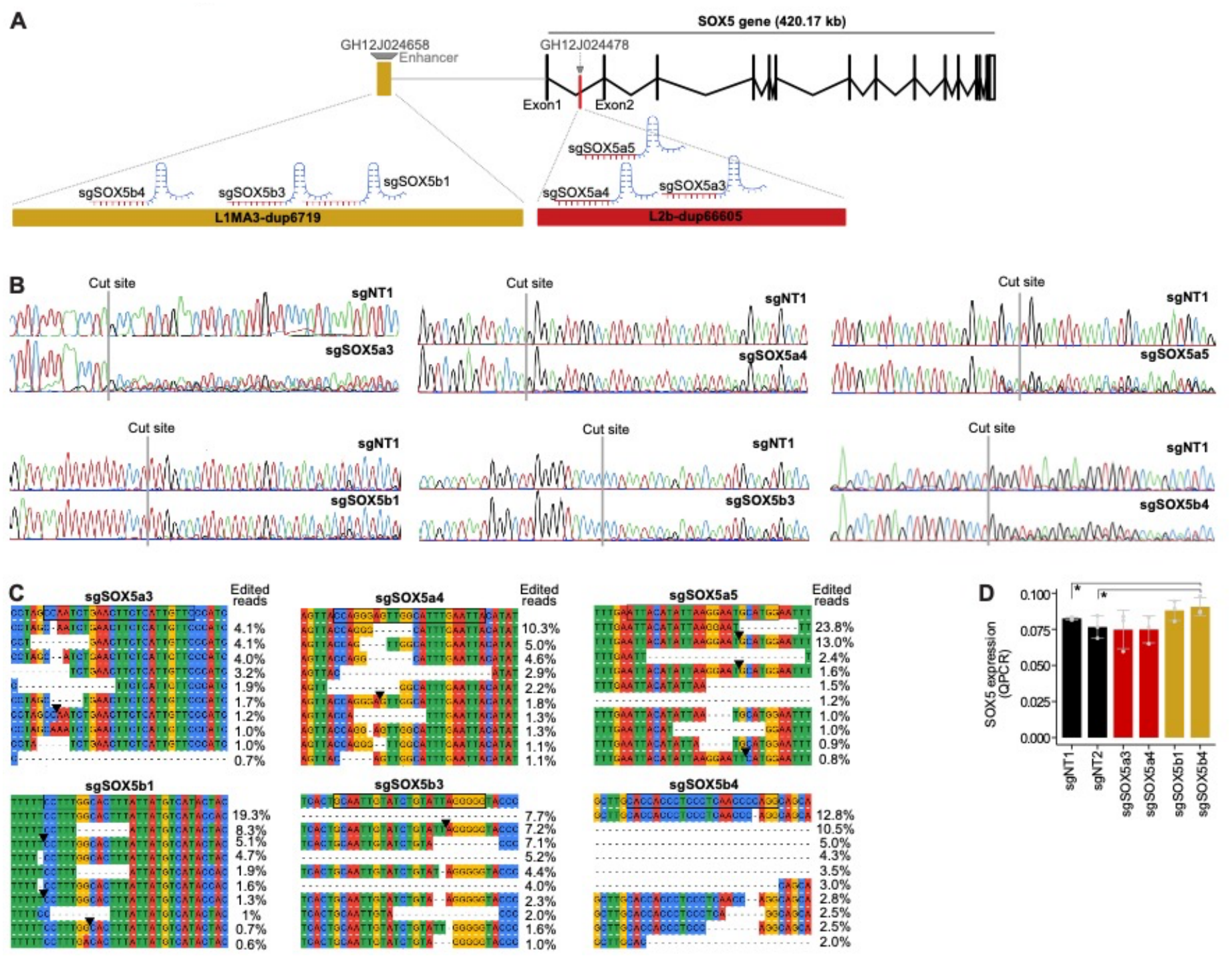
Retroelements regulate neural program in HRS cells through SOX5 expression regulation. **A**. Scheme of *SOX5* gene. The retroelements (RE) overlapping with *SOX5* enhancer regions and selected for validation are highlighted as well as the designed single guide RNA (sgRNA) for each RE. **B**. Chromatogram traces from Sanger sequencing of DNA from L-428 cells expressing non-targeting single-guide RNA (sgNT) or sgRNA targeting specific *SOX5* regions (sg*SOX5*). Traces for representative samples shown for each sgRNA. **C**. Per-read amplicon analysis of DNA from sgNT or sg*SOX5* cells showing the edits induced by each sgRNA. **D**. Bar plot showing *SOX5* mRNA levels in L-428 sgNT or sg*SOX5* cells. mRNA levels assessed by RT-QPCR, n = 3-4 biological replicates. Mean +/-SD are shown. P-value from likelihood ratio test of LMM with/without *SOX5* CRISPR editing, *, P-value < 0.05, only significant comparisons shown.

**Extended Data Fig. 13.**
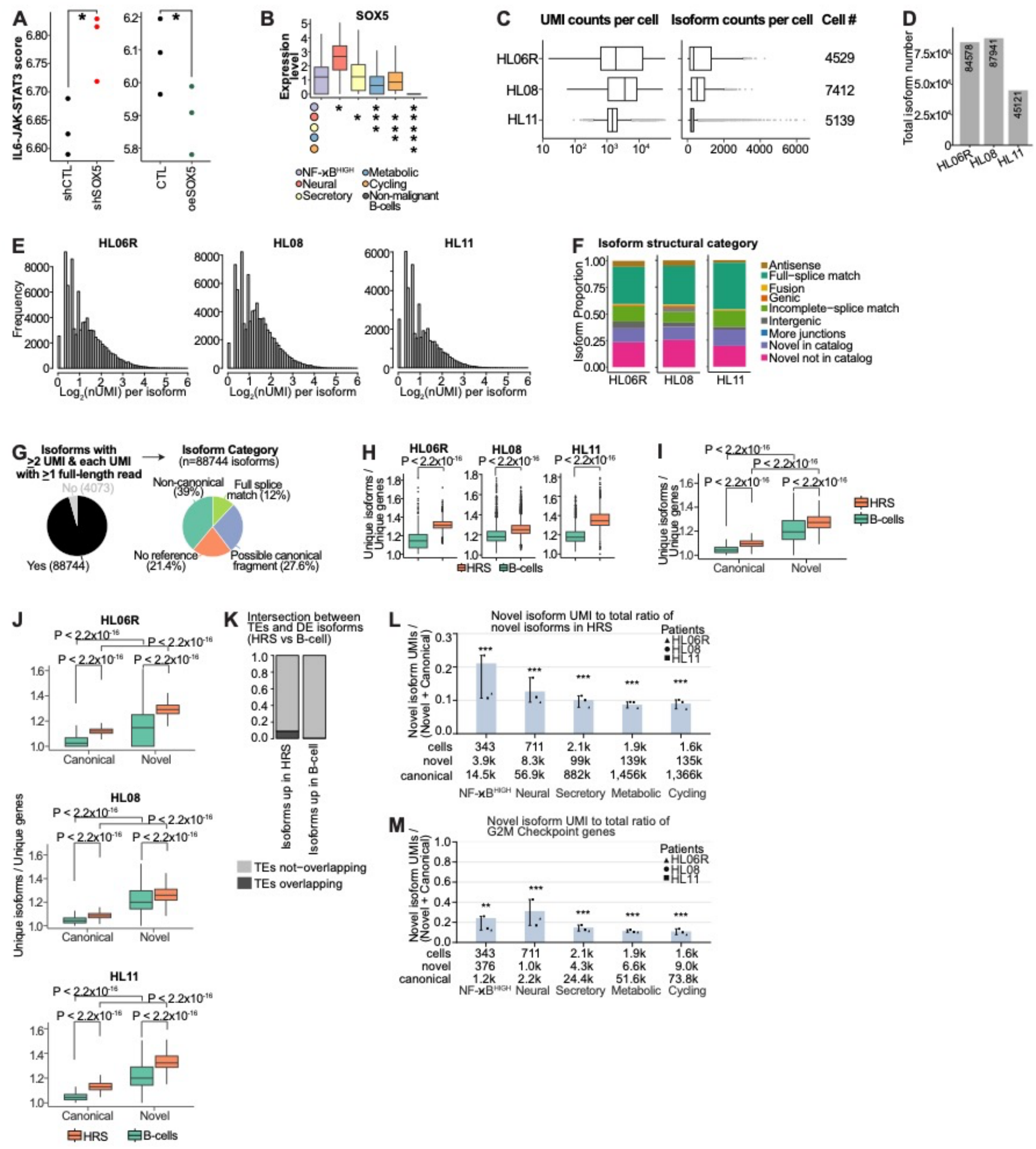
Impaired immune signaling via JAK/STAT or interferon in neural HRS cells. **A**. Plots showing IL6-JAK-STAT3 signaling score upon *SOX5* knockdown (left panel) or overexpression (right panel). IL6-JAK-STAT3 signaling genes from MSigDB Hallmark collection. Signature score corresponds to ssGSEA score from GSVA R package. P-value from likelihood ratio test of LMM with/without *SOX5* knockdown or overexpression. *, P-value < 0.05. **B**. Violin plots showing expression of *SOX5* in each HRS cell state or in B-cells. P-values from LMM comparing expression in one HRS cell state to that in another HRS cell state across patient samples. *, P-value < 0.05. **C**. Box plots showing number of UMIs (left panel), and isoforms (right panel) detected per cell in HRS-enriched cell populations from each patient sample using long-read sequencing (see **methods**). **D**. Bar plot showing total number of isoforms detected per patient sample. **E**. Histogram showing distribution of number of UMI detected per isoform in each patient sample. **F**. Bar plots showing proportion of isoforms from each structural category. **G**. Pie charts showing total number of isoforms detected across samples (left panel) and their refined isoform category (right panel). **H**. Box plots showing the ratio of the number of unique isoforms to the number of unique genes per HRS cell or B-cell for each patient. P-value from Wilcox test. **I**. Box plots showing the ratio of the number of unique isoforms to the number of unique genes per cell in HRS or B-cells for canonical and novel isoforms. Data corresponds to cells from all patients. P-value from Wilcox test. Canonical isoforms include isoforms classified as ‘Full splice match’, ‘Truncated flag’ and ‘Possible canonical fragment’. **J**. Box plots showing the ratio of the number of unique isoforms to the number of unique genes per cell in HRS or B-cells for each patient sample. P-value from Wilcox test. Canonical isoforms include isoforms classified as ‘Full splice match’, ‘Truncated flag’ and ‘Possible canonical fragment’. **K**. Overlap of differentially expressed isoforms with HRS-upregulated transposable elements (TEs). Bars show the proportion of isoforms upregulated in HRS cells (left; n = 2,757) and isoforms upregulated in B cells (right; n = 227) that overlap at least one HRS-upregulated TE or do not overlap any. Differentially expressed isoforms were defined by BH-adjusted p < 0.05. Enrichment in HRS-upregulated isoforms was tested with a one-sided Fisher’s exact test (p = 4.0 × 10^−8^). **L**. Bar plot showing the novel isoform UMI ratio in each HRS cell state for all novel isoforms upregulated in HRS cells (n = 1,939 isoforms from 1,562 genes). Bars, ratio of total UMIs; error bars, range across patient samples. P-values from LMM comparing one HRS cell state with the other four states. *: BH-adjusted P-value < 0.05, **: BH-adjusted P-value < 0.01; ***: BH-adjusted P-value < 0.001. Numbers, all HRS cells (top) and total novel (middle) and canonical (bottom) isoform UMIs. **M**. Bar plot showing the novel isoform UMI ratio in each HRS cell state for the novel isoforms of G2M checkpoint genes upregulated in HRS cells (n = 57 isoforms from 49 genes). P-values from LMM. *: BH-adjusted P-value < 0.05, **: BH-adjusted P-value < 0.01; ***: BH-adjusted P-value < 0.001.

**Extended Data Fig. 14.**
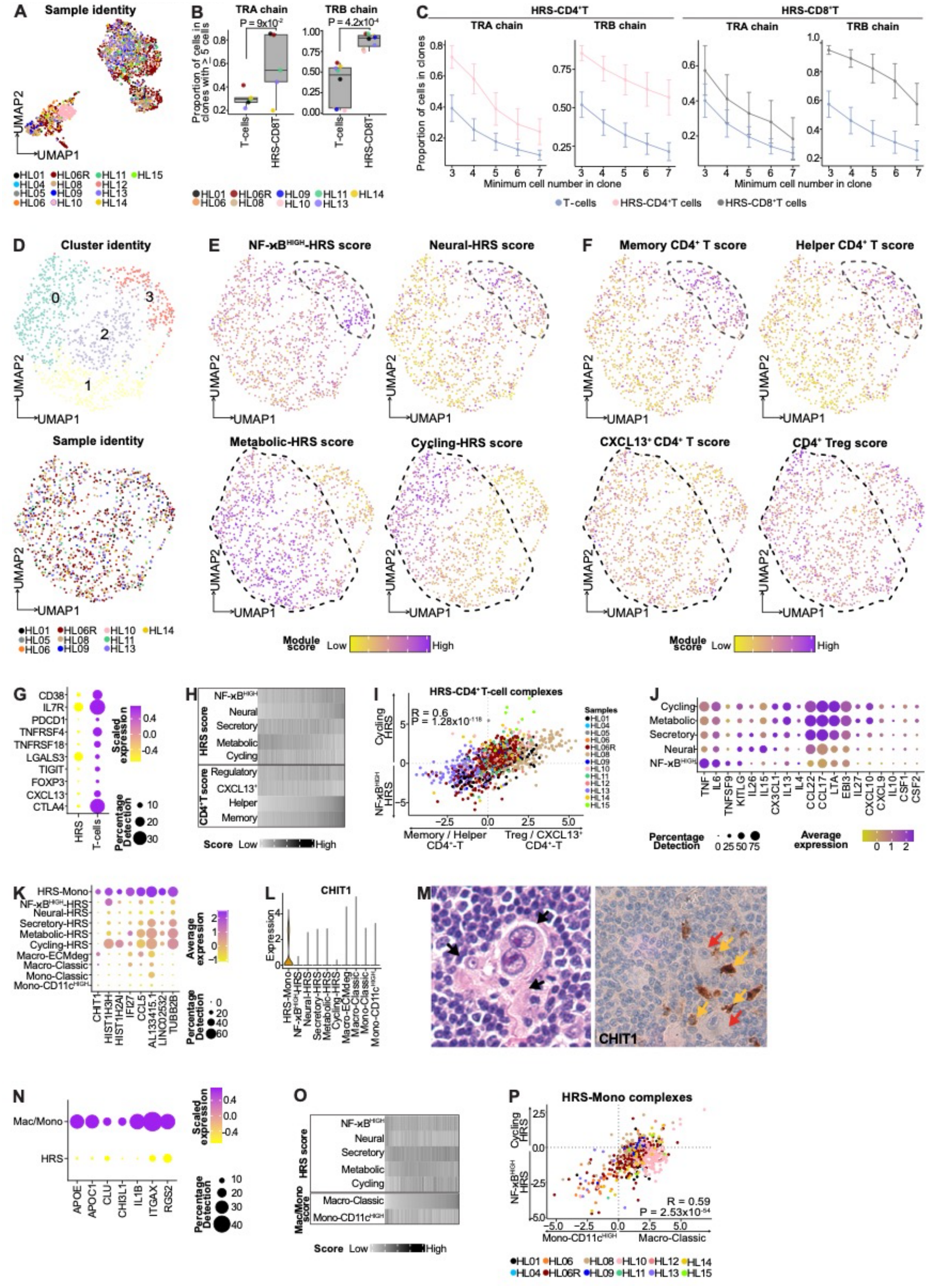
HRS-immune complexes reveal distinct interactions as a function of HRS cell state. **A**. UMAP plots of HRS-immune cell complexes overlaid with sample identity. UMAP as in **Fig. 6A. B**. Box plots showing proportion of cells in TCR clones with at least 5 cells. Clones are defined as a group of at least 5 cells sharing the same VJ or VDJ genes for the TRA or TRB chain. P-value from one-sided Fisher’s exact test comparing the proportion of cells in HRS-T-cell clones vs T-cell clones without HRS, considering only clones with at least 5 cells. **C**. Line plots showing proportion of cells in TCR clones with at least 3-7 cells. Clones defined as a group of cells sharing the same VJ or VDJ genes for the TRA or TRB chain. Mean +/-SD across patients are shown. **D**. UMAP plots of HRS-CD4^+^ T-cell complexes overlaid with cluster and sample identities (top and bottom panels, respectively). **E**. UMAP plots of HRS-CD4^+^ T-cell complexes overlaid with module scores based on HRS cell state signatures. Module scores based on genes upregulated in one cell state compared to all other cell states (LMM test, BH-adjusted P-value < 0.05, log_2_(fold change) > 0.5). **F**. UMAP plots of HRS-CD4^+^ T-cell complexes overlaid with module scores based on CD4^+^ T-cell subtype signatures. Module scores based on genes upregulated in one subtype compared to all other cells (LMM test, BH-adjusted P-value < 0.05, log_2_(fold change) > 0.5). **G**. Dot plot showing expression of genes expressed in HRS-CD4^+^ T-cell complexes as shown in **Fig. 6D. H**. Heatmap showing module scores of HRS cell states or CD4^+^ T-cell subtypes across HRS-CD4^+^ T-cell complexes. Cells ranked by their helper CD4^+^ T-cell score. **I**. Plot showing correlation between score difference of NF-κB^HIGH^ and cycling HRS states and score difference of regulatory/CXCL13^+^ and memory/helper CD4^+^ T-cells. Pearson correlation performed across HRS-CD4^+^ T-cell complexes. Cells colored by sample identity. **J**. Dot plot showing expression of cytokines and chemokines upregulated in HRS cells in each HRS cell state. **K**. Dot plot showing expression of genes upregulated in HRS-monocytes compared to dissociated macrophages/monocytes and to dissociated HRS cells. Differential expression analysis performed between either HRS-monocytes and dissociated macrophages/monocytes or HRS-monocytes and dissociated HRS cells via linear mixed modeling (LMM). Upregulated genes (log_2_(fold change) > 0.5 and BH-adjusted P-value < 0.05) common to both analyses shown on plot. **L**. Violin plot showing normalized expression of *CHIT1* in HRS-monocytes, dissociated HRS cells and dissociated macrophages/monocytes. **M**. Immunohistochemical staining of CHIT1 protein in representative HL sample. **N**. Dot plot showing expression of genes expressed in HRS-monocytes complexes as shown in **Fig. 6E. O**. Heatmap showing module scores of HRS cell states or macrophage/monocyte subtypes across HRS-monocytes complexes. Cells ranked by their classic macrophage signature score. **P**. Correlation between score difference of NF-κB^HIGH^ and cycling HRS states and score difference of classic macrophages and CD11c^HIGH^ monocytes. Pearson correlation performed across HRS-monocyte complexes. Sample identity highlighted.

**Extended Data Fig. 15.**
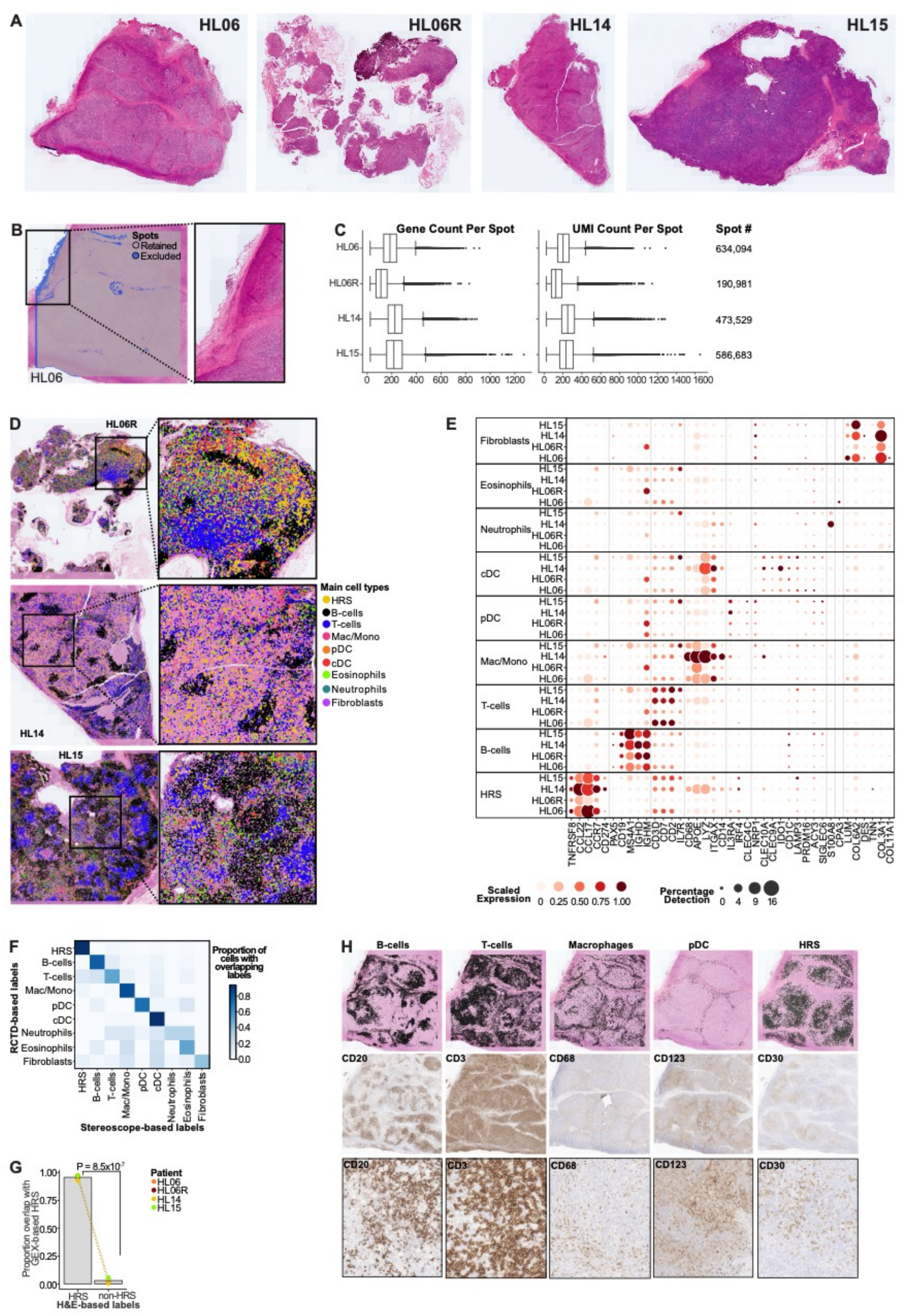
GoST of HL samples. **A**. High resolution H&E-stained images of the four HL samples profiled using GoST. **B**. Tissue image showing non-tissue spots filtered out prior to running Space Ranger (see **Methods**). Representative sample shown. **C**. Box plots showing number of genes (left panel), and UMI (right panel) detected per spot from each patient tissue after filtering based on QC metrics (see **methods**). **D**. Tissue images overlaid with main cell type assignment after spot deconvolution using the Stereoscope analytical pipeline (see **methods**) for the three other samples. **E**. Dot plot showing expression levels of cell type specific gene markers per barcoded spot in each patient sample. **F**. Heatmap showing overlap of main cell type assignment across the four patient samples between two independent analytical pipelines for spot deconvolution and annotation: Stereoscope and RCTD (see **methods**). Colors correspond to percentage of cells from a given cell type annotation from RCTD pipeline that overlaps with annotation from Stereoscope pipeline. **G**. Bar plot showing proportion of GoST-based HRS spots within 10 µm of H&E-based HRS or non-HRS cells. GoST-based HRS spots from Stereoscope pipeline. P-value from paired t-test. **H**. Tissue images showing GoST-based cell type labels in black (top panels), immunostaining of lineage markers for each cell type (middle panels) and a zoomed insert of each immunostaining (bottom panels). Images from one representative sample shown. Different tissue sections used for the GoST experiment and the different IHC staining. Lineage markers as follows: HRS (CD30), B-cell (CD20), T-cell (CD3), macrophages (CD68) and pDC (CD123).

**Extended Data Fig. 16.**
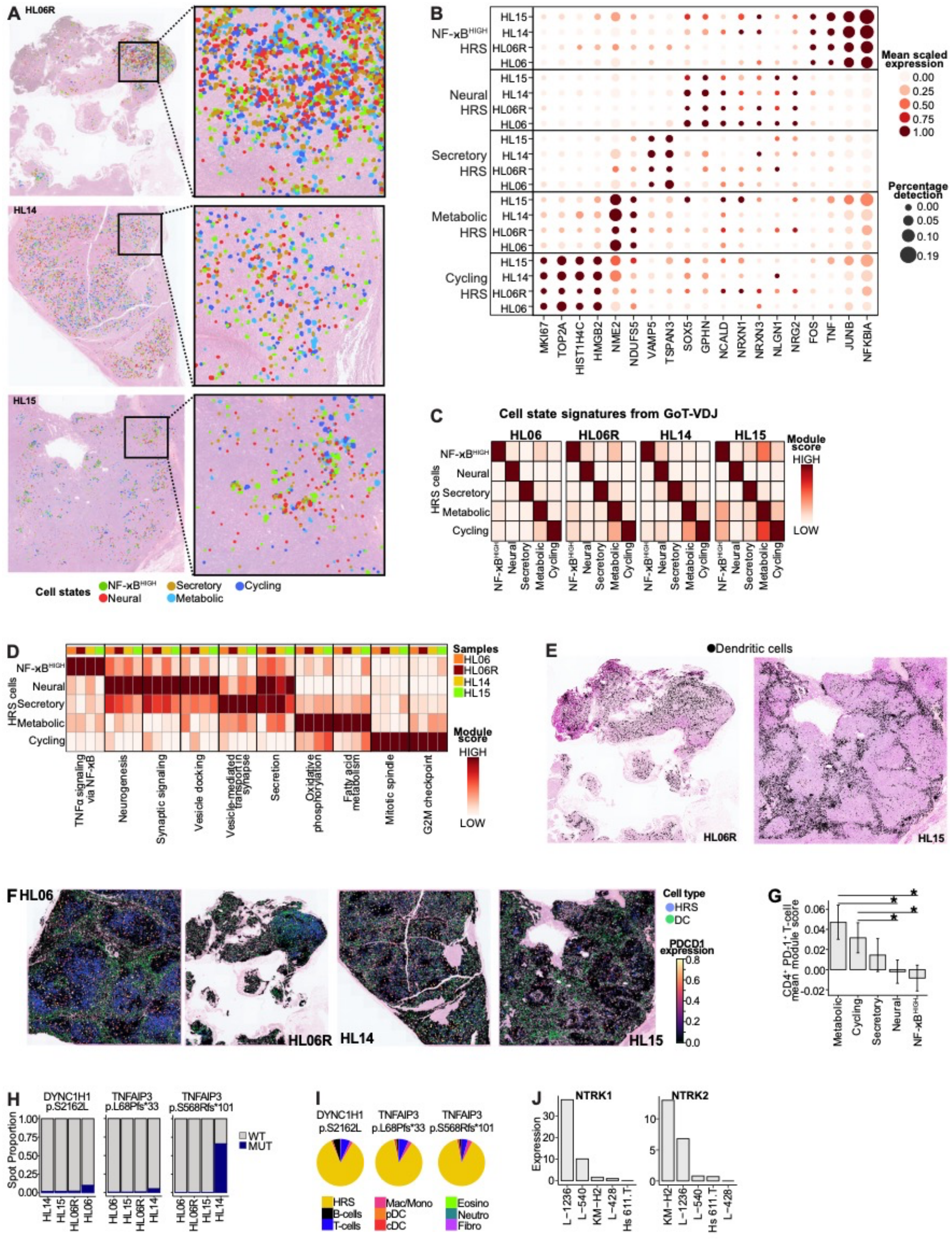
Spatial distribution of HRS cell states and subclones. **A**. Tissue images overlaid with HRS cell states for three HL samples. **B**. Dot plot showing expression of marker genes for each HRS cell state per assigned HRS spot. **C**. Heatmap showing HRS cell state signature scores in each HRS state assigned in GoST data. Signature based on genes specifically upregulated in the different HRS states in the GoT-VDJ data. **D**. Heatmap showing module score for pathways upregulated in distinct HRS cell states in each HRS state assigned in GoST data. Pathways as in **Fig. 2C. E**. Tissue images with dendritic cells (DC), showing DCs outlining nodular foci. **F**. Tissue images with DC and HRS cells as well as the normalized expression levels of PD-1 (encoded by *PDCD1*) in all other cells. **G**. Plot showing average module scores of PD-1^+^ CD4^+^ T-cells proximal to HRS cells (< 10 μm). P-value from pairwise Welch test between HRS cell states, *, P-value < 0.05. **H**. Bar plots showing proportion of mutant (MUT) and wildtype (WT) cells detected in each sample. Samples ranked by increased mutant cell proportion. **I**. Pie charts showing proportion of mutant spots per cell type for each target mutation in the expected HL patient sample. **J**. Bar plot showing expression level of *NTRK1* and *NTRK2* in HL cell lines. Expression data from the Human Protein Atlas as in **Extended Data Fig. 8A**.

